# Accelerating Metagenomics-Based Pathogen Surveillance with Agentic Algorithm Optimization

**DOI:** 10.64898/2026.12.02.770816

**Authors:** Preston L.J. Lim, Benjamin K. Reddy, Jack Mason, Alexander I. Cowen-Rivers, Benjamin J. Buchfink, Po-Sen Huang, Anna Koivuniemi, Mikhail Kolmogorov, Agata Laydon, Brian Merritt, Pavel Pevzner, Stanley Ta, Peter Thielen, Ngân Vũ, Lai Hong Wong, Pushmeet Kohli, Jeremy Ratcliff

## Abstract

Metagenomic next-generation sequencing (mNGS) enables threat-agnostic detection of known, divergent, and novel pathogens, yet its widespread adoption for clinical and public health surveillance is constrained in part by the computational cost and latency of bioinformatic analysis. Accelerating the heavily hand-tuned tools at the core of mNGS analysis pipelines has traditionally required scarce low-level systems expertise. Here, we use large language models embedded in agentic harnesses to accelerate three cornerstone tools used for pathogen surveillance: DIAMOND for translated sequence alignment, Flye for *de novo* long-read assembly, and minimap2 for nucleotide alignment. Output-invariant optimizations reduced DIAMOND wall-clock runtime on short-read datasets by a mean of 60.2% in `--fast` mode with byte-identical outputs, and reduced mean Flye wall-clock runtime by 11.2% with assembly quality indistinguishable from baseline run-to-run variation. Combined with three optimizations discovered through evolutionary search, DIAMOND long-read mean runtime decreased by up to 62.7% relative to the original implementation in `--fast` mode, while preserving concordant top alignments for a mean of 99.4% of reads. Additionally, evolutionary search discovered an adaptive anchor-pruning heuristic for minimap2 that reduced mean wall-clock runtime on held-out PacBio HiFi and ONT R10.4.1 metagenomic datasets by 9.6–15.6% and 5.4–9.3%, respectively, while preserving the primary mapping location of confidently mapped reads (99.5–99.6% for HiFi; 98.5–99.3% for ONT across index chunk sizes). All proposed code changes have been merged into their upstream repositories, making these contributions available to existing surveillance pipelines. We release our prompts, configurations, and guidelines for contributors and maintainers, and call on the community to pursue an order-of-magnitude reduction in the computational burden of mNGS-based pathogen surveillance.

## 1 Introduction

Metagenomic next-generation sequencing (mNGS)-based pathogen surveillance uses targeted and untargeted approaches for detecting pathogens within clinical, environmental, and veterinary samples [1]. Compared to targeted detection methods such as polymerase chain reaction (PCR) or amplicon-based sequencing, untargeted mNGS enables threat-agnostic detection of single or co-infections with known, divergent, and novel pathogens. However, widespread adoption of this technology has been hampered by several factors, including turnaround time, computational infrastructure limitations, end-to-end execution cost, and technical challenges with *in vitro* and *in silico* host depletion. To address these operational constraints, significant effort has been spent making the data flow between tools more efficient—for example, Hostile [2] streams alignments through a file-free pipeline and caches reusable indexes—while the underlying aligners, such as minimap2, are run unmodified. The primary bottlenecks remain dictated by compute-intensive stages such as *de novo* metagenome assembly, which drive the majority of dry-lab expenditure and latency, and cannot be overcome by optimizing data flow alone. Consequently, to keep run times operationally tractable within constraints such as cloud compute costs and available local hardware, pipelines typically forgo potentially consequential insights from compute-intensive algorithms. Therefore, improving the computational efficiency of foundational bioinformatic tools will expand the reach and impact of global mNGS-based pathogen surveillance.

Faster analysis can come from developing new tools or from optimizing those already in use. Yet replacing a component in an operational pipeline changes its behavior and outputs, requiring integration work and fresh benchmarking. In clinical and public health laboratories operating under frameworks such as CLIA or ISO 15189, modifying a validated pipeline also requires formal revalidation. While efforts to accelerate cornerstone algorithms do exist (e.g., multiple variations of minimap2 [3–5]), these have typically been distributed as separate forks or hardware-specific builds, and therefore still incur the same switching and revalidation overhead. By contrast, optimizing established tools in place avoids much of this overhead, as changes that preserve existing outputs require only lightweight verification before deployment and output-altering heuristics can be introduced as opt-in modes that preserve the validated default. As such, improvements to established tools can reach existing surveillance programs far sooner than even superior new alternatives.

Achieving such improvements in practice, however, is non-trivial. Mature, widely deployed bioinformatic tools are often already heavily hand-tuned, making further optimization labor-intensive and reliant on low-level systems expertise. The continuously increasing reasoning capabilities of foundation models offer a scalable way to address this challenge through autonomous algorithm discovery and optimization. Researchers have already demonstrated the utility of large language models (LLMs) for algorithm design across diverse scientific domains, including materials discovery, quantum chemistry, and pathogen incidence forecasting [6–8]. These models can be orchestrated across a variety of architectures—ranging from coding harnesses like Google Antigravity, Claude Code, and Codex, to specialized discovery harnesses powered by tree-search [9] and evolutionary algorithms [10–14]. These paradigms are non-exclusive, and hybrid approaches that combine frameworks for orchestrating agents with autonomous search continue to emerge as powerful engines for scientific computing. For these capabilities to benefit established open-source tools, autonomous discovery must be paired with human-interpretable and rigorously verified patches that preserve maintainability without burdening upstream maintainers.

Here, we demonstrate a human-centered, agent-led approach to optimizing three cornerstone tools for mNGS-based pathogen surveillance: DIAMOND [15–17], Flye [18, 19], and minimap2 [20]. We combine two complementary optimization strategies. First, we used a multi-agent coding workflow to identify repository-wide optimizations that preserve baseline behavior—requiring exact output equivalence for deterministic tools and statistically equivalent outputs for non-deterministic tools. This approach reduced mean runtimes by up to 60.2% for DIAMOND short-read searches and by 11.2% on average for Flye across diverse metagenomic datasets. Second, where invariance limited further gains, we used the evolutionary coding agent, AlphaEvolve, to discover new heuristics: accelerating DIAMOND long-read runtime by up to a further 33.5%, and introducing an opt-in adaptive anchor-pruning mode for minimap2 that reduces mean wall-clock time on held-out metagenomic datasets by 9.6–15.6% for PacBio HiFi and 5.4–9.3% for ONT R10.4.1, while preserving the primary mapping location of confidently mapped reads (99.5–99.6% for HiFi; 98.5–99.3% for ONT).

Reflecting our emphasis on maintainer-friendly contributions, all code changes described in this manuscript have been merged into their public repositories, making them available to existing surveillance pipelines through standard software package updates. Alongside our prompts and configurations, we propose best practices for contributors and maintainers, and a community-wide target for accelerating the computational core of mNGS-based pathogen surveillance.

## 2 Results

We selected our target algorithms on the basis of use within open-source metagenomic analysis pipelines, such as TaxTriage [21], CZID (IDseq) [22, 23], and SecureBio Detection’s nao-mgs-analysis pipeline, and active upstream maintenance beyond initial publication. Focusing on the computational bottlenecks of translated and nucleotide alignment and *de novo* assembly, we paired two complementary optimization approaches: output-invariant multi-agent and evolutionary search (Fig. 1).

**Figure 1:**
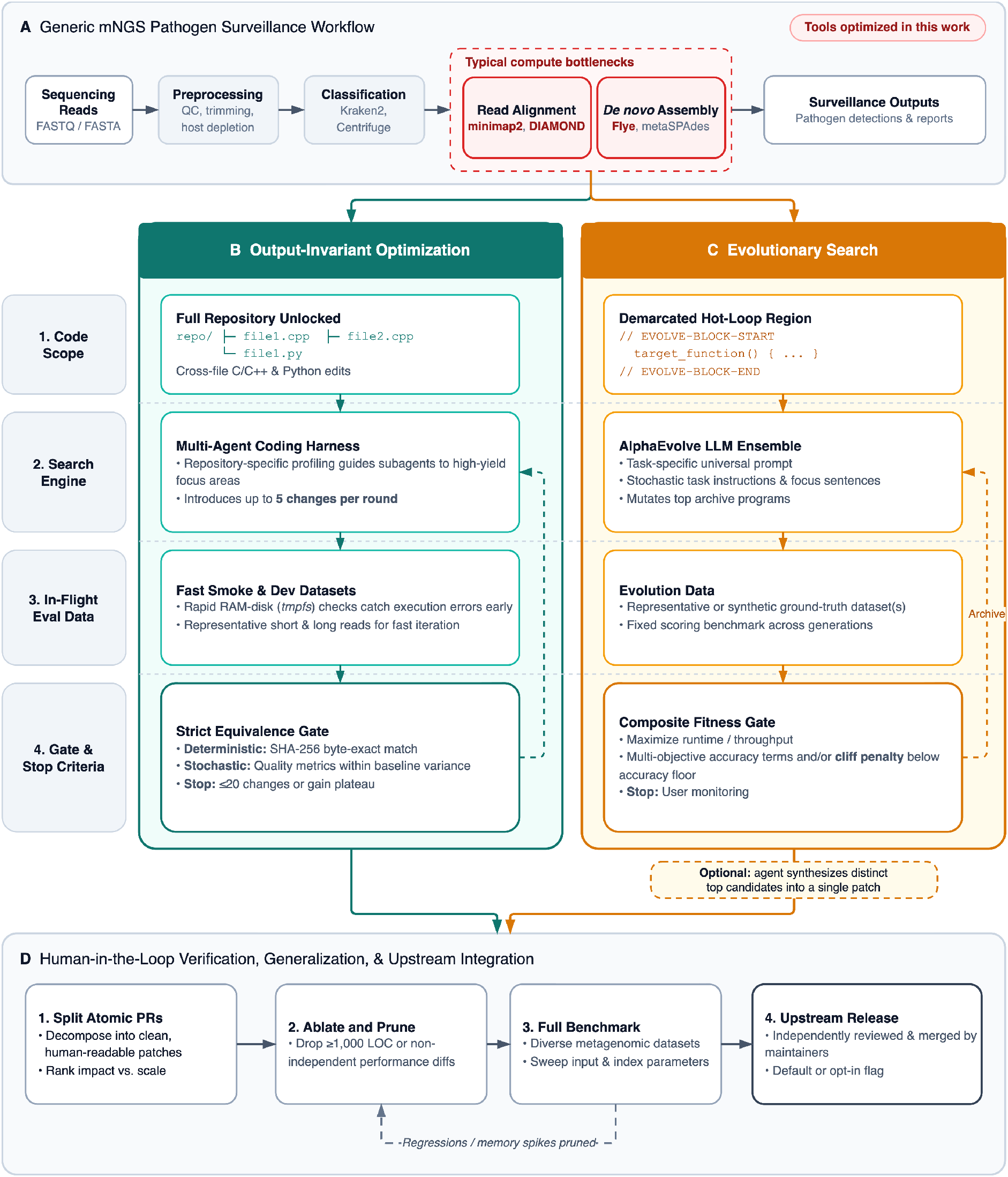
Overview of agent-led bioinformatic optimization and verification. **A**, Generic mNGS pathogen surveillance workflow. Read alignment (nucleotide and translated) and *de novo* assembly (red) are typically the most compute-intensive stages; tools optimized in this study are shown in red. **B**, **Output-invariant optimization**: a multi-agent harness proposes repository-wide edits in batches of up to five, retaining changes that preserve byte-exact outputs (deterministic tools) or baseline quality variance (stochastic tools) on smoke-test datasets. **C**, **Evolutionary search**: AlphaEvolve mutates demarcated hot-loop regions (EVOLVE-BLOCK), maximizing throughput on ground-truth datasets while maintaining accuracy through multi-objective scoring or with cliff penalties below accuracy floors. Logically distinct top candidates can be synthesized into a single patch by an agent before verification. **D**, **Human-in-the-loop verification**: candidates undergo ablation, decomposition into atomic PRs, and full metagenomic benchmarking (dashed loop, regression pruning) before upstream maintainer review.

To introduce invariant optimizations across entire package repositories, we wrote and executed a multi-agent prompt using the /teamwork feature within Google Antigravity (Fig. 1B). Briefly, guided by repository-specific profiling, the harness iteratively proposed and evaluated candidates against a small evaluation dataset. Runs terminated after a set number of evaluations or runtime gains plateaued. We required that all optimizations in this section preserve the outputs of the original tools, as this allows maintainers and users to adopt them with only minor evaluations of tool performance. For deterministic tools (DIAMOND and minimap2), we required byte-identical outputs relative to the baseline. For Flye, whose outputs vary between runs, we instead required that key assembly quality metrics remain within baseline run-to-run variation (Fig. 2).

**Figure 2:**
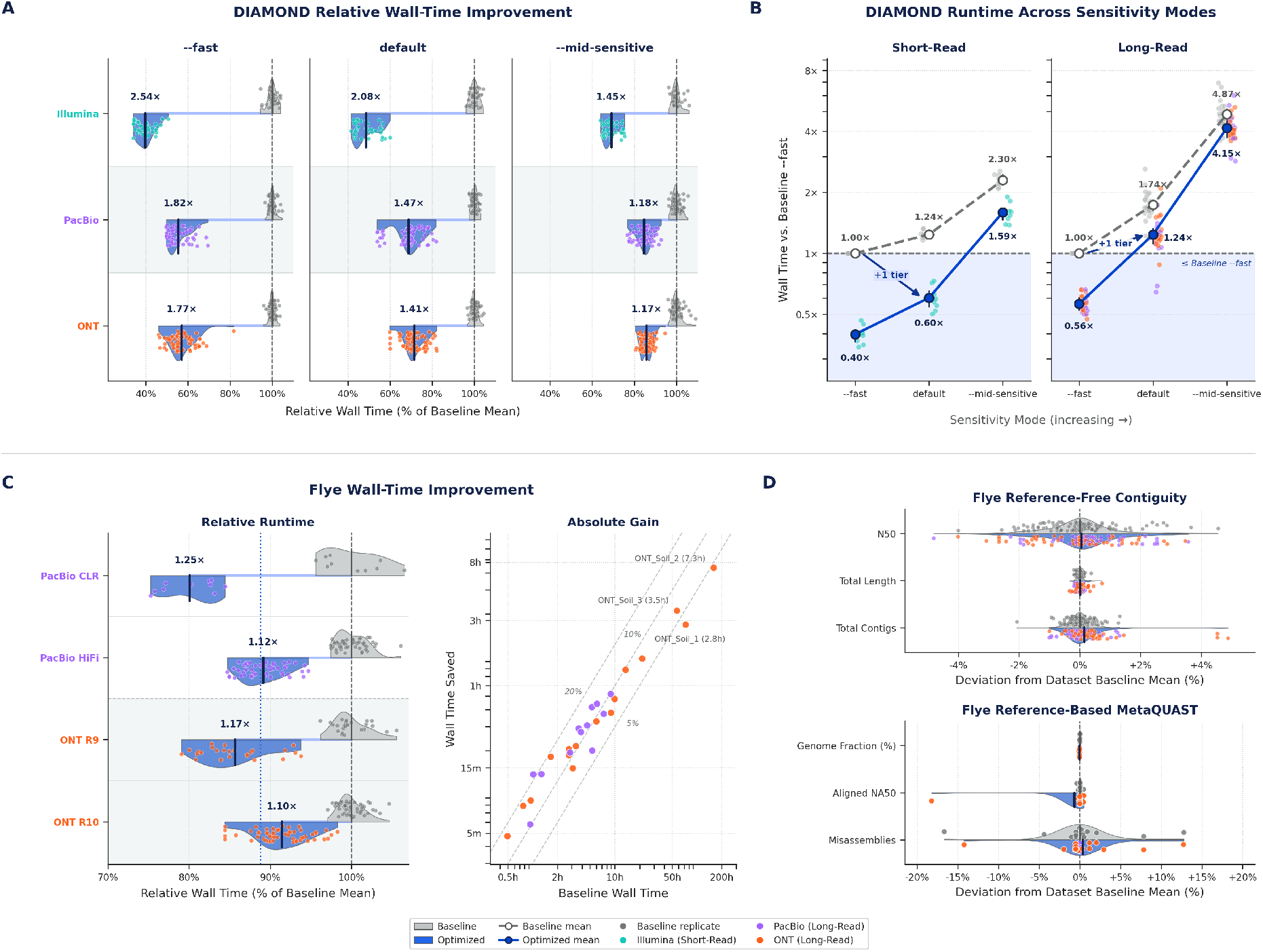
Output-invariant optimization accelerates DIAMOND and Flye across metagenomic datasets. **A**, **DIAMOND relative wall time**: split violins of wall time normalized to dataset baseline means across sensitivity modes and platforms (Illumina, *n* = 8; PacBio, *n* = 12; ONT, *n* = 16; 5 replicates per variant), preserving byte-exact outputs. **B**, **DIAMOND sensitivity–runtime trade-off** : group means (whiskers, IQR) and dataset means (faded points) relative to Baseline `--fast` on a log scale for short-read (*n* = 8) and long-read (*n* = 28) datasets; arrows (+1 tier) highlight upgrading from baseline `--fast` to Optimized default. **C**, **Flye wall-time improvement**: 64-thread Flye relative wall time by read preset (left; PacBio CLR *n* = 2, PacBio HiFi *n* = 10, ONT R9 *n* = 5, ONT R10 *n* = 11; 5 replicates per variant; dotted blue line, 88.8% mean) and per-dataset baseline runtime versus wall time saved (right, log–log scale; dashed diagonals mark 5%, 10%, and 20% reductions; up to 7.3 h saved per run, 26.0 h total across *n* = 28 datasets). **D**, **Flye quality equivalence**: percentage deviation from dataset baseline means for reference-free contiguity across all 28 datasets (top) and reference-based MetaQUAST across *n* = 5 simulated and mock communities (bottom). In **A**, **C** (left), and **D**, points show individual replicates and vertical black bars mark means.

As there is a performance ceiling with invariant optimizations, we used AlphaEvolve to search for novel algorithm heuristics that improve runtime while maintaining key performance metrics (Fig. 1C). AlphaEvolve accepts a codebase with EVOLVE-BLOCK-{START/END} markers demarcating mutable regions within a single file, a prompt template combining stochastically-sampled task instructions, domain context, and focus sentences to diversify exploration, and an automated evaluation function specifying a set of scoring criteria. Across iterative generations, individual models from a pool of available models propose targeted code modifications conditioned on these prompts and high-performing prior candidates from an evolutionary database. In contrast to the invariant approach, we explicitly allowed for, but did not require, variation in the final output, and enforced accuracy through multi-objective accuracy terms and/or scoring penalties if scores fell below pre-determined thresholds (Fig. 3).

**Figure 3:**
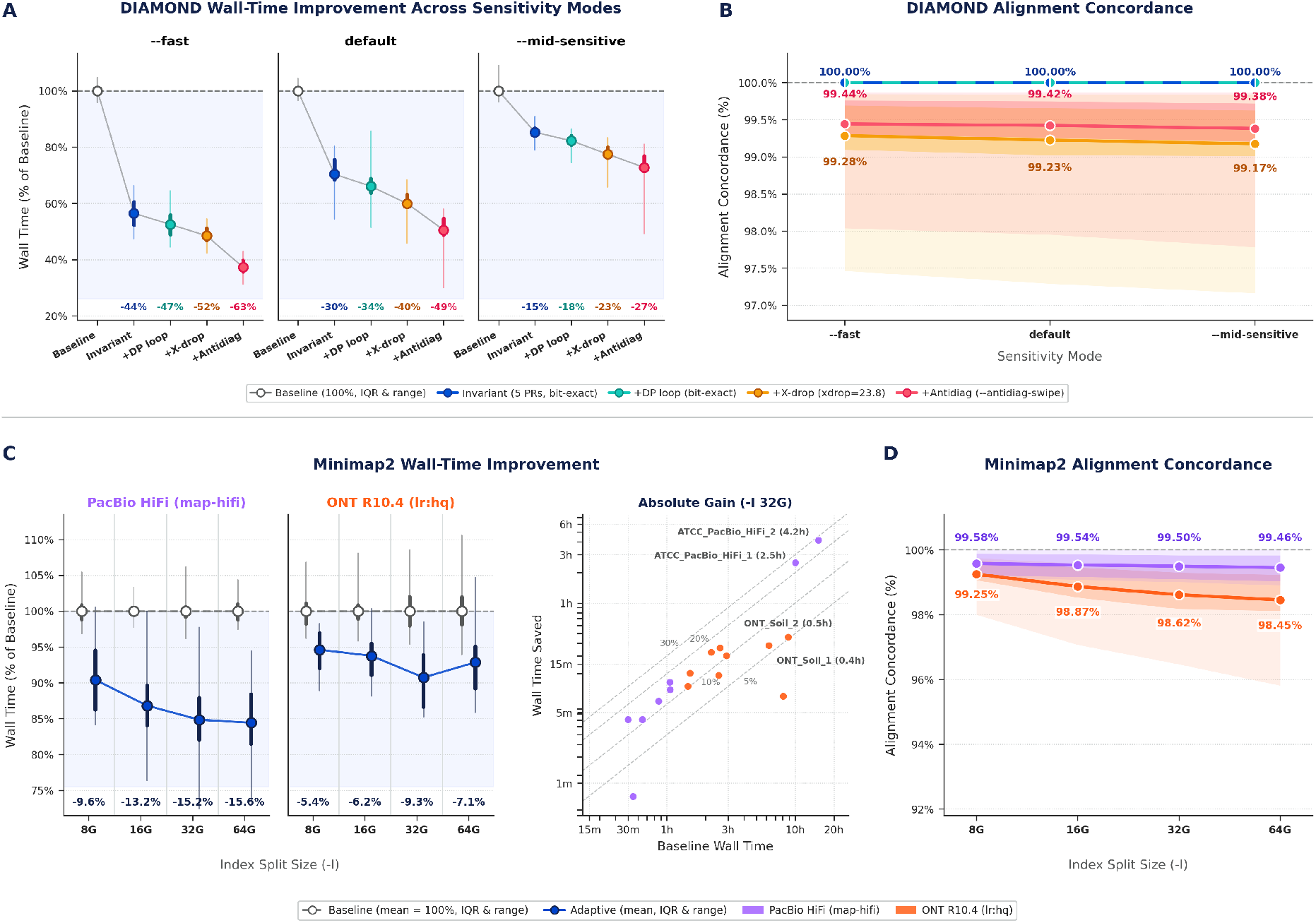
Evolutionary heuristics accelerate sequence alignment while preserving alignment concordance. **A**, DIAMOND wall time on 27 held-out long-read datasets across sensitivity modes for cumulative optimization stages: multi-agent output-invariant changes (Invariant), evolved DP inner loop without x-drop (+DP loop), with x-drop at 23.8 bits (+X-drop), and with the anti-diagonal kernel (+Antidiag). Values are normalized to each dataset’s baseline mean (dashed line); labels give mean reductions. **B**, DIAMOND concordance with baseline: percentage of reads whose top hit matches the baseline target with interval IoU ≥ 0.10. **C**, minimap2 wall time with and without --adaptive across index split sizes (-I) for eight PacBio HiFi (map-hifi) and nine ONT R10.4.1 (lr:hq) datasets, normalized to each dataset and split’s baseline mean (left), and per-dataset baseline wall time versus wall time saved at -I 32G (right, log–log scale; dashed diagonals mark 5%, 10%, 20% and 30% reductions; up to 4.2 hours saved per run on `ATCC_PacBio_HiFi_2`). **D**, minimap2 adaptive-mode concordance, measured as the percentage of baseline primary alignments (MAPQ ≥ 10) matching the same reference sequence with interval IoU ≥ 0.10. Markers show means; thick bars or inner ribbons show the IQR and thin whiskers or outer ribbons show the min–max range.

We applied this evolutionary search approach to DIAMOND and minimap2. For DIAMOND, two AlphaEvolve experiments targeted the banded 3-frame SWIPE routine [24] used in frameshift-aware `blastx` alignment, including a hybrid run seeded by a one-shot, model-generated patch. For minimap2, AlphaEvolve evolved `mm_map_frag_core()` within map.c against synthetic ground-truth human reads, maximizing runtime reductions while prioritizing mapping accuracy. In Supplementary Section S1, we provide considerations and lessons learned that can guide the design of evolutionary search-based optimization for bioinformatics.

Candidates from both tracks then passed through a series of verification and validation steps prior to upstream submission (Fig. 1D). Multi-change patches were decomposed into standalone, atomic pull requests (PRs) using a mix of models (Gemini 4 Argon [25], Gemini 4 Carbon [26], Claude Opus 5.5 [27], and Claude Fable 5.1 [28]), followed by ablation studies to drop changes lacking independent performance gains. Surviving PRs were benchmarked across diverse metagenomic datasets and parameter selections, pruning candidates that regressed on some datasets or caused unacceptable memory spikes.

All runtime, memory, and assembly-equivalence claims were evaluated with paired dataset-level statistical tests across replicate means (Methods; summary statistics in Supplementary Tables S1–S3).

### 2.1 DIAMOND

DIAMOND is a protein sequence aligner that was designed to be 100–10,000× the speed of BLAST via the double-indexing of both the query and target sequences [15]. We focused on optimizing the DIAMOND `blastx` workflow, which searches a translated DNA or RNA query against a protein reference database.

Through the output-invariant optimization process, we identified optimizations that decomposed into three candidate PRs, which we paired with a fourth commit generated via targeted prompting for parallel FASTQ file ingestion, as well as a fifth PR that fixed negative SIMD profile indexing and spurious range-check exceptions in the frameshift-aware alignment path, which had caused intermittent crashes on ultra-long-read datasets during development. Together, these optimizations targeted shared processes across the `blastx` workflow regardless of read type or sensitivity preset: input sequence ingestion and parsing, seed indexing, hash-join computation, low-complexity sequence masking, intermediate block merging, and output generation. As the fraction of execution time consumed by each algorithmic stage shifts across search sensitivities and input datasets, we swept across the `--fast, default`, and `--mid-sensitive` sensitivity parameters for all datasets.

Collectively, these optimizations significantly reduced wall-clock and CPU runtime across all tested sequencing chemistries and sensitivity parameters (Fig. 2A; Supplementary Figs. S1A,B, S2, and S3). Mean reductions in wall-clock runtime ranged from 60.2% (short-read datasets, `--fast` mode) to 14.3% (ONT datasets, `--mid-sensitive` mode), while mean CPU time across all 36 datasets decreased by 15.3%, 10.9%, and 6.3% in `--fast, default`, and `--mid-sensitive` modes, respectively. In general, short-read datasets experienced more benefit from the optimizations, including the optimized default now executing in 40% less wall-clock time than the baseline `--fast` mode (Fig. 2B). As expected, the relative runtime improvements diminished as sensitivity increased due to these optimizations principally targeting per-run work such as ingestion, masking, seed joining and output, whereas higher sensitivity modes spend proportionally more time in seed search and gapped alignment. Results were consistent for different block-size and repeat-masking configurations (Supplementary Fig. S4). These gains came at the cost of higher peak memory on long-read datasets: mean peak resident set size (RSS) increased by 37% to 39% across sensitivity modes for both PacBio and ONT datasets (4–5% for short-read datasets) (Supplementary Fig. S5). This increase was viewed as acceptable given the ability to reduce DIAMOND’s memory footprint using the block-size parameter (-b).

Because invariance precludes changes to the alignment heuristics themselves, we turned to evolutionary search in order to discover more performant heuristics. We focused on the `banded_3frame_swipe.cpp` file, which implements SIMD-vectorized 3-frame banded Smith–Waterman alignment when `frameshift-tolerant` alignment (-F 15) is enabled on long-read datasets.

To set up our first evolution, we wrapped the entirety of the `banded_3frame_swipe.cpp` file within EVOLVE-BLOCK markers and prompted AlphaEvolve to maximize throughput while requiring high concordance across a number of quality metrics (read-level alignment recall, per-read top-1 raw score ratio, and others) compared to DIAMOND commit ef05efd. After generating and analyzing 286 candidates that could successfully compile and run, we chose one program that was near the Pareto frontier in terms of runtime improvements and lines of code; we split its changes into two independent PRs. First, an invariant optimization simplified the inner scoring arithmetic and removed redundant boundary checks from the main alignment loop. Second, a configurable early-termination heuristic (`--swipe-xdrop`), paired with independent score tracking across the three reading frames, stops aligning against a database protein once its score drops substantially below its peak rather than scanning the remainder of the sequence.

The first PR, optimizing the dynamic programming inner loop (+DP loop; Fig. 3A), was output-invariant and reduced wall-clock time by 3.5–6.9% relative to the output-invariant build. The x-drop heuristic at 23.8 bits (`+X-drop`) reduced wall-clock time by a further 5.9–9.2%, for a combined 9.2–14.8% across sensitivity modes (Fig. 3A), at the cost of minor output changes. Relative to baseline, 99.99% of aligned reads were retained and 99.2–99.3% retained the same top-scoring target (lowest dataset, 97.3%; Fig. 3B).

For our second evolution, we adopted a distinct two-stage approach. First, we used Gemini 4 Argon in a one-shot workflow to prototype an opt-in, single-target anti-diagonal SIMD alignment kernel (`--antidiag-swipe`) tailored to wide frameshift bands. We then isolated this core alignment and routing logic inside `banded_3frame_swipe.cpp` and evolved it with AlphaEvolve across 565 successful candidates, improving alignment throughput on the evolution dataset by over 50% relative to the initial one-shot prototype. From this run, we identified three candidates with logically distinct optimizations: finer-grained per-group routing between multi-target SWIPE and the anti-diagonal kernel with incremental boundary cleanup; a cache-friendlier query profile layout paired with E-value cutoff pre-filtering; and compact bit-packed traceback storage with cropped second-pass alignment. Using Gemini 4 Carbon, we synthesized these optimizations into a single patch.

On our full benchmark suite, enabling `--antidiag-swipe` (`+Antidiag`, comprising all eight DIAMOND optimizations) reduced mean wall-clock time relative to +X-drop by 22.8% in `--fast` mode (28.7% CPU time), 15.4% in default mode (17.9% CPU), and 6.2% in `--mid-sensitive` mode (7.0% CPU). Relative to the original implementation, the full +Antidiag build reduced long-read wall-clock time by 62.7%, 49.5%, and 27.2%, respectively. Of these gains, the evolved changes contributed 33.5%, 27.9%, and 14.7% reductions beyond the output-invariant build. Anti-diagonal outputs retained 99.99% of baseline-aligned reads, and 99.4% of reads retained a concordant top alignment (same target protein, interval IoU ≥ 0.10; lowest dataset, 97.8%), slightly higher than `+X-drop` (99.2%; Fig. 3B). Peak RSS remained similar to the output-invariant build (an increase of 35% to 39% across the held-out long-read datasets; Supplementary Fig. S6).

### 2.2 Flye

Flye is a long-read *de novo* genome and metagenome assembler that constructs repeat graphs from error-prone disjointigs, resolves repeats, and performs multi-stage consensus and homopolymer polishing. The output-invariant optimization process produced eight independent PRs spanning several major computational stages of Flye: k-mer indexing, pairwise overlap detection, consensus generation, and homopolymer polishing.

Across the 28 long-read metagenomic datasets spanning `--nano-raw, --nano-hq, --pacbio-raw`, and `--pacbio-hifi` presets, the eight merged PRs reduced mean wall-clock time by 11.2% (1.13-times speedup; Fig. 2C) and mean CPU time by 13.4% (Supplementary Figs. S1C,D and S8), and also lowered peak memory, reducing mean peak RSS by 10.9% overall and by more than 10% (up to 36.5%) on 14 of 28 datasets, with no dataset increasing by more than 4.1% (Supplementary Fig. S9). Runtime decreased for all 28 datasets with the smallest reduction on `ONT_Soil_1` (3.9% reduction; Supplementary Fig. S7). Relative gains were largest for smaller datasets (mean 16.8% for runs under two hours versus 6.4% for runs over ten hours), although absolute time savings were greatest for the largest datasets (mean 55.7 min per run overall). This pattern is expected as the optimization PRs did not target repeat-graph construction and resolution, which dominated on the largest soil metagenomes (38–62% of total runtime). Repeat-graph resolution is therefore a clear target for future optimization of Flye.

Because multithreaded graph traversal and consensus polishing in Flye are non-deterministic across runs, we verified output equivalence across independent replicates (*n* = 5) using reference-free QUAST [29] on empirical metagenomes and MetaQUAST [30] on simulated (CAMI III) and mock community (ZymoBIOMICS D6310 and ATCC MSA-1003) reference panels (Methods). Across all contiguity and accuracy metrics—including total assembly length, contig count, N50/NA50, reference genome fraction, duplication ratio, mismatches and indels per 100 kbp, and misassembly counts—differences between baseline and optimized Flye remained indistinguishable from baseline run-to-run variance (Fig. 2D; Supplementary Fig. S10; Supplementary Table S3).

During evaluation across the full benchmark suite, we discarded a previously identified ninth candidate PR that passed initial smoke-test evaluation but caused unacceptable increases in peak RSS on ultra-long read datasets, underscoring the need to validate candidates across diverse read distributions prior to upstream submission (Fig. 1D).

### 2.3 Minimap2

Minimap2 is the *de facto* standard nucleotide sequence aligner for long reads, using a seed-chain-align approach for DNA and RNA sequences that achieved ≥30× runtime improvements on long-read alignment over competitor tools at its time of publication [20]. When we applied the output-invariant optimization process to minimap2, we discovered candidate optimizations that resulted in modest wall-clock reductions on individual datasets (3–17%). However, none of these invariant candidate optimizations generalized consistently across any single sequencing modality, so we did not propose invariant optimizations for minimap2.

Instead, we leveraged evolutionary search to introduce novel heuristics into minimap2. For the evolution that produced our candidate program, we generated synthetic human read data from T2T-CHM13 v2.0 with both Oxford Nanopore Technologies (ONT) R10.4.1 and PacBio HiFi error profiles. We used synthetic data to provide known ground-truth coordinates. In the prompt, we instructed AlphaEvolve to optimize the target code while conserving read-level assignments for reads with *MAPQ* ≥ 20. After generating 1,467 successfully executed candidates, we narrowed to a single candidate which was cleaned up using Gemini 3.1 Pro [31]. We then further simplified and generalized this heuristic using the multi-agent /teamwork workflow in Antigravity with Gemini 4 Neon [32] on four small metagenomic tuning datasets (two ONT R10.4.1 and two PacBio HiFi; Methods) against pre-built -x map-hifi indexes.

Minimap2 aligns query reads by first finding short seed matches (anchors) on the reference and then linking compatible anchors into chains. On highly repetitive reads or large references, matching seeds can generate a large volume of scattered, redundant anchors across the genome, dramatically increasing the computational cost of the chaining step. Our final adaptive heuristic mitigates this bottleneck through two complementary, self-normalizing mechanisms: first, it partitions each read’s sorted anchors into contiguous target clusters and prunes sparse, off-target clusters below a threshold scaled relative to the read’s largest cluster; second, it dynamically tightens the chaining search limits (`max_chain_iter, max_chain_skip`, and `long-join rmq_inner_dist`) as a function of each read’s excess anchor-to-largest-cluster ratio. Conceptually, these two modifications are expected to be most beneficial for aligning highly repetitive reads, such as those containing mobile genetic elements, plasmids, or ribosomal RNA, against metagenomic databases. Based on these modifications, we named this program adaptive mode, and have placed these changes behind a new command line interface (CLI) flag in the PR (`--adaptive`).

To measure whether this improvement generalized to metagenomic datasets, we evaluated adaptive mode relative to unmodified baseline minimap2 across 17 held-out datasets: eight PacBio HiFi (map-hifi) and nine ONT R10.4.1 (lr:hq). Because anchor counts and cluster noise depend on reference index chunk size, we measured each dataset at four chunk sizes (8G, 16G, 32G, and 64G). Empirical metagenomic reads lack known ground-truth coordinates, so we used confident primary alignments (*MAPQ* ≥ 10) from baseline minimap2 as a proxy ground truth and quantified mapping concordance as the percentage of reads matching the same reference sequence with reference-interval Intersection-over-Union (IoU ≥ 0.10; Methods).

Adaptive mode reduced mean wall-clock time by 9.6–15.6% for map-hifi and 5.4–9.3% for lr:hq across chunk sizes (Fig. 3C; Supplementary Fig. S11), with peak single-dataset savings reaching 4.2 hours (27.6% wall-time reduction) at 32G on `ATCC_PacBio_HiFi_2` while maintaining 99.99% concordance. Correspondingly, mean CPU time decreased by 12.9–18.7% for map-hifi and 6.1–10.1% for lr:hq across chunk sizes (Supplementary Fig. S12). Peak RSS was effectively unchanged across all eight preset × chunk-size configurations, with mean changes within −0.30% to +0.02% (Supplementary Fig. S13). Mapping concordance relative to baseline remained high across all chunk sizes for the held-out datasets, ranging from 99.5% to 99.6% for map-hifi and 98.5% to 99.3% for lr:hq (Fig. 3D; Supplementary Fig. S14).

## 3 Discussion

In this work, we accelerated three cornerstone tools on the computational critical path of mNGS-based pathogen surveillance using a human-centered, agent-led optimization approach. Across all three, frontier language models extracted performance headroom from heavily hand-tuned codebases while preserving output fidelity, with all changes merged by upstream maintainers. Although we focused on pathogen surveillance, neither the optimized tools nor the multi-agent discovery and verification framework are specific to metagenomics.

These contributions almost certainly leave further optimizations on the table. We prioritized human interpretability over absolute performance, often discarding AI-generated changes with large apparent speedups that touched ≥1000 lines of code. This restraint was even more critical for evolutionary search, where candidates more aggressively overfit the evaluation suite and can fail to generalize to untested parameters, hardware, and data formats. While relaxing these constraints may yield larger marginal speedups, it does so at the cost of slower maintainer acceptance and a heightened risk of regressions on untested edge cases. Given the importance of run-to-run and lab-to-lab reproducibility for clinical and public health applications, we consider packaging optimizations within official releases essential. This allows laboratories to update their software versions without compromising the comparability of results across sites and hardware platforms.

By releasing our methodology, we aim to encourage developers to apply similar approaches to the tools they develop and maintain, an effort far more impactful than any single group working in isolation. At the same time, lowering the barrier to autonomous code optimization risks inundating open-source maintainers with a high volume of poorly validated AI-generated PRs from well-intentioned contributors, shifting the burden of verification onto them. To mitigate this risk, we provide guiding principles for both contributors and maintainers (Box 1).

For pathogen surveillance, the operational value of these efficiencies depends on where compute sits in the overall workflow. For most mNGS applications, the direct cost of compute is small relative to the cost of wet-lab reagents, sequencing consumables, equipment, and labor, although this share varies widely with sample type, sequencing depth, pipeline design, and cloud provider. The main benefits of these optimizations are therefore faster turnaround and higher throughput where local computational resources are constrained, rather than savings on cloud compute.

Importantly, the value of turnaround time is non-linear. In time-critical clinical scenarios such as sepsis, delayed or inappropriate antimicrobial therapy is associated with increased mortality [33–35]. In early infectious disease outbreaks, delays to pathogen identification can substantially enlarge final outbreak size [36]. Under such cliff-edge dynamics, modest absolute runtime reductions can have outsized impact if they bring end-to-end processing below a critical decision threshold. With real-time nanopore-based sequencing [37], bioinformatic analysis increasingly sits directly on this critical path. Further, field deployments of portable sequencing during outbreaks, such as for Ebola and Zika virus [38, 39], often rely on laptops or modest local hardware with limited connectivity to cloud resources. In these settings, computational efficiency further determines which tools can run at all, making peak memory, alongside runtime, an important target for future work.

Optimizing these tools can also shift which ones are considered viable within a pipeline. For instance, Flye’s lengthy runtime on complex metagenomes often precludes *de novo* assembly in time- or cost-constrained settings; the optimizations described here modestly reduce this barrier. Similarly, our DIAMOND optimizations allow users processing short reads to select a higher-sensitivity alignment mode at no additional runtime penalty relative to the original implementation. This improvement can trigger cascading benefits across an entire analysis pipeline, as more precise upstream classification can reduce the need for intensive downstream steps.

We acknowledge, however, that the specific gains demonstrated in this study are an initial step rather than, on their own, a transformative change to pathogen surveillance. Many pipelines rely on alternative tools not optimized here; our targets were weighted toward long-read sequencing data, whereas short-read sequencing remains the predominant platform for many public health surveillance programs; and gains are parameter-sensitive, with DIAMOND relative improvements diminishing at higher sensitivity modes. Yet, when placed in the context of these limitations, the headroom for agentic optimization remains substantial. Even with a deliberately restricted scope, we achieved runtime improvements of 2.5-fold (DIAMOND, short-read datasets, `--fast` mode).

We therefore call on the community to pursue an order-of-magnitude reduction in the compute cost and latency of mNGS-based pathogen surveillance pipelines without compromising real-world sensitivity or accuracy. Reaching this target will require sustained effort at multiple levels: optimizing the bioinformatic tools themselves, as demonstrated here; improving how efficiently data move between tools within pipelines; selecting tools and parameters that best balance speed and accuracy for each surveillance application and environmental background; and more. Meeting this objective would place metagenomic analysis within the timeframes required for clinical decision-making and make mNGS feasible in compute-constrained settings, broadening its reach for pathogen surveillance worldwide.

Measuring progress toward this target requires a change in how tools are evaluated. The current practice of generating custom datasets and ad-hoc benchmarks for each tool is not fit for this new reality. Community efforts such as CAMI provide valuable standardized benchmarks for broad metagenome analysis [40, 41], but were not designed around pathogen surveillance and lack key diversity in pathogen read abundance, geographic origin, body site, sample type, and read depth, all of which can impact pipeline performance. Ideally, a future benchmark would be entirely simulated, ensuring that every read possesses an absolute ground truth. This surveillance-focused benchmark suite would allow pipeline owners to measure the impact of tools and parameter choice directly, while giving developers and agentic optimization approaches a set of targets that is less prone to overfitting.

Ultimately, computational efficiency is only one component of improving the cost-effectiveness and reach of mNGS-based pathogen surveillance. Achieving a step change in global bioresilience will also depend on innovations across the entire diagnostic continuum—including reducing the per-sample wet-lab cost of metagenomics, designing informative sample selection strategies [42], and increasing the raw information density of sequencing data, as demonstrated by the application of AlphaEvolve to DeepConsensus [43]. Lowering costs across this system would also have a compounding effect. As more samples are sequenced and analyzed, each subsequent sample can be compared against a richer baseline, increasing the ability to detect anomalies. When data are shared publicly, either as aggregate detection metrics or as sequences deposited in public databases, every participating program benefits.

Overall, the results described here demonstrate that agentic algorithm optimization can deliver maintainer-accepted, output-preserving or opt-in improvements to core bioinformatic tools. Scaling this approach across more algorithms and more targets will improve our collective ability to detect, characterize, and respond to emerging biological threats.

## Box 1

**Recommended practices for agent-led optimization of open-source bioinformatic Algorithms**

These recommendations reflect our experience in this project and discussions with maintainers. While following them may slow the pace at which optimizations are submitted, we expect that they shorten the path to inclusion in official releases and reduce the risk of maintainer burnout. One principle underlies all of them: **contributors should not create a labor asymmetry in which maintainers bear more of the work than those proposing the optimizations.**

**For contributors**

*Before initiating optimization experiments:*

- **Target repositories with external contributions.** Unless you are working directly with the maintainers, prioritize optimizations for repositories with a clear history of accepting community contributions, and avoid repositories that have evidently been left inactive.
- **Agree on logic-changing modifications in advance.** Before pursuing optimizations that alter an algorithm’s core logic or outputs, contact the maintainers and confirm they are willing to receive them. At least initially, such changes should be placed behind an opt-in command-line flag so that users keep the original behavior by default.
- **Harden and isolate the evaluation harness.** Consider expanding edge-case test coverage before optimizing, and keep tests, numerical tolerances, and benchmark scripts read-only during optimization to reduce the risk that agents tailor evaluations to their own patches.

*While preparing optimizations for review:*

- **Be selective when choosing PRs.** Every merged optimization adds code that maintainers must support indefinitely, so a runtime gain should justify its maintenance cost. In this project, we conservatively discarded optimizations that introduced bespoke abstractions or were disproportionately large relative to their standalone speedup (e.g., *≥*500 lines of code for a 3% global runtime improvement). However, because modest gains stack across complex codebases, maintainers may still welcome such trade-offs. Prior to submitting review-intensive PRs, coordinate with the maintainer to confirm their interest and bandwidth.
- **Minimize PR size.** Every line of code adds review burden for maintainers. In our hands, models often wrote unnecessarily defensive code; in scientific software, silent fallbacks can mask broken invariants instead of failing loudly. In our experience, iterative minimization combined with adversarial review by a second model produced noticeably smaller PRs.

*When submitting PRs:*

- **Split optimizations into logically independent PRs.** Small, independent PRs are generally easier to review than a single PR containing unrelated commits, and allow changes to be merged progressively rather than a single commit blocking the entire stack. In this project, frontier LLMs performed this decomposition well with human oversight.
- **Pace your submissions.** Many open-source maintainers work without dedicated funding, and a large volume of PRs can be overwhelming. Prioritize higher-impact changes rather than submitting many minor PRs simultaneously. If you submit several PRs, indicate which should be reviewed first.

**For maintainers**

- **Clarify your position on contributions.** Indicate whether you welcome AI-assisted optimizations, and under what conditions, for example in a CONTRIBUTING.md file. For instance, you can clarify whether you would only accept output-invariant optimizations, or if you want to ensure that all runtime improvements must not come at a cost to peak RSS.
- **Provide an automated output-invariance test.** If open to receiving output-invariant optimizations, a test that can be run on new PRs allows contributors to confirm invariance themselves.
- **Publish expectations for benchmarking.** Specify the evaluations and benchmarks a contribution must pass, ideally supported by test datasets distributed with the repository.
- **Consider machine-readable guidance (**AGENTS.md). Alongside CONTRIBUTING.md, a concise AGENTS.md (with invariance test commands, architectural or memory constraints, and off-limits files) may help coding harnesses follow repository norms at generation time rather than leaving them to PR review.

## 4 Methods

### 4.1 Target Software Baselines and Build Environment

All optimizations and baseline benchmarks were branched from and evaluated against fixed upstream commits prior to merging our pull requests: DIAMOND v2.2.8 (commit ef05efd), Flye v2.9.6-b1802 (commit 886b8c1), and minimap2 v2.31-r1302 (commit 3c28777). To eliminate toolchain-induced confounding, unmodified baseline and candidate binaries within each tool were compiled using identical unmodified upstream build configurations (default CMake/Makefile flags targeting x86-64) and compiler versions: GCC 13.3.0 for DIAMOND and GCC 15.2.0 for Flye and minimap2.

### 4.2 Datasets and Databases

To guard against benchmark overfitting and ensure robust generalization, held-out metagenomic evaluation datasets were kept distinct from the evolutionary search datasets used for algorithm optimization and tuning. Furthermore, to maximize the exploration of the algorithmic search space, the datasets used in evolutionary search were small to keep evolutionary evaluation cycles as short as possible. Complete dataset and database details are present in Supplementary Table S5 and Supplementary Table S6.

#### 4.2.1 Metagenomic Read Datasets Used for Comprehensive Evaluation

Across DIAMOND, Flye, and minimap2, we evaluated 28 publicly available long-read metagenomic datasets compiled from Supplementary Table 3 of Shaw et al. (2026) [44], Zhang et al. (2023) [45], and the CAMI III challenge, spanning four sequencing modalities: ONT R10.4.1 (*n* = 11), PacBio HiFi (*n* = 10), ONT R9.4.1 (*n* = 5), and PacBio CLR (*n* = 2). For DIAMOND, we additionally evaluated 8 Illumina short-read metagenomic datasets obtained from the Human Microbiome Project [46] (*n* = 4) and Tara Oceans [47] (*n* = 4). For DIAMOND evolutionary-search benchmarks, `ZYMO_ONT_GridION` was excluded because it contributed a subset of reads to the evolutionary search dataset. For minimap2, where `--adaptive` targets the lr:hq and map-hifi presets, four of the 21 ONT R10.4.1 and PacBio HiFi datasets were reserved for heuristic refinement (Section 4.4), and the remaining 17 (nine ONT R10.4.1 and eight PacBio HiFi) served as a held-out evaluation set.

#### 4.2.2 Datasets Used for Evolutionary Search

For DIAMOND, we generated a composite read dataset from two datasets reported in Zhang et al. (2023) [45]. To generate this dataset, we uniformly sampled 160k reads from `ZYMO_ONT_GridION` [48] and sequentially sampled 195k reads from `ATCC20_PacBio_CLR` [49].

For minimap2, synthetic reads were simulated from the complete Telomere-to-Telomere human reference assembly T2T-CHM13 v2.0 using Badread (v0.4.2) at 1× whole-genome coverage (∼3.0 Gbp total sequence per modality) [50]. PacBio HiFi reads were simulated using the pacbio2021 error and quality score model, with a read length distribution with mean 15.0 kb and standard deviation 3.0 kb, and Q-score distribution parameters of (27, 3). ONT reads were simulated using the default nanopore2023 error and quality score model with a characteristic long-tail length distribution of mean 15.0 kb and standard deviation 13.0 kb. Finally, simulated FASTQ files were converted to FASTA format using `paftools.js badread2fa` and the reference FASTA index. By embedding the chromosome, strand, and start/end coordinates directly into each read’s header, this process establishes the exact genomic ground truth required to evaluate downstream mapping accuracy.

#### 4.2.3 Reference Databases

Query sequences were aligned against the 2026_03 release of UniRef50 [51] for DIAMOND. For minimap2, query sequences were mapped against the 75 GB RefSeq nucleotide database and accompanying taxonomy files described by Marić et al. (2024) [52]. Last updated in 2022, this database contains bacteria, archaea, and human sequences whose assembly level property in RefSeq was “Complete Genome” or “Chromosome”. The reference database was pre-indexed at four index chunk sizes (8G, 16G, 32G, and 64G) using `minimap2 -x map-hifi -I {size} -d`.

### 4.3 Multi-Agent Prompting for Output-Invariant Optimization

To generate the output-invariant optimizations, we used Gemini 4 Argon to construct repository-specific multi-agent prompts based on a codebase audit. These prompts were executed using the /teamwork multi-agent framework in Google Antigravity (full prompts and a generalized prompt-generation skill are provided in the Supplementary Material). Each prompt coordinated a lead orchestrator and three specialized subagents: two optimization subagents assigned to disjoint hot-path subsystems and an adversarial “Red-Team” auditor tasked to review proposals for subtle invariance violations, IEEE-754 floating-point drift, SIMD bounds safety, thread races, and code bloat prior to compilation.

Modifications were stacked into at most five progressive, cumulative candidates under a budget of total benchmark evaluations. Before consuming an evaluation slot, each candidate was required to pass local compilation, unit tests, and a fast smoke-test check. Surviving cumulative source modifications were then decomposed into standalone, atomic PRs and minimized using Gemini 4 Argon, Gemini 4 Carbon, Claude Opus 5.5, and Claude Fable 5.1 prior to full benchmarking.

### 4.4 AlphaEvolve Configuration and Prompting

For evolutionary algorithm discovery, we demarcated target regions within a single source file using EVOLVE-BLOCK-START and EVOLVE-BLOCK-END markers and evolved them using AlphaEvolve [10] (full prompt templates for the optimizations in this manuscript are available in Supplementary Material). For each generation, a model probabilistically drawn from a pool of available models received a domain-specific system prompt, architectural and compilation constraints, top-scoring prior programs sampled from an evolutionary archive, the current parent program, and stochastically sampled task instructions and focus sentences.

For DIAMOND (`banded_3frame_swipe.cpp`), we ran two evolutions on the evolution dataset against full UniRef50 (`-F 15 --range-culling --top 10 --masking seg`) on 32-thread AMD EPYC Milan nodes, weighting alignment-extension speedup (70%) and total wall-clock speedup (30%). Accuracy was gated against unbanded full-matrix Smith–Waterman (`--band 1000000`) on a ground-truth read subset alongside full-dataset floors. The first evolution wrapped the full file directly; to overcome AlphaEvolve’s single-file constraint, the second evolution was seeded with a one-shot multi-file Gemini 4 Argon patch implementing an anti-diagonal AVX2 3-frame kernel, evolved across 565 candidates, and consolidated from three top candidates using Gemini 4 Carbon.

For minimap2, we seeded mm_map_frag_core() in map.c with an initial dynamic anchor-subsampling heuristic and prompted AlphaEvolve to explore anchor-density triggers, non-linear subsampling limits, and thread-local online read statistics across simulated ONT R10.4.1 and PacBio HiFi T2T-CHM13 v2.0 datasets. Each candidate was evaluated by mapping the simulated HiFi (map-hifi) and ONT (map-ont) reads to T2T-CHM13 v2.0 with 12 threads on AMD Milan CPUs. AlphaEvolve jointly maximized a weighted log-AUC (wAUC) of the mapeval-style ROC curve for each dataset (fraction of reads mapped versus cumulative mapping error rate, 10*^−^*^6^ to 10*^−^*^2^, with greater weight on low error rates) alongside negated wall-clock time, CPU time, and peak memory; the prompt additionally instructed preserving read-level assignments for reads with MAPQ ≥ 20. Across 1,548 candidates (1,467 of which successfully executed), AlphaEvolve replaced the initial anchor-subsampling seed with an anchor-cluster pruning heuristic and a chaining heuristic that modulated max_chain_iter and max_chain_skip, which we then cleaned up with Gemini 3.1 Pro. To further simplify and generalize the heuristic, we used the multi-agent /teamwork workflow in Antigravity with Gemini 4 Neon across four small metagenomic datasets (two ONT R10.4.1 (ONT_Gut_2 and ONT_Gut_3) and two PacBio HiFi (HiFi_Seawater_1 and HiFi_Human_Gut_4)). This refinement replaced fixed anchor-budget thresholds with self-normalizing cluster-relative pruning and extended the chaining heuristic to additionally modulate rmq_inner_dist, yielding the final patch.

### 4.5 Algorithm Evaluation

All algorithmic evaluations displayed in the manuscript were executed on Google Compute Engine (GCE) virtual machine (VM) instances running Ubuntu 24.04 LTS (ubuntu-minimal-2404-lts-amd64) on Intel Xeon Scalable processors with pd-balanced persistent boot disks. Each (binary, dataset, parameter setting, replicate) combination was executed on its own freshly provisioned, self-deleting VM, scheduled across multiple GCE regions according to capacity; baseline and candidate binaries were therefore not co-located on the same physical host. If a run exited with a non-zero status, it was restarted on the same VM (up to five restarts for DIAMOND and two for Flye). No DIAMOND or Flye run ultimately required a restart for the final evaluations displayed here.

#### 4.5.1 DIAMOND

DIAMOND benchmarks were run on Intel Ice Lake n2-highmem-96 instances (96 vCPUs, 768 GiB RAM). Input FASTQ files, the UniRef50 database (uniref50.dmnd), and executables were staged to the boot disk and sequentially read into the OS page cache, followed by one untimed warmup execution of the identical command, a second page-cache pass, and a 60 s cooldown before the timed run. We executed diamond `blastx` using 96 worker threads (-p 96) across *n* = 5 independent replicates under three sensitivity modes (`--fast, default`, and `--mid-sensitive`). Short-read datasets used `--masking seg -b 12 -c 1`; long-read datasets additionally enabled frameshift-aware alignment and range culling (`-F 15 --range-culling --top 10`). Evolutionary-search variants were evaluated on the 27 held-out long-read datasets (excluding ZYMO_ONT_GridION): multi-agent output-invariant changes (Invariant), plus the evolved SWIPE changes with x-drop disabled (`--swipe-xdrop` 0; +DP loop), with `--swipe-xdrop` 23.8 (+X-drop), and with both `--swipe-xdrop` 23.8 and `--antidiag-swipe` enabled (+Antidiag).

#### 4.5.2 Flye

Flye benchmarks were run on n2-highmem-64 instances (64 vCPUs, 512 GiB RAM) pinned to Intel Ice Lake processors, except for three memory-intensive PromethION metagenomes (ONT_Soil_1, ONT_Soil_2, and ONT_Soil_3), which ran on matching 64-vCPU Intel Ice Lake m3-ultramem-64 instances (1,952 GiB RAM). Across *n* = 5 independent replicates per dataset, we executed Flye with 64 threads (--threads 64) and chemistry-matched presets (--nano-raw, --nano-hq, --pacbio-raw, or --pacbio-hifi), with --meta enabled.

#### 4.5.3 Minimap2

Minimap2 benchmarks were run on the 17 held-out metagenomic datasets using Intel Ice Lake n2-highmem-64 instances (64 vCPUs, 512 GiB RAM), staging input FASTQ files into an in-memory RAM disk while keeping pre-built .mmi indexes, --split-prefix temporary files, and output SAM files on persistent boot disk. Across *n* = 3 replicates and four index split sizes (-I configured at 8G, 16G, 32G, and 64G), we ran minimap2 with 16 worker threads (-t 16) pinned to a single NUMA node, --secondary=no, and --sam-hit-only. Alignment presets matched read chemistry (-ax lr:hq for ONT R10.4.1, -ax map-hifi for PacBio HiFi), with --adaptive appended for adaptive-mode runs.

### 4.6 Performance Metrics

#### 4.6.1 Runtime and Memory Measurement

For each timed execution, elapsed wall-clock runtime was recorded by the Python execution harness (time.monotonic for DIAMOND and Flye; time.time for minimap2), while total CPU time (ru_utime + ru_stime) and peak RSS (ru_maxrss) were collected via Linux kernel child-process resource accounting (os.wait4 and resource.getrusage).

#### 4.6.2 DIAMOND Alignment Concordance

For DIAMOND, output equivalence against baseline replicate 1 was evaluated first via whole-file SHA-256 digest matching. Whenever file digests differed, we reduced each output to one top-scoring alignment per query read, selected by highest bitscore, with ties broken by percent identity, alignment length, target identifier, and target and query start coordinates. Evaluation was restricted to the *N* reads with at least one alignment in the baseline output. For each read *r*, we defined the target interval [*t_s_, t_e_*] of its top alignment as the 1-based inclusive range spanned by sstart and send on the matched protein. Comparing candidate (*p_m_, t_s,m_, t_e,m_*) against baseline (*p_b_, t_s,b_, t_e,b_*), where *p* denotes the matched target protein, we assigned *IoU_r_* = 0 if the read had no alignment in the candidate output or its top alignment matched a different protein (*p_m_* ≠ *p_b_*); otherwise, *IoU_r_* = *I_r_/U_r_*, where *I_r_* = max(0, min(*t_e,b_, t_e,m_*) − max(*t_s,b_, t_s,m_*) + 1) and *U_r_* = (*t_e,b_* − *t_s,b_* + 1) + (*t_e,m_* − *t_s,m_* + 1) − *I_r_*. Following the 0.10 threshold used for minimap2, a read was scored as concordant if *IoU_r_* ≥ 0.10, and we report the percentage of concordant reads among all *N* evaluated reads (Fig. 3B). We additionally report read-level recall (the percentage of the *N* reads with any alignment in the candidate output) and top-target concordance (the percentage whose top alignment matched the same protein as the baseline).

#### 4.6.3 Flye Assembly Quality Metrics

Because multithreaded assembly in Flye is non-deterministic across runs, we evaluated contigs ≥ 1,000 bp across all replicates using QUAST [29], MetaQUAST [30], as well as full-FASTA contiguity summaries. For real-world metagenome datasets without ground truth assemblies, we measured the following QUAST metrics (-m 1000): total assembly length, total contigs, largest contig, assembly N50, mean contig length, and assembly L50. For simulated and mock community metagenome datasets with ground truth assemblies, we measured the following MetaQUAST metrics (--max-ref-number 0 -m 1000 --fragmented --min-alignment 500 --unique-mapping): genome fraction (%), total aligned length, duplication ratio, largest alignment, aligned NA50, aligned LA50, mismatches per 100 kbp, indels per 100 kbp, and misassemblies. MetaQUAST was run against three reference panels: the CAMISIM Gold Standard Assembly, the 8 bacterial reference genomes of the ZymoBIOMICS Microbial Community Standard D6310 (where we excluded the two fragmented draft yeast references), and the 20-organism ATCC MSA-1003 reference panel.

#### 4.6.4 Minimap2 Alignment Concordance

To quantify alignment concordance on empirical metagenomic datasets lacking ground-truth coordinates, we compared candidate primary alignments against replicate 1 of baseline minimap2 for each dataset and index split size combination. Evaluation was restricted to the *N* reads for which baseline minimap2 produced a mapped primary alignment with *MAPQ* ≥ 10. For each read *r*, we defined its mapped reference interval [*s, e*) on contig *c* from the 1-based alignment start *s* = *POS* and *e* = *s* + *L_ref_*, where *L_ref_* sums the lengths of reference-consuming CIGAR operations (*M*, *D*, *N*, *=*, and *X*). Comparing modified candidate (*c_m_, s_m_, e_m_*) against baseline (*c_b_, s_b_, e_b_*), we assigned *IoU_r_* = 0 if the read was unmapped in the candidate output or mapped to a different reference contig (*c_m_* ≠ *c_b_*); otherwise, we computed *IoU_r_* = *I_r_/U_r_*, where *I_r_* = max(0, min(*e_b_, e_m_*) − max(*s_b_, s_m_*)) and *U_r_* = (*e_b_* − *s_b_*) + (*e_m_* − *s_m_*) − *I_r_*. Adopting the 0.10 overlap threshold from minimap2’s paftools.js mapeval, a candidate alignment was scored as concordant if *IoU_r_* ≥ 0.10, and we report the percentage of concordant reads.

#### 4.6.5 Statistical Analysis

All statistical comparisons were performed at the dataset level to avoid pseudoreplication across technical replicates. For each dataset *d*, replicate measurements were collapsed to their mean for the baseline (*T̄*_base*,d*_) and optimized (*T̄*_opt*,d*_) builds. For runtime and peak memory, per-dataset log-ratios Δ*_d_* = log(*T̄*_opt*,d*_/*T̄*_base*,d*_) were evaluated using a two-sided paired Wilcoxon signed-rank test, paired with a two-sided paired *t*-test on Δ*_d_* to obtain 95% confidence intervals on the geometric mean percentage change (exp(Δ̄)−1)×100. Benjamini–Hochberg false discovery rate (FDR) correction was applied within each metric family. Comparisons were unstratified across all matched datasets for Flye (*n* = 28) and DIAMOND (*n* = 36 datasets per sensitivity mode for output-invariant comparisons; *n* = 27 held-out long-read datasets per sensitivity mode for evolutionary search comparisons), and stratified by sequencing preset (map-hifi, *n* = 8; lr:hq, *n* = 9) and index split size (-I) for minimap2 (*n* = 17 held-out datasets). For non-deterministic Flye assembly quality metrics (QUAST, *n* = 28; MetaQUAST, *n* = 5), output equivalence was assessed via paired dataset-level 90% confidence intervals (corresponding to two one-sided equivalence tests [TOST] at *α* = 0.05) and paired Wilcoxon signed-rank tests. Main-text and figure summaries report arithmetic means across datasets, whereas Supplementary Tables S1–S2 report geometric mean changes from the paired log-ratio tests.

## 5 Data availability

All evaluations are based on publicly available data. Detailed dataset descriptions are provided in the supplementary material.

## 6 Code availability

PR and commit IDs for all code changes described in this manuscript are available in Supplementary Table S4. All models (or their successors) and agentic features used in this project are publicly available. AlphaEvolve is generally available on Google Cloud.

## 7 Acknowledgments

We thank Matej Balog, Charlie Beattie, Molly Beck, Alexey Cherepanov, Olufemi Duduyemi, Andreas Fidjeland, Gemma Gibbs, Evie Gray, Fred Hersch, Suyash Lakhotia, Heng Li, Antonia Mould, Francesca Pietra, Uchechi Okereke, Akvilė Žemgulytė, and Augustin Židek for their contributions to this work. BJB acknowledges the Max Planck Computing and Data Facility for support with computational resources used for the general development of DIAMOND.

