## Supplementary Material for "Accelerating Metagenomics-Based Pathogen Surveillance with Agentic Algorithm Optimization"

#### S1 Evolutionary Search Lessons Learned

This section provides guidance on how to choose algorithms suited to evolutionary search and on setting up an evolution. We derived many of these lessons learned from extensive, ultimately unsuccessful attempts to apply AlphaEvolve to Flye prior to the release of Gemini 4 Argon.

##### S1.1 Choosing a target

- **Ensure run-to-run variability is smaller than the expected improvement.** AlphaEvolve preferentially builds on candidates that show apparent uplift, so stochastic improvements over baseline can be mistaken for genuine gains and lead the search down unproductive paths. This criterion is especially important for non-deterministic algorithms, such as Flye.

- **Favor evaluations that complete in a short period of time.** The main strength of evolutionary search is its ability to draw and build on an archive of previously evaluated candidates, which requires many generations within a tractable time frame. We've used an arbitrary target of completion within two hours. Evolution dataset selection can be highly consequential to the overall runtime, and downsampling read datasets is one strategy. However, aggressive downsampling can also impact optimization generalizability, as experienced for Flye. Applying invariant optimizations for runtime first can help. Even modest runtime reductions compound across thousands of evaluations, accelerating the search even when the evolution itself does not target runtime.

- **Profile before choosing where to evolve.** Profiling runtime and memory across an algorithm's stages can identify promising targets, as well as ones where little end-to-end improvement will be feasible. However, a stage that dominates runtime does not necessarily have headroom for optimization, so profiling should inform the choice rather than determine it.

- **Check that the target optimization fits within a single file.** The AlphaEvolve implementation used in this study evolves one file at a time, which excludes optimizations requiring coordinated changes to functions or state across multiple files. One workaround (used in our DIAMOND evolution) is to generate a multi-file optimization in a single pass with a frontier LLM, then isolate and evolve the single-file core logic with AlphaEvolve while scoring candidates against either the original, unmodified baseline or the single pass optimized target.

##### S1.2 Setting up an evolution

- **Design the evolution dataset to mitigate overfitting.** AlphaEvolve is effective at optimizing for the task it is given, but equally prone to overfitting to it, including the characteristics of the evolution dataset, the parameters used, and the evaluation hardware.

Choose or generate the evolution dataset with care and, where feasible, evaluate candidates across multiple datasets and parameter combinations during evolution.

- **Encode accuracy requirements as penalties.** AlphaEvolve accepts a composite scoring function. When optimizing for non-output metrics such as runtime or peak memory, enforce a minimum accuracy by applying a stark scoring penalty whenever accuracy falls below a chosen threshold.

- **Use task instructions and focus sentences to steer exploration.** AlphaEvolve can add task instructions and focus sentences to the core prompt, each applied with a user-specified probability. If you have specific hypotheses or directions to explore, these can be drafted with a frontier LLM.

### S2 Supplementary Figures

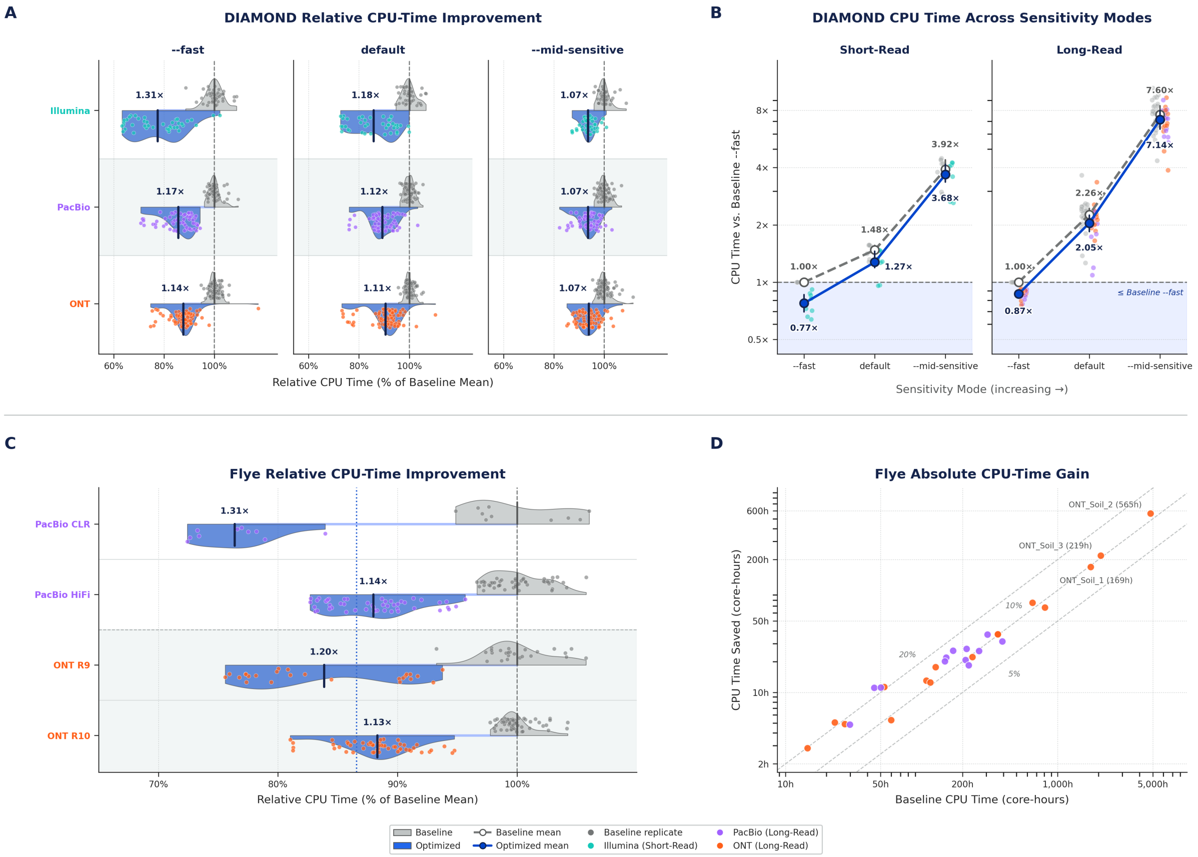


Figure S1: **CPU-time reductions from output-invariant optimizations in DIAMOND and Flye.** **A**, Relative CPU time (% of dataset Baseline mean) for DIAMOND across sensitivity modes (`--fast`, `default`, `--mid-sensitive`) stratified by sequencing technology across $n = 36$ metagenomes (5 replicates per variant; vertical ticks indicate group means). **B**, DIAMOND CPU time across sensitivity modes normalized to each dataset's Baseline `--fast` CPU time (log scale; circles and error bars denote dataset means and interquartile ranges for $n = 8$ short-read and $n = 28$ long-read datasets). **C**, Flye 64-thread relative CPU time across sequencing chemistries ($n = 28$ long-read metagenomes, 5 replicates per variant; blue dotted line indicates the overall dataset mean of 86.6%). **D**, Per-dataset baseline CPU core-hours versus CPU core-hours saved for Flye on log–log axes (up to 565 core-hours saved on `ONT_Soil_2`; dashed lines denote 5%, 10%, and 20% reductions).

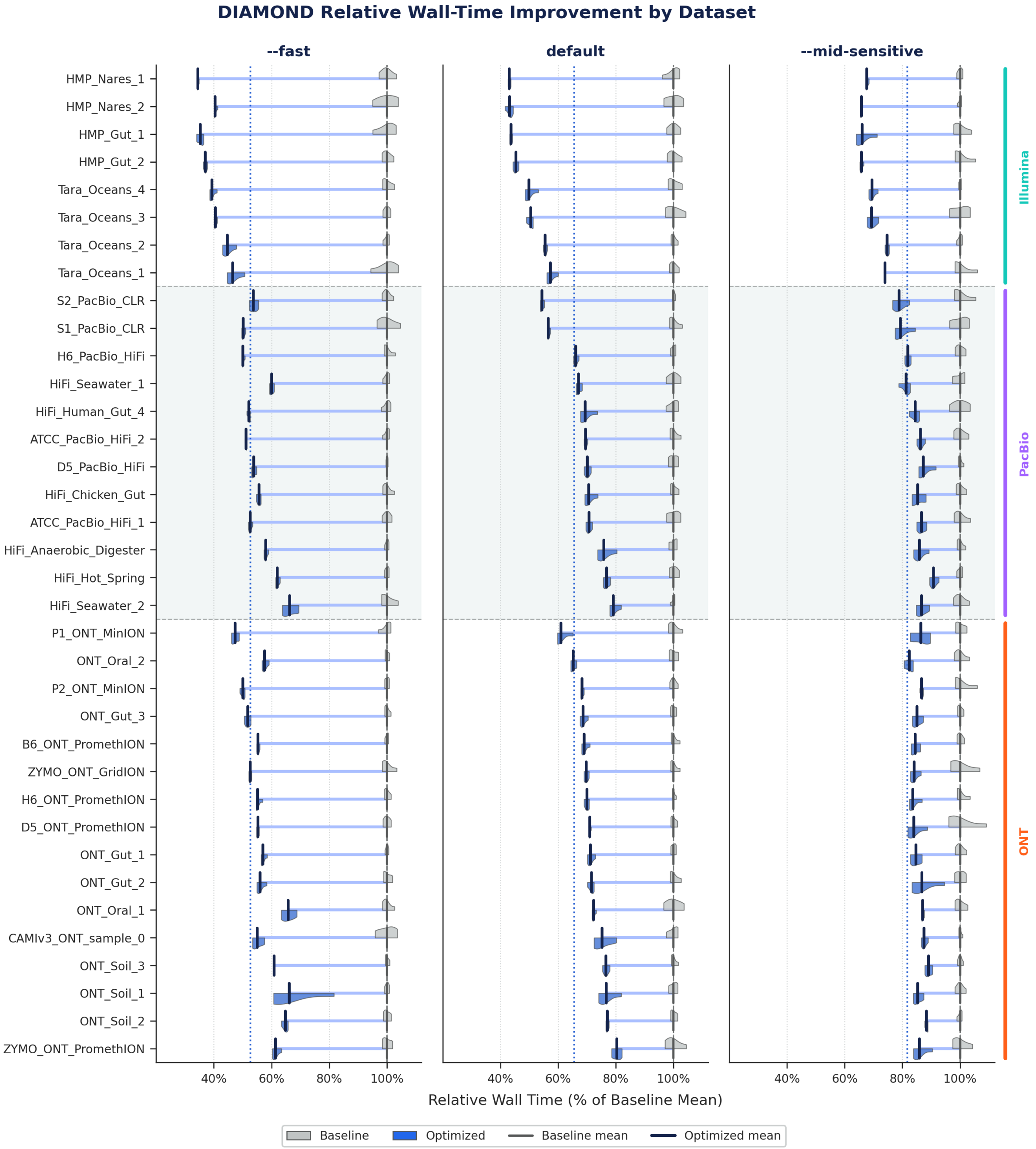


Figure S2: **Per-dataset DIAMOND runtime with output-invariant optimizations.** Wall-clock runtime of the optimized build relative to each dataset's baseline mean (100%, dashed line) for `--fast` (left), `default` (center), and `--mid-sensitive` (right) modes across 8 Illumina, 12 PacBio, and 16 ONT datasets. Split violins show baseline (grey) and optimized (blue) replicate distributions ($n = 5$ each); vertical bars mark means, and the dotted blue line marks the mean across datasets for each mode. Datasets are grouped by platform and ordered by relative runtime in `--fast` mode. All outputs were byte-identical to baseline.

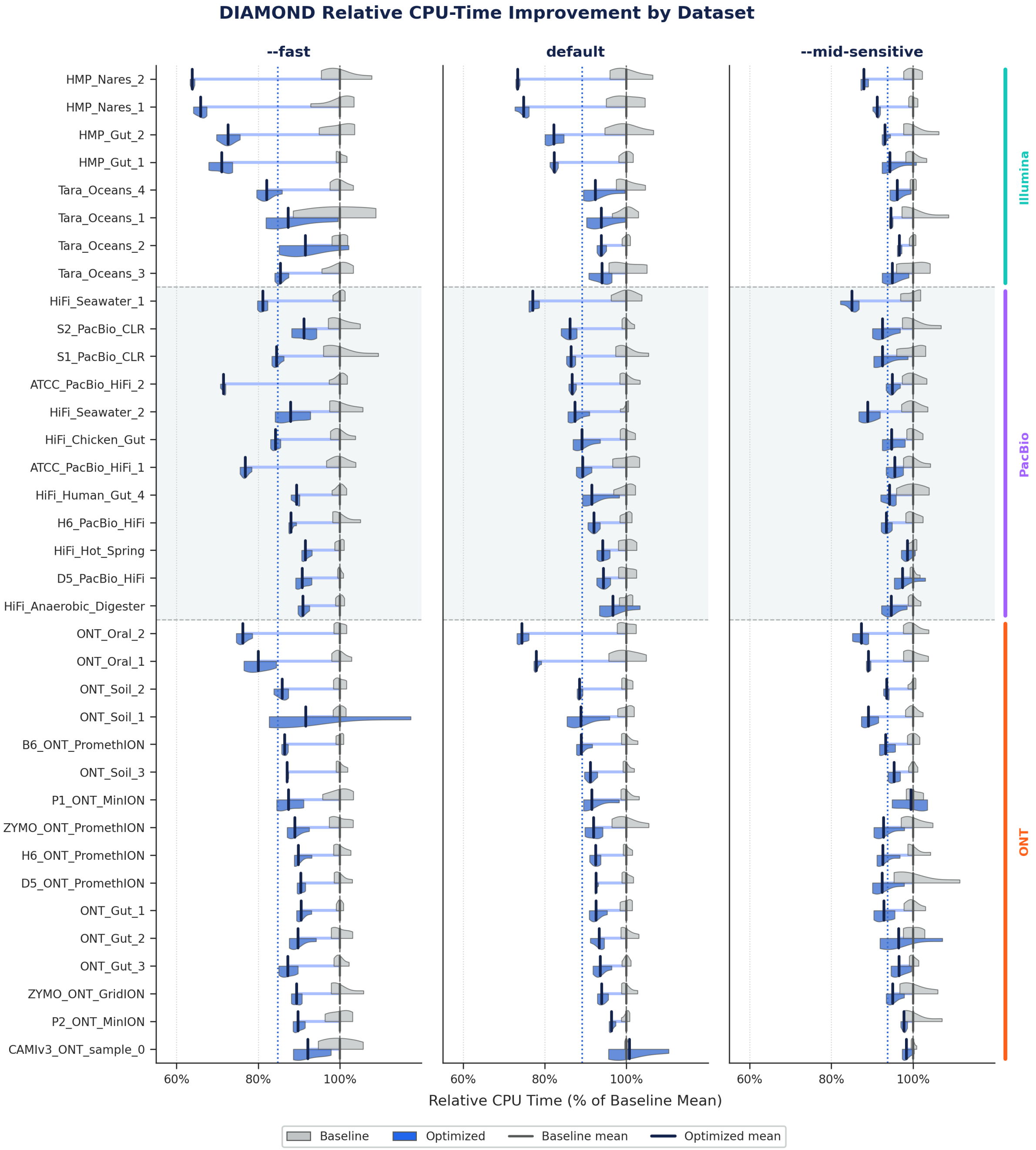


Figure S3: **Per-dataset relative CPU-time improvement for DIAMOND across sensitivity modes with output-invariant optimizations.** Relative CPU time (% of dataset Baseline mean) across all $n = 36$ metagenome datasets stratified by sequencing technology (`Illumina`, `PacBio`, `ONT`) and ordered within each technology by `default`-mode relative CPU time (5 replicates per variant). Split violins show Baseline (grey) and Optimized (blue) replicate distributions with vertical ticks indicating variant means and blue dotted lines indicating the dataset mean within each sensitivity mode (`--fast`: 84.7%; `default`: 89.1%; `--mid-sensitive`: 93.7%).

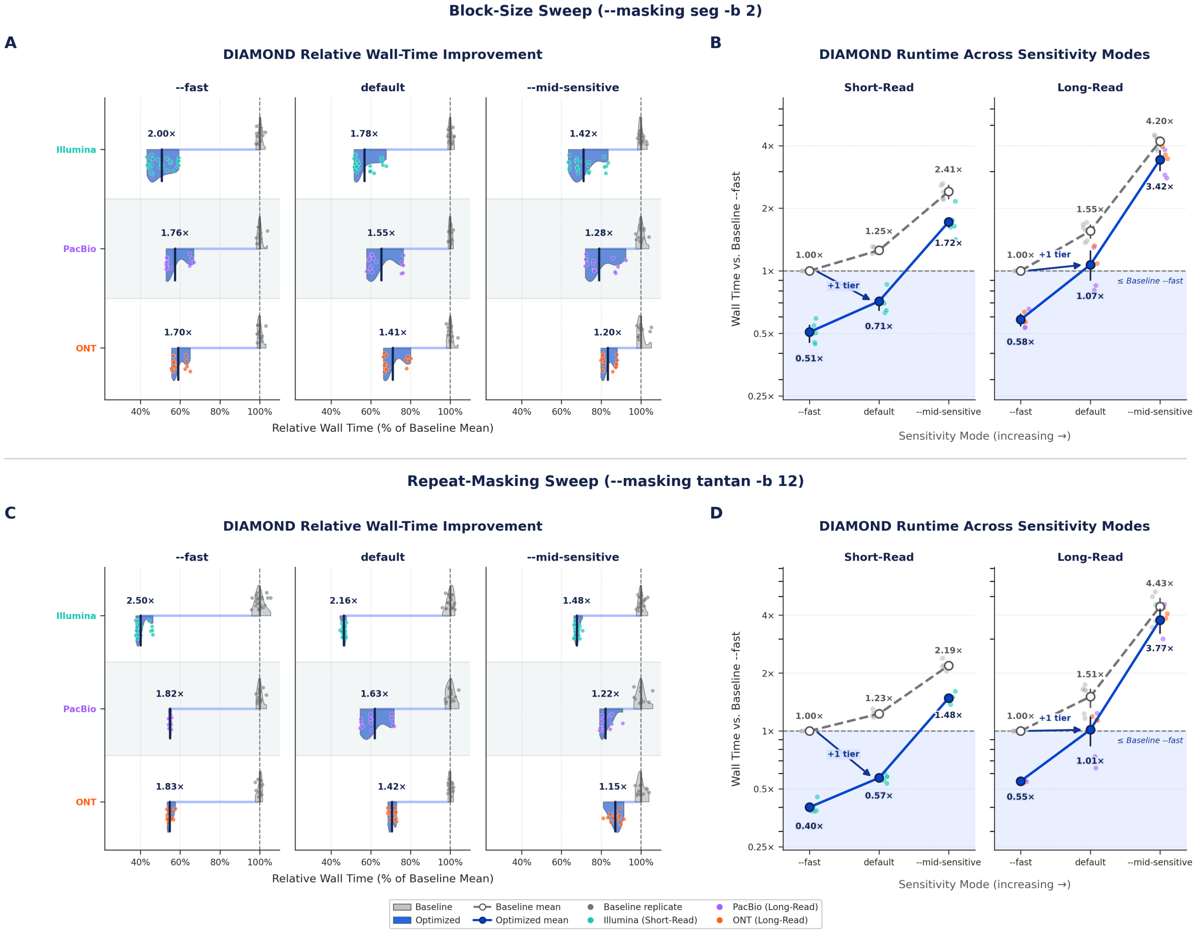


Figure S4: **Generalization of DIAMOND output-invariant speedups across block-size and repeat-masking configurations.** **A**, **B**, Block-size sweep using DIAMOND's standard workstation block size (`--masking seg -b 2 -c 1`; $n = 11$ metagenomes across `Illumina`, `PacBio`, and `ONT`, 5 replicates per variant, 165/165 optimized runs byte-identical to Baseline): relative wall-time improvement by sequencing technology (**A**) and wall time normalized to each dataset's Baseline `--fast` runtime across sensitivity modes (**B**). **C**, **D**, Repeat-masking sweep using probabilistic `tantan` masking (`--masking tantan -b 12 -c 1`; $n = 11$ metagenomes, 5 replicates per variant): relative wall-time improvement by sequencing technology (**C**) and cross-mode runtime scaling relative to Baseline `--fast` (**D**). Vertical ticks in **A**, **C** indicate variant means; circles and error bars in **B**, **D** denote dataset means and interquartile ranges.

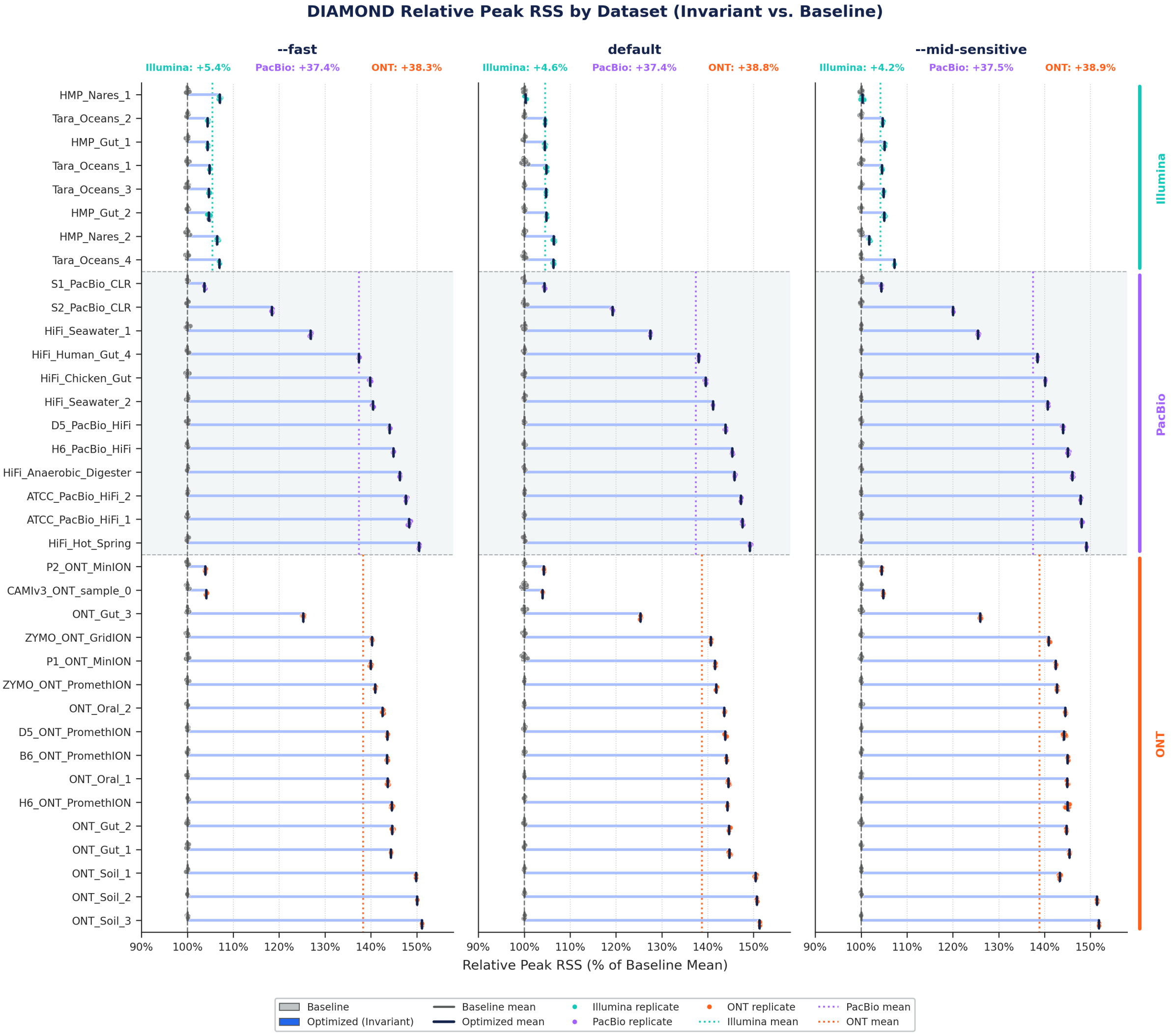


Figure S5: **Per-dataset relative peak RSS for output-invariant DIAMOND (`Invariant`) versus baseline.** Split half-violin plots show replicate-level peak resident set size (RSS) expressed as a percentage of each dataset's baseline mean across $n = 36$ short-read and long-read metagenomic datasets across three sensitivity modes (`--fast`, `default`, and `--mid-sensitive`). Upper grey halves and dark grey vertical ticks show baseline replicates and means (100%); lower blue halves, colored dots (teal: Illumina, purple: PacBio, orange: ONT), and dark blue vertical ticks show `Invariant` replicates and means. Dotted vertical lines and panel headers indicate arithmetic platform means. Across all 36 datasets, `Invariant` resulted in an increased peak memory footprint.

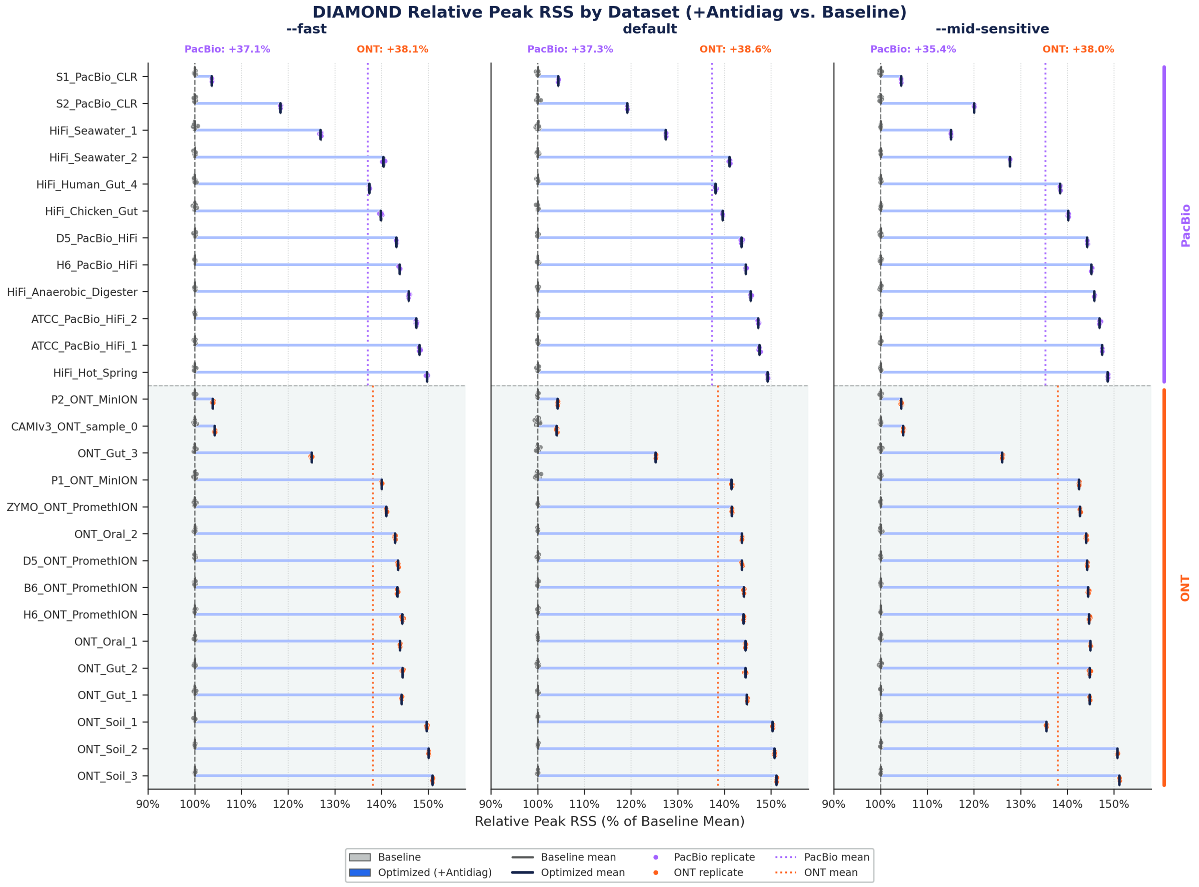


Figure S6: **Per-dataset relative peak RSS for fully optimized DIAMOND (`+Antidiag`) versus baseline.** Split half-violin plots show replicate-level peak resident set size (RSS) expressed as a percentage of each dataset's baseline mean across $n = 27$ held-out long-read metagenomic datasets across three sensitivity modes (`--fast`, `default`, and `--mid-sensitive`). Upper grey halves and dark grey vertical ticks show baseline replicates and means (100%); lower blue halves, colored dots (purple: PacBio, orange: ONT), and dark blue vertical ticks show `+Antidiag` replicates and means. Dotted vertical lines and panel headers indicate arithmetic platform means. Across all 27 datasets, `+Antidiag` resulted in an increased peak memory footprint.

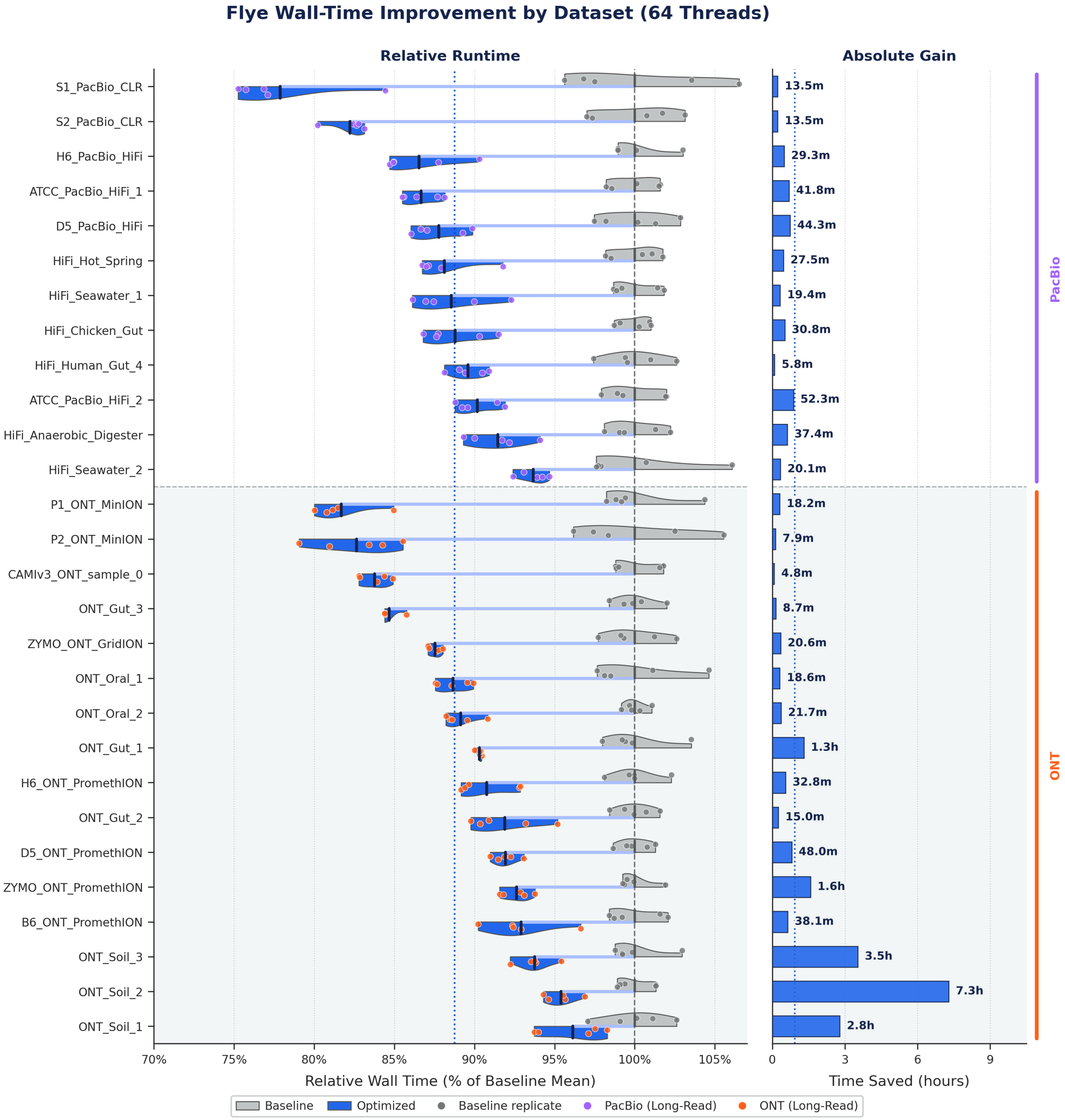


Figure S7: **Per-dataset Flye runtime with output-invariant optimizations (64 threads). Left**, wall-clock runtime of the optimized build relative to each dataset's baseline mean (100%, dashed line) for 12 PacBio and 16 ONT datasets. Split violins show baseline (grey) and optimized (blue) replicate distributions ($n = 5$ each; points colored by platform); vertical bars mark means, and the dotted blue line marks the mean across all datasets (88.8%). **Right**, mean wall-clock time saved per run; the dotted line marks the mean across datasets (55.7 min). Datasets are grouped by platform and ordered by relative runtime.

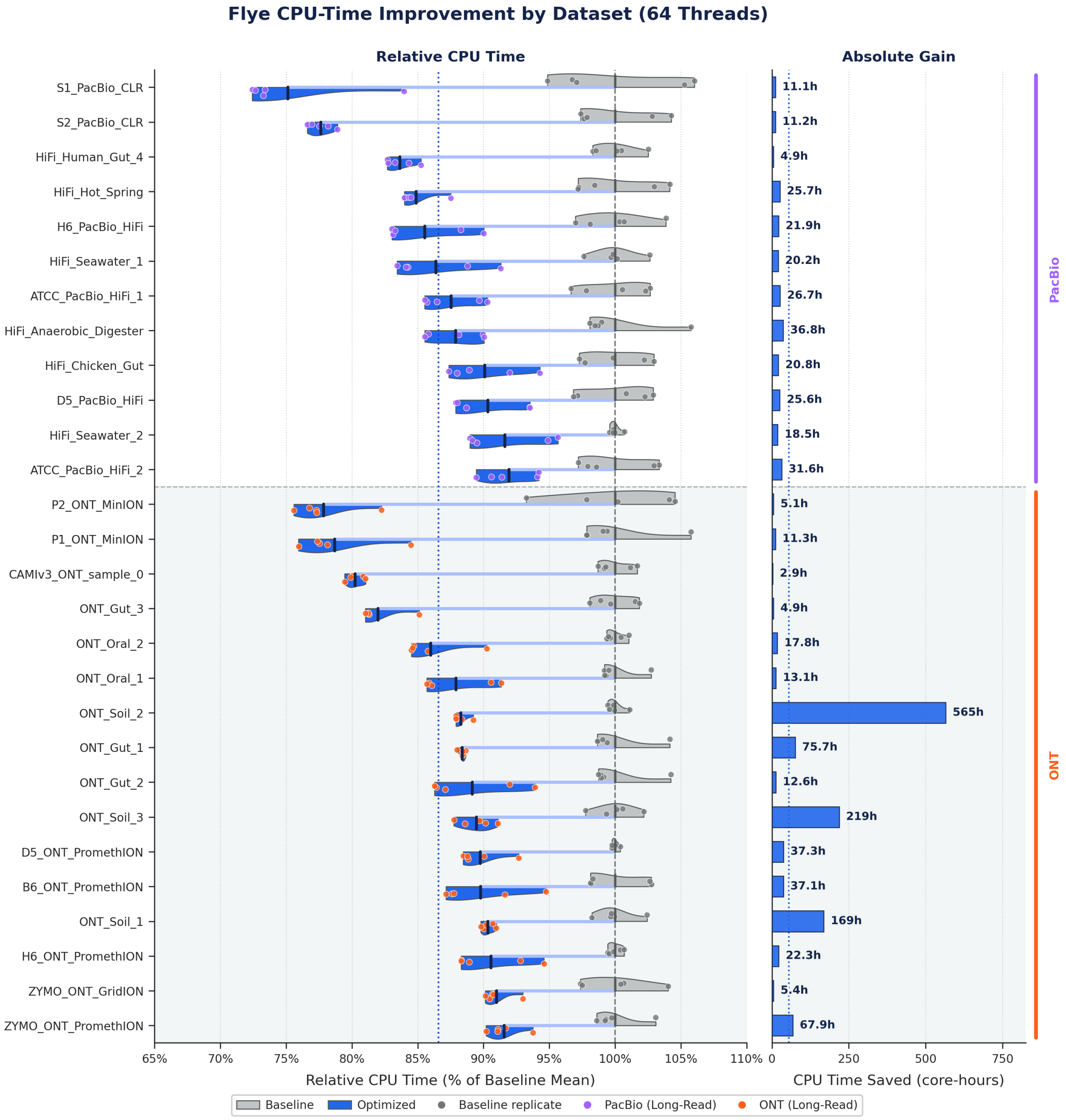


Figure S8: **Per-dataset 64-thread CPU-time improvement and core-hours saved for Flye.** **Left**, Relative CPU time (% of dataset Baseline mean) across all $n = 28$ long-read metagenome assemblies stratified by sequencing platform (`PacBio`, `ONT`) and ordered within each platform by relative CPU time (5 replicates per variant; vertical ticks denote variant means; blue dotted line indicates the overall mean of 86.6%). **Right**, Mean CPU core-hours saved per assembly (blue dotted line indicates the across-dataset mean of 54.3 core-hours; total savings of 1,521 core-hours across one pass of all 28 metagenomes, up to 565 core-hours on `ONT_Soil_2`).

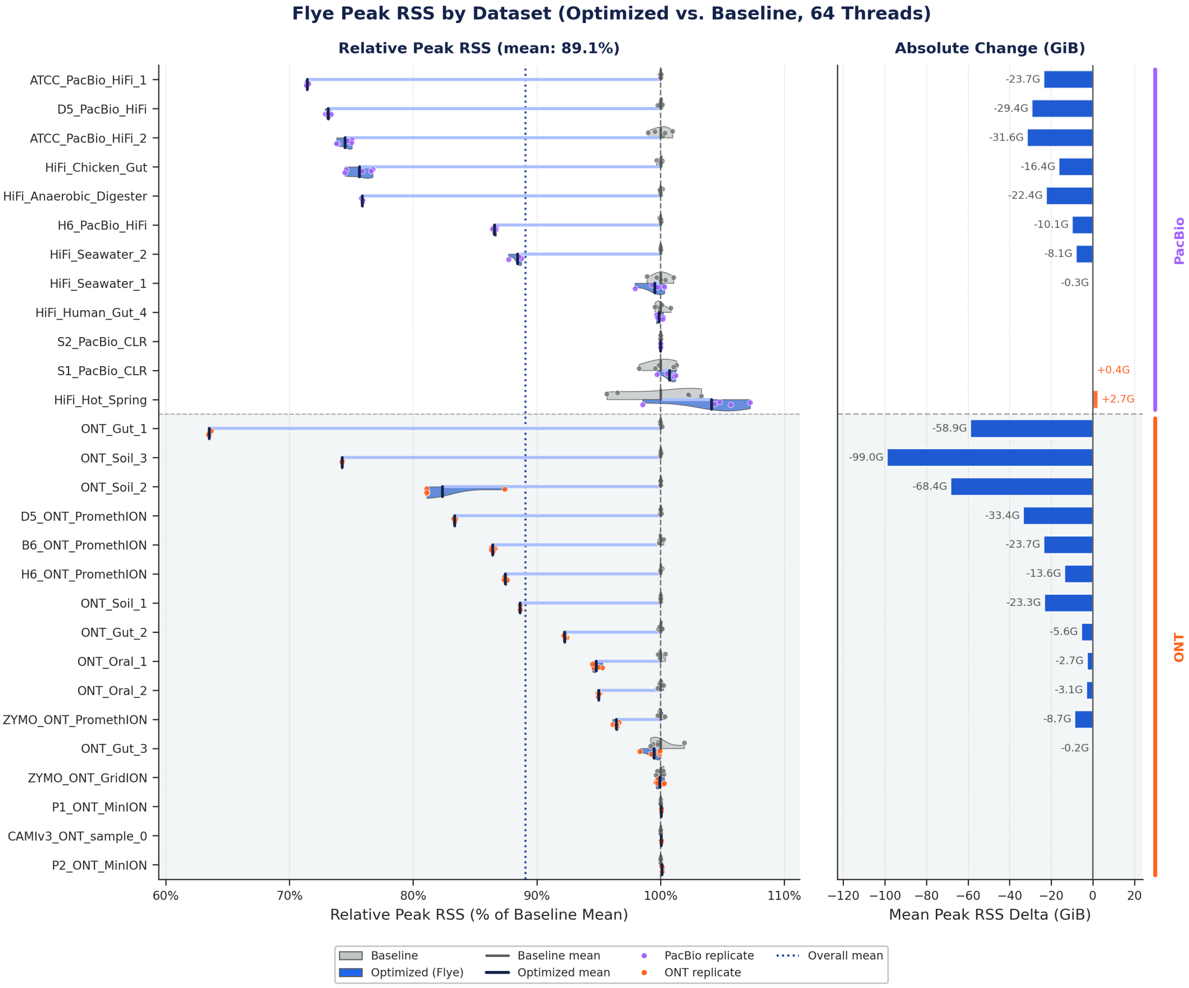


Figure S9: **Per-dataset relative and absolute peak RSS for optimized metaFlye versus baseline (64 threads).** **Left:** Split half-violin plots of replicate-level peak RSS normalized to each dataset's baseline mean across all $n = 28$ metagenomic datasets (12 PacBio, 16 ONT; 5 replicates per variant). The dotted blue vertical line marks the overall arithmetic mean (89.1% of baseline). **Right:** Mean absolute peak RSS change (optimized − baseline, in GiB), with reductions in blue and increases in orange. Optimized metaFlye achieved lower peak RSS on 23 of 28 datasets with reductions up to −36.5% (−58.9 GiB) on `ONT_Gut_1` and −99.0 GiB (−25.7%) on `ONT_Soil_3`, and increases of at most +2.7 GiB (+4.1%) on `HiFi_Hot_Spring`.

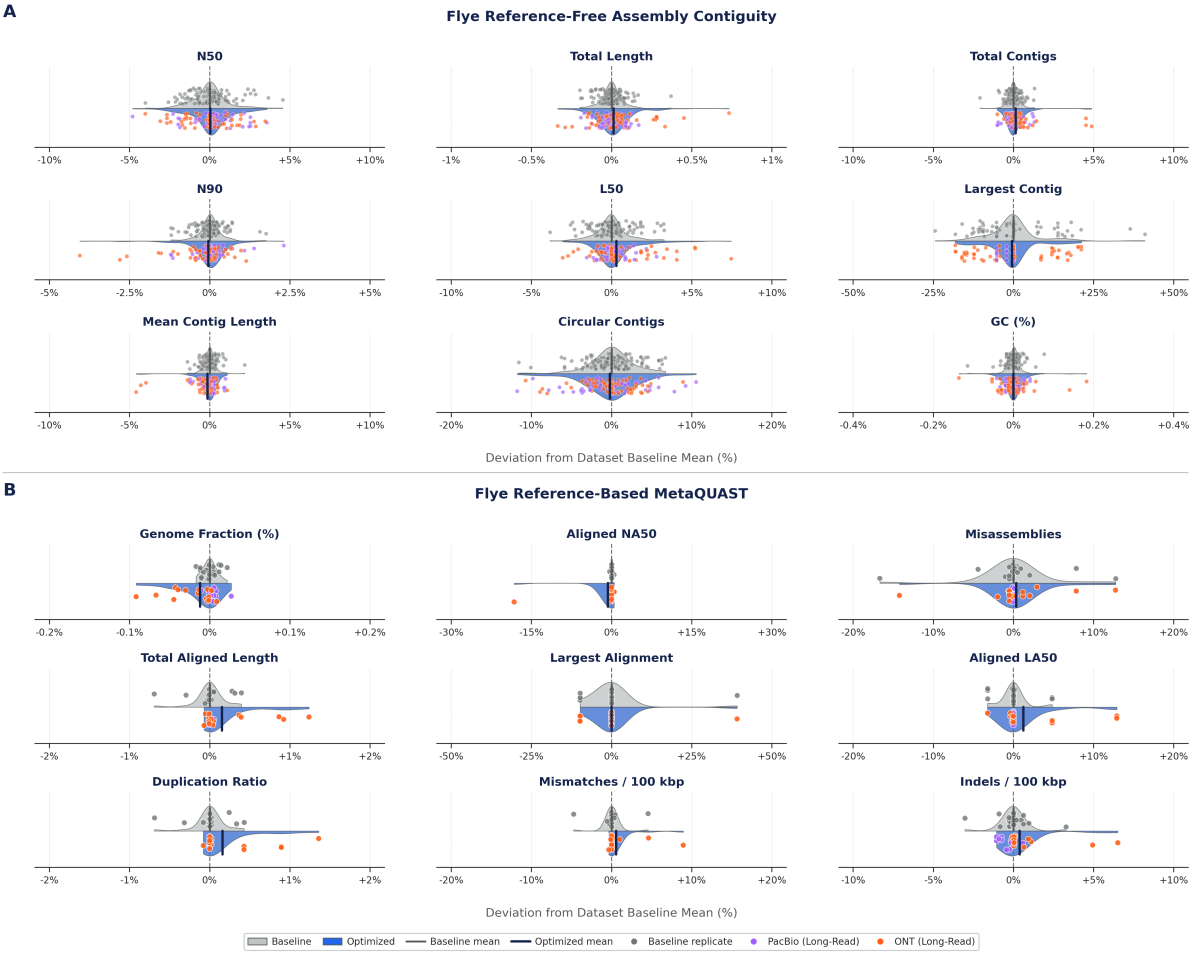


Figure S10: **Comprehensive reference-free contiguity and reference-based MetaQUAST equivalence for optimized Flye.** **A**, Percent deviation from each dataset's Baseline mean across all nine reference-free assembly contiguity and composition metrics (`N50`, `Total Length`, `Total Contigs`, `N90`, `L50`, `Largest Contig`, `Mean Contig Length`, `Circular Contigs`, and `GC (%)`) evaluated across all $n = 28$ long-read metagenomes (5 replicates per variant; 280 assemblies per metric). **B**, Percent deviation from each dataset's Baseline mean across all nine reference-based MetaQUAST metrics (`Genome Fraction (%)`, `Aligned NA50`, `Misassemblies`, `Total Aligned Length`, `Largest Alignment`, `Aligned LA50`, `Duplication Ratio`, `Mismatches / 100 kbp`, and `Indels / 100 kbp`) evaluated across the $n = 5$ mock and simulated communities (5 replicates per variant; 50 assemblies per metric). Split violins show Baseline (upper grey) and Optimized (lower blue) distributions with vertical mean ticks and individual replicate points.

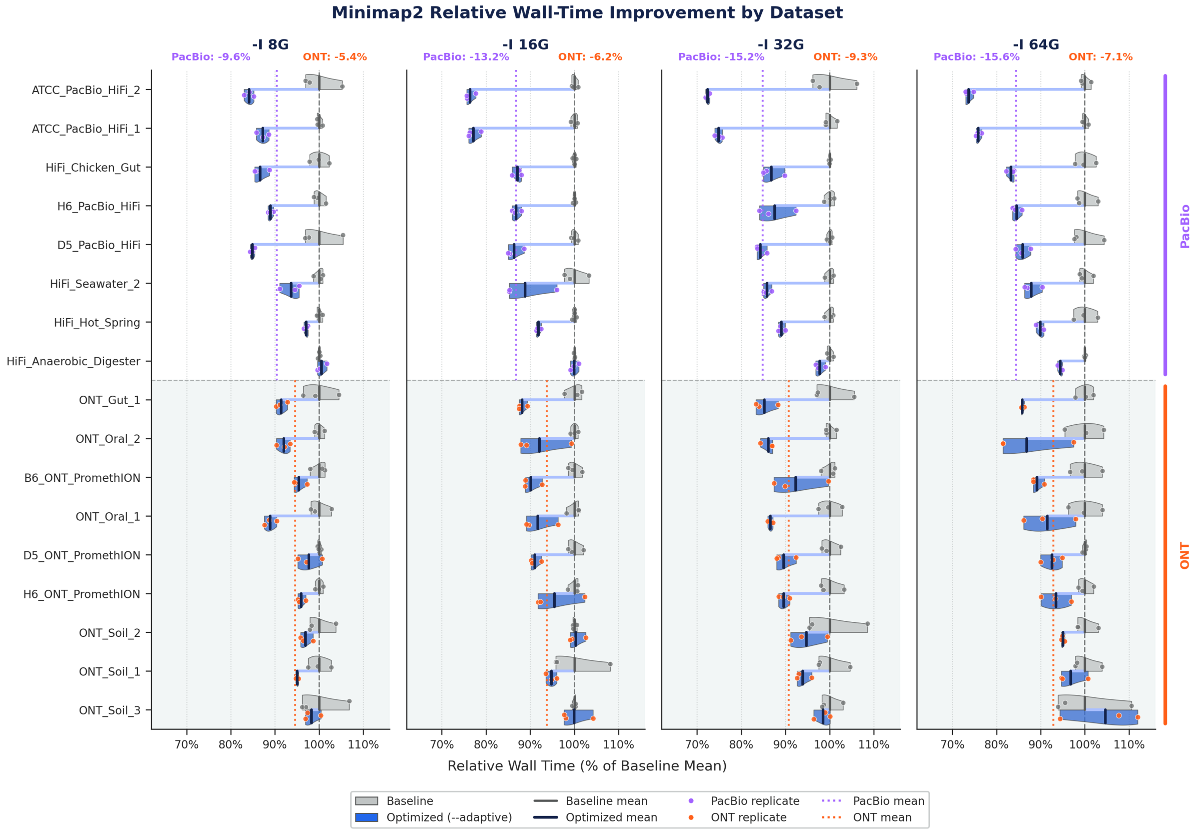


Figure S11: **Per-dataset minimap2 wall-clock runtime with adaptive mode.** Wall-clock runtime of `--adaptive` relative to each dataset's baseline mean (100%, dashed vertical line) across four index split sizes (`-I 8G`, `16G`, `32G`, and `64G`) for 8 PacBio HiFi (`map-hifi`) and 9 ONT R10.4.1 (`lr:hq`) held-out datasets. Split violins show baseline (grey) and `--adaptive` (blue) replicate distributions ($n = 3$ each; points colored by platform), vertical black bars mark dataset means, and dotted vertical lines and column headers report platform means across datasets ($-9.6\%$ to $-15.6\%$ for PacBio HiFi; $-5.4\%$ to $-9.3\%$ for ONT R10.4.1). Datasets are grouped by platform and ordered by relative runtime.

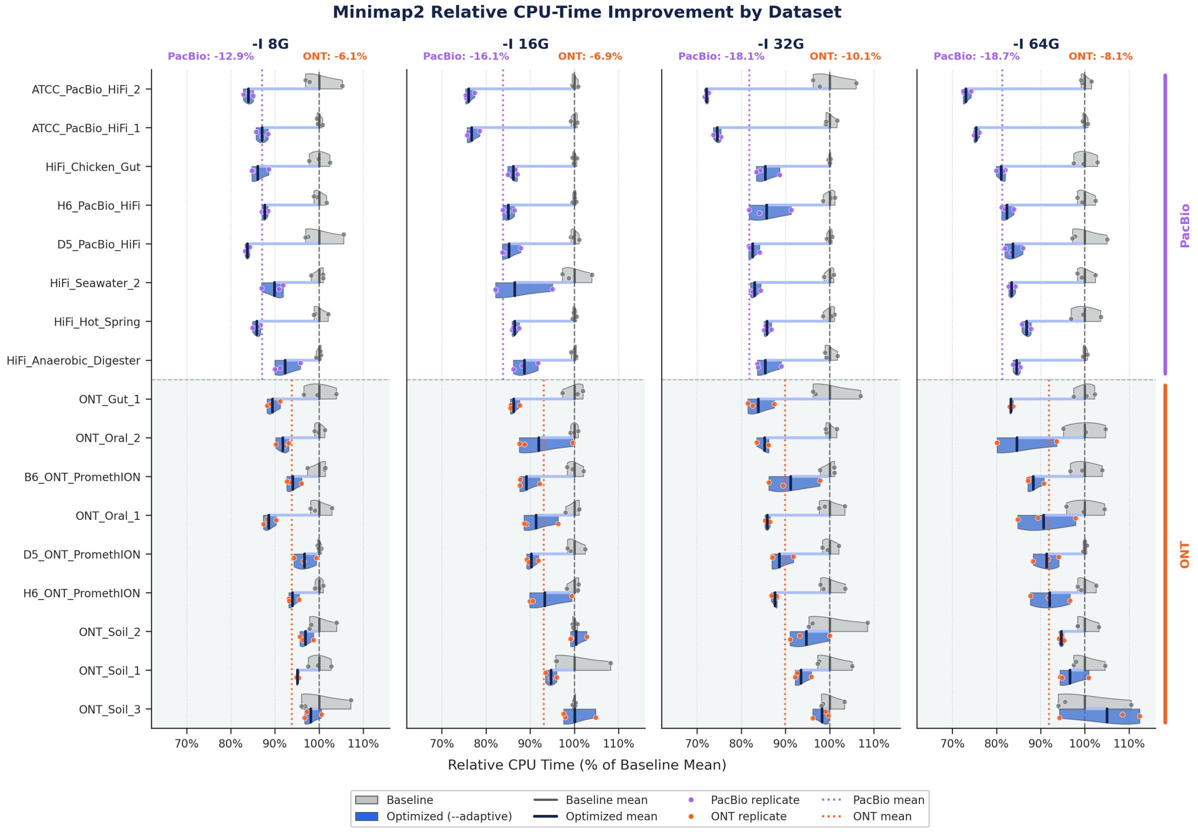


Figure S12: **Per-dataset minimap2 CPU time with adaptive mode.** Total CPU time (user plus system) of `--adaptive` relative to each dataset's baseline mean (100%, dashed vertical line) across four index split sizes (`-I 8G`, `16G`, `32G`, and `64G`) for 8 PacBio HiFi (`map-hifi`) and 9 ONT R10.4.1 (`lr:hq`) held-out datasets. Split violins show baseline (grey) and `--adaptive` (blue) replicate distributions ($n = 3$ each; points colored by platform), vertical black bars mark dataset means, and dotted vertical lines and column headers report platform means across datasets (−12.9%, −16.1%, −18.1%, and −18.7% for PacBio HiFi; −6.1%, −6.9%, −10.1%, and −8.1% for ONT R10.4.1). Datasets are displayed in the same order as Fig. S11.

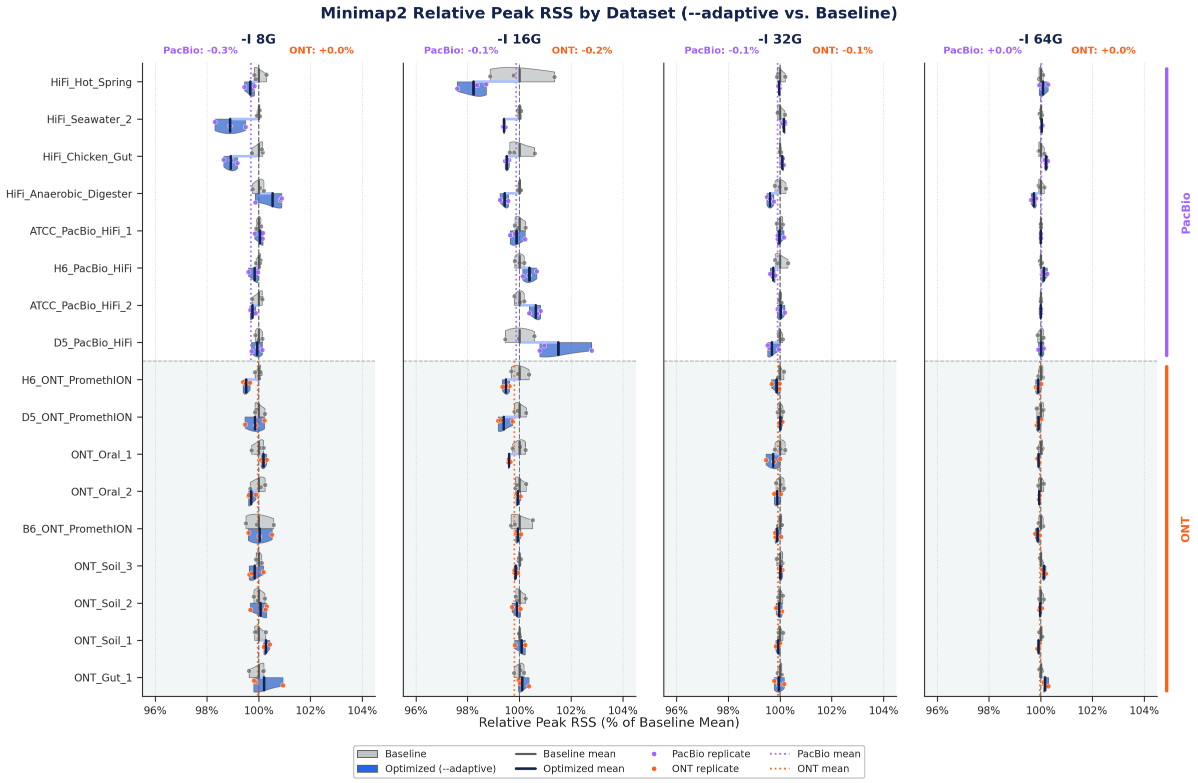


Figure S13: **Per-dataset relative peak RSS for adaptive minimap2 versus baseline across index split sizes.** Split half-violin plots show replicate-level peak RSS normalized to each dataset's baseline mean across $n = 17$ held-out datasets (8 PacBio HiFi under `map-hifi`, 9 ONT under `lr:hq`) evaluated at four index split sizes (`-I 8G`, `16G`, `32G`, and `64G`). Dotted vertical lines and panel headers indicate arithmetic platform means. Peak memory usage was effectively unchanged across all eight preset $\times$ split-size configurations.

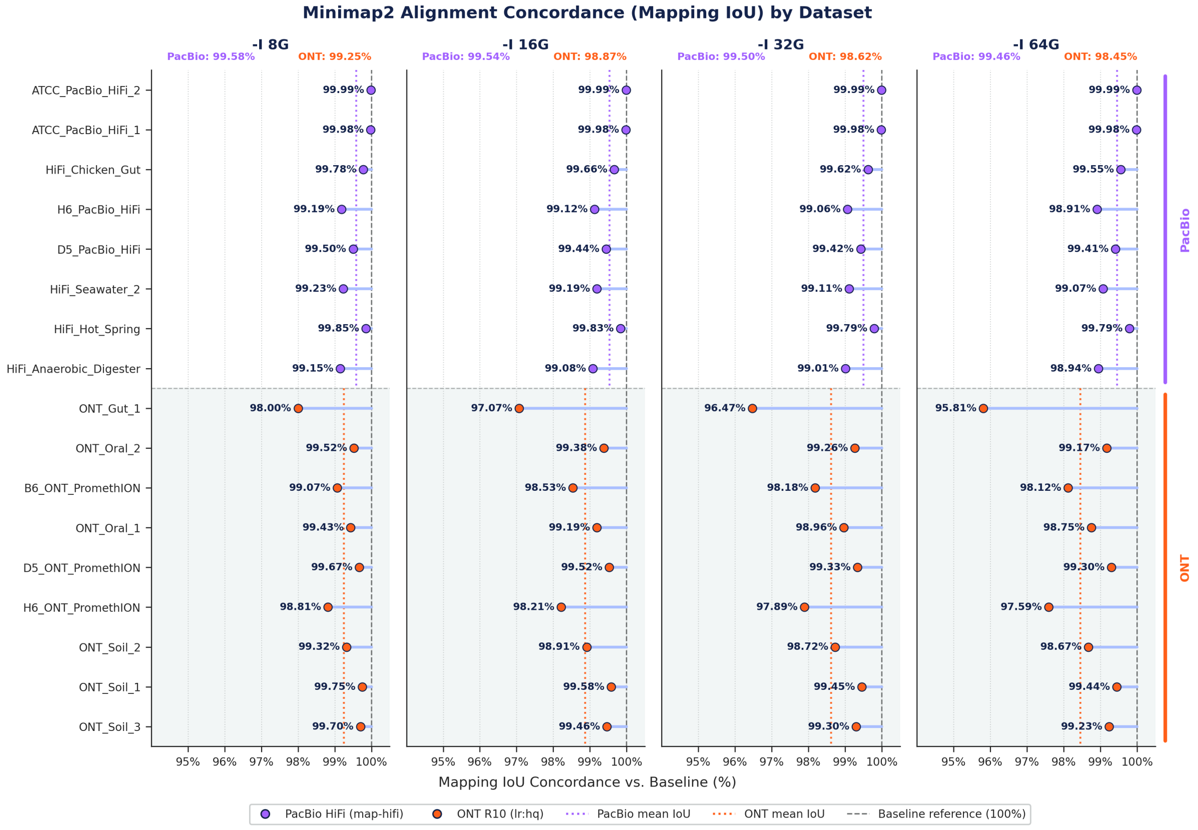



Figure S14: **Per-dataset minimap2 alignment concordance with adaptive mode.** Mapping IoU concordance relative to baseline replicate 1—defined as the percentage of confident baseline primary alignments (MAPQ $\geq 10$) matching the same reference sequence with reference-interval IoU $\geq 0.10$—across four index split sizes (`-I 8G`, `16G`, `32G`, and `64G`) for 8 PacBio HiFi (`map-hifi`, purple) and 9 ONT R10.4.1 (`lr:hq`, orange) held-out datasets. Dashed vertical lines mark the 100% baseline reference, and dotted vertical lines and column headers report platform means across datasets (99.58% to 99.46% for PacBio HiFi; 99.25% to 98.45% for ONT R10.4.1). Datasets are displayed in the same order as Fig. S11.

### S3 Supplementary Tables

Table S1: Paired dataset-level runtime and memory statistics for output-invariant (`Invariant` vs. baseline across $n = 36$ short-read and long-read datasets per sensitivity mode) and fully optimized DIAMOND (`+Antidiag` vs. baseline across $n = 27$ held-out long-read datasets per sensitivity mode, excluding `ZYMO_ONT_GridION`), and Flye (optimized vs. baseline across all $n = 28$ datasets). Values report geometric mean percentage change with 95% confidence intervals from paired log-$t$ tests, exact two-sided paired Wilcoxon signed-rank $p$-values, and Benjamini–Hochberg FDR-adjusted $q$-values within each metric family.

| **Tool / Mode** | **Metric** | $n$ | **Geom.** $\Delta$ | **95% CI** | **Wilcoxon** $p$ | **BH** $q$ |
| --- | --- | --- | --- | --- | --- | --- |
| *DIAMOND (`Invariant` vs. baseline; all 36 datasets incl. Illumina)* | | | | | | |
| `--fast` | Wall time | 36 | −48.07% | [−51.06%, −44.91%] | $2.91 \times 10^{-11}$ | $2.91 \times 10^{-11}$ |
| `default` | Wall time | 36 | −35.47% | [−39.35%, −31.35%] | $2.91 \times 10^{-11}$ | $2.91 \times 10^{-11}$ |
| `--mid-sensitive` | Wall time | 36 | −18.70% | [−21.30%, −16.03%] | $2.91 \times 10^{-11}$ | $2.91 \times 10^{-11}$ |
| `--fast` | CPU time | 36 | −15.63% | [−18.34%, −12.82%] | $2.91 \times 10^{-11}$ | $4.37 \times 10^{-11}$ |
| `default` | CPU time | 36 | −11.18% | [−13.50%, −8.79%] | $5.82 \times 10^{-11}$ | $5.82 \times 10^{-11}$ |
| `--mid-sensitive` | CPU time | 36 | −6.33% | [−7.46%, −5.19%] | $2.91 \times 10^{-11}$ | $4.37 \times 10^{-11}$ |
| `--fast` | Peak RSS | 36 | +29.34% | [+23.01%, +36.00%] | $2.91 \times 10^{-11}$ | $2.91 \times 10^{-11}$ |
| `default` | Peak RSS | 36 | +29.31% | [+22.86%, +36.11%] | $2.91 \times 10^{-11}$ | $2.91 \times 10^{-11}$ |
| `--mid-sensitive` | Peak RSS | 36 | +29.29% | [+22.79%, +36.12%] | $2.91 \times 10^{-11}$ | $2.91 \times 10^{-11}$ |
| *DIAMOND (`+Antidiag` vs. baseline)* | | | | | | |
| `--fast` | Wall time | 27 | −62.83% | [−64.03%, −61.59%] | $1.49 \times 10^{-8}$ | $1.49 \times 10^{-8}$ |
| `default` | Wall time | 27 | −49.91% | [−52.68%, −46.98%] | $1.49 \times 10^{-8}$ | $1.49 \times 10^{-8}$ |
| `--mid-sensitive` | Wall time | 27 | −27.58% | [−30.43%, −24.61%] | $1.49 \times 10^{-8}$ | $1.49 \times 10^{-8}$ |
| `--fast` | CPU time | 27 | −49.25% | [−52.28%, −46.02%] | $1.49 \times 10^{-8}$ | $1.49 \times 10^{-8}$ |
| `default` | CPU time | 27 | −39.66% | [−43.88%, −35.12%] | $1.49 \times 10^{-8}$ | $1.49 \times 10^{-8}$ |
| `--mid-sensitive` | CPU time | 27 | −22.23% | [−25.58%, −18.73%] | $1.49 \times 10^{-8}$ | $1.49 \times 10^{-8}$ |
| `--fast` | Peak RSS | 27 | +36.86% | [+30.84%, +43.17%] | $1.49 \times 10^{-8}$ | $1.49 \times 10^{-8}$ |
| `default` | Peak RSS | 27 | +37.22% | [+31.22%, +43.50%] | $1.49 \times 10^{-8}$ | $1.49 \times 10^{-8}$ |
| `--mid-sensitive` | Peak RSS | 27 | +35.99% | [+29.92%, +42.36%] | $1.49 \times 10^{-8}$ | $1.49 \times 10^{-8}$ |
| *Flye (optimized vs. baseline)* | | | | | | |
| All presets | Wall time | 28 | −11.35% | [−13.05%, −9.61%] | $7.45 \times 10^{-9}$ | $1.12 \times 10^{-8}$ |
| All presets | CPU time | 28 | −13.58% | [−15.47%, −11.64%] | $7.45 \times 10^{-9}$ | $1.12 \times 10^{-8}$ |
| All presets | Peak RSS | 28 | −11.68% | [−16.17%, −6.94%] | $1.77 \times 10^{-5}$ | $1.77 \times 10^{-5}$ |

Table S2: Paired dataset-level runtime and memory statistics for minimap2 adaptive mode (`--adaptive`) vs. baseline on $n = 17$ held-out metagenomic datasets stratified by preset (`map-hifi`, $n = 8$; `lr:hq`, $n = 9$) and index split size (`-I`). Benjamini–Hochberg FDR adjustment ($q$) is applied across the 8 preset × split-size groups within each metric.

| **Preset** | `-I` | **Metric** | **Geom.** $\Delta$ | **95% CI** | **Wilcoxon** $p$ | **BH** $q$ |
|---|---|---|---|---|---|---|
| `map-hifi` ($n = 8$) | 8G | Wall time | −9.77% | [−14.57%, −4.69%] | 0.0156 | 0.0156 |
| `map-hifi` ($n = 8$) | 16G | Wall time | −13.49% | [−19.62%, −6.89%] | 0.0078 | 0.0125 |
| `map-hifi` ($n = 8$) | 32G | Wall time | −15.50% | [−22.01%, −8.43%] | 0.0078 | 0.0125 |
| `map-hifi` ($n = 8$) | 64G | Wall time | −15.81% | [−21.47%, −9.74%] | 0.0078 | 0.0125 |
| `lr:hq` ($n = 9$) | 8G | Wall time | −5.43% | [−7.86%, −2.94%] | 0.0039 | 0.0125 |
| `lr:hq` ($n = 9$) | 16G | Wall time | −6.33% | [−9.51%, −3.03%] | 0.0117 | 0.0134 |
| `lr:hq` ($n = 9$) | 32G | Wall time | −9.35% | [−12.70%, −5.88%] | 0.0039 | 0.0125 |
| `lr:hq` ($n = 9$) | 64G | Wall time | −7.29% | [−11.49%, −2.89%] | 0.0117 | 0.0134 |
| `map-hifi` ($n = 8$) | 8G | CPU time | −12.94% | [−15.30%, −10.51%] | 0.0078 | 0.0104 |
| `map-hifi` ($n = 8$) | 16G | CPU time | −16.24% | [−20.20%, −12.08%] | 0.0078 | 0.0104 |
| `map-hifi` ($n = 8$) | 32G | CPU time | −18.30% | [−22.85%, −13.48%] | 0.0078 | 0.0104 |
| `map-hifi` ($n = 8$) | 64G | CPU time | −18.80% | [−22.73%, −14.67%] | 0.0078 | 0.0104 |
| `lr:hq` ($n = 9$) | 8G | CPU time | −6.19% | [−8.73%, −3.58%] | 0.0039 | 0.0104 |
| `lr:hq` ($n = 9$) | 16G | CPU time | −7.05% | [−10.59%, −3.37%] | 0.0195 | 0.0195 |
| `lr:hq` ($n = 9$) | 32G | CPU time | −10.21% | [−13.85%, −6.43%] | 0.0039 | 0.0104 |
| `lr:hq` ($n = 9$) | 64G | CPU time | −8.34% | [−13.16%, −3.25%] | 0.0117 | 0.0134 |
| `map-hifi` ($n = 8$) | 8G | Peak RSS | −0.30% | [−0.76%, +0.17%] | 0.1484 | 0.3958 |
| `map-hifi` ($n = 8$) | 16G | Peak RSS | −0.13% | [−0.95%, +0.70%] | 0.7422 | 0.8482 |
| `map-hifi` ($n = 8$) | 32G | Peak RSS | −0.09% | [−0.26%, +0.07%] | 0.3828 | 0.6125 |
| `map-hifi` ($n = 8$) | 64G | Peak RSS | +0.02% | [−0.09%, +0.14%] | 0.3125 | 0.6125 |
| `lr:hq` ($n = 9$) | 8G | Peak RSS | −0.03% | [−0.23%, +0.17%] | 0.9102 | 0.9102 |
| `lr:hq` ($n = 9$) | 16G | Peak RSS | −0.19% | [−0.39%, +0.01%] | 0.0977 | 0.3906 |
| `lr:hq` ($n = 9$) | 32G | Peak RSS | −0.08% | [−0.15%, −0.02%] | 0.0195 | 0.1562 |
| `lr:hq` ($n = 9$) | 64G | Peak RSS | −0.03% | [−0.11%, +0.05%] | 0.4961 | 0.6615 |

Table S3: Paired dataset-level assembly quality equivalence for Flye across reference-free QUAST ($n = 28$ datasets with QUAST comparison summaries) and reference-based MetaQUAST ($n = 5$ simulated and mock communities). The TOST margin ($\max(|\mathrm{CI}_{90,\mathrm{low}}|, |\mathrm{CI}_{90,\mathrm{high}}|)$) gives the smallest symmetric equivalence margin ($\pm\delta$) within which equivalence can be claimed (i.e., non-equivalence rejected) at $\alpha = 0.05$.

| **Suite** | **Metric** | $n$ | **Mean Rel. Diff** | **90% CI** | **TOST (**$\leq$**)** | **Wilcoxon** $p$ | **BH** $q$ |
|---|---|---|---|---|---|---|---|
| QUAST | Total length | 28 | +0.013% | [−0.008%, +0.033%] | ±0.033% | 0.374 | 0.822 |
| QUAST | Mean contig length | 28 | −0.096% | [−0.237%, +0.046%] | ±0.237% | 0.779 | 0.822 |

Continued on next page

Table S3: Paired dataset-level assembly quality equivalence for Flye across reference-free QUAST ($n = 28$ datasets with QUAST comparison summaries) and reference-based MetaQUAST ($n = 5$ simulated and mock communities). The TOST margin ($\max(|\text{CI}_{90,\text{low}}|, |\text{CI}_{90,\text{high}}|)$) gives the smallest symmetric equivalence margin ($\pm\delta$) within which equivalence can be claimed (i.e., non-equivalence rejected) at $\alpha = 0.05$. (Continued)

| **Suite** | **Metric** | $n$ | **Mean Rel. Diff** | **90% CI** | **TOST ($\leq$)** | **Wilcoxon** $p$ | **BH** $q$ |
|---|---|---|---|---|---|---|---|
| QUAST | Total contigs | 28 | +0.111% | [−0.038%, +0.260%] | ±0.260% | 0.412 | 0.822 |
| QUAST | N50 | 28 | +0.020% | [−0.234%, +0.274%] | ±0.274% | 0.822 | 0.822 |
| QUAST | L50 | 28 | +0.332% | [−0.000%, +0.665%] | ±0.665% | 0.059 | 0.356 |
| QUAST | Largest contig | 28 | −0.436% | [−1.797%, +0.924%] | ±1.797% | 0.601 | 0.822 |
| MetaQUAST | Largest alignment | 5 | +0.000% | [−0.000%, +0.000%] | ±0.000% | 0.500 | 0.938 |
| MetaQUAST | Genome fraction (%) | 5 | −0.012% | [−0.035%, +0.011%] | ±0.035% | 0.625 | 0.938 |
| MetaQUAST | Total aligned length | 5 | +0.153% | [−0.169%, +0.475%] | ±0.475% | 0.125 | 0.938 |
| MetaQUAST | Duplication ratio | 5 | +0.160% | [−0.181%, +0.502%] | ±0.502% | 1.000 | 1.000 |
| MetaQUAST | Misassemblies | 5 | +0.368% | [−0.244%, +0.980%] | ±0.980% | 0.375 | 0.938 |
| MetaQUAST | Indels / 100 kbp | 5 | +0.385% | [−0.971%, +1.741%] | ±1.741% | 0.313 | 0.938 |
| MetaQUAST | Mismatches / 100 kbp | 5 | +0.578% | [−0.624%, +1.780%] | ±1.780% | 0.625 | 0.938 |
| MetaQUAST | Aligned NA50 | 5 | −0.695% | [−2.268%, +0.878%] | ±2.268% | 1.000 | 1.000 |
| MetaQUAST | Aligned LA50 | 5 | +1.248% | [−1.526%, +4.023%] | ±4.023% | 1.000 | 1.000 |

### S4 Code Availability

Table S4: Summary of Algorithmic Optimizations, Pull Requests, and Commits. LoC = Lines of Code.

| Package | Pull Request | Commit | LoC | Description |
|---|---|---|---|---|
| Minimap2 | #1371 | `9bbf994` | +69 / -3 | Adaptive pruning |
| DIAMOND | #995 | `5fd44a4` | +27 / -7 | Fix Negative SIMD Profile Indexing and `Hsp::is_identity()` Exceptions |
| | #996 | `9510bf6` | +352 / -66 | Buffered 1 MiB Decompression, Vectorized `std::memchr` Record Scan, and Stream Reuse |
| | #997 | `22d7685` | +82 / -21 | Software Sequence Prefetching and Thread-Local Hash-Join Buffer Reuse |
| | #998 | `1634bdd` | +208 / -12 | Exact Fixed-Point SEG Masking, Batched Block Joining, and Zero-Allocation Tabular Output |
| | Committed directly | `61bbbe4` | +238 / -17 | Parallel reading of FASTQ files |
| | #1000 | `15afc71` | +53 / -4 | Optimize DP inner-loop in `banded_3frame_swipe` via loop partitioning and cell update encapsulation |
| | #1002 | `51ee3ac` | +103 / -57 | Decouple per-frame SIMD accumulators and add `--swipe-xdrop` in banded 3-frame SWIPE |
| | #1009 | `a4650ba` | +572 / -1 | Add adaptive anti-diagonal AVX2 kernel and work-cost router for wide-band 3frame SWIPE |
| Flye | #809 | `77f2297` | +98 / -84 | Reuse matrix capacity, fuse DP loops, and use thread-local buffers |
| | #810 | `271a36e` | +31 / -14 | Use O(1) SWAR bit-reversal in `Kmer::reverseComplement` |
| | #811 | `83fee59` | +16 / -3 | Deduplicate canonical k-mer conversion and hash lookups in `getSeqOverlaps` |
| | #812 | `b8209a7` | +156 / -80 | Add zero-copy `BFContainer` slicing, split DP chaining loops, and reuse Edlib buffers |
| | #813 | `ae22f44` | +47 / -5 | Parallelize flat k-mer counter scan with 64-bit word loads |
| | #814 | `a500ace` | +68 / -21 | Replace per-read `unordered_map` and sort with epoch flat table and `nth_element` |
| | #815 | `4f0c5a6` | +22 / -11 | Use Copy-on-Write `ref_fasta`, hoist `.upper()`, and vectorize CIGAR match counting |
| | #816 | `b69ec31` | +28 / -21 | Accelerate `shift_gaps` using `bytearray.find` and early no-gap exit |

### S5 Supplementary Methods

#### S5.1 Extended Dataset and Database Descriptions

##### S5.1.1 Read Datasets

Table S5: Summary of sequencing read datasets used for algorithm optimization and benchmarking.

| Dataset Codename | Sequencing Technology | Description | Size (GB on Disk) | Reference | Accession ID(s) | |
|---|---|---|---|---|---|---|
| | | | | | **BioProject** | **Run ID** |
| `ONT_Oral_1` | ONT R10 | Human saliva metagenome with host-DNA depletion | 21.0 | [1] | PRJDB18431 | DRR582205 |
| `ONT_Oral_2` | | | 29.0 | | | DRR582179 |
| `ONT_Soil_1` | | Deep terrestrial soil metagenome | 95.0 | [2] | PRJEB58634 | ERR11523665 |
| `ONT_Soil_2` | | | 146.9 | | | ERR12040030 |
| `ONT_Soil_3` | | | 151.1 | | | ERR11718635 |
| `ONT_Gut_1` | | Fecal microbiome from a global longitudinal cohort | 69.0 | [3] | PRJNA1139951 | SRR29980972 |
| `ONT_Gut_2` | | | 27.0 | | | SRR29980959 |
| `ONT_Gut_3` | | | 8.4 | | | SRR29980980 |
| `H6_ONT_PromethION` | | | 35.2 | | | SRR29980964 |
| `B6_ONT_PromethION` | | | 51.9 | | | SRR29981008 |
| `D5_ONT_PromethION` | | | 46.6 | | | SRR29980996 |
| `H6_PacBio_HiFi` | PacBio HiFi | Human fecal microbiome from a longitudinal early-life cohort | 39.0 | [3] | PRJNA1139951 | SRR29981059 |
| `D5_PacBio_HiFi` | | | 60.2 | | | SRR29980926 |
| `HiFi_Hot_Spring` | | Thermophilic chemosynthetic microbial mat/sediment from a Japanese hot spring | 21.0 | [4] | PRJDB11609 | DRR290133 |
| `HiFi_Anaerobic_Digester` | | Industrial anaerobic digester bioreactor sludge metagenome | 29.0 | [5] | PRJEB39861 | ERR10905741 |
| `HiFi_Chicken_Gut` | | Chicken gastrointestinal microbiome | 15.0 | [6] | PRJNA748109 | SRR19683891 |
| `HiFi_Human_Gut_4` | | Clinical human fecal microbiome | 6.0 | [7] | PRJNA754443 | SRR15489018 |

Continued on next page

Table S5: Summary of sequencing read datasets used for algorithm optimization and benchmarking. (Continued)

| **Dataset Codename** | **Sequencing Technology** | **Description** | **Size (GB on Disk)** | **Reference** | **Accession ID(s)** | |
|---|---|---|---|---|---|---|
| | | | | | **BioProject** | **Run ID** |
| `HiFi_Seawater_1` | PacBio HiFi | Arctic marine surface water bacterioplankton from the Fram Strait | 5.6 | [8] | PRJEB41592 | ERR4920901 |
| `HiFi_Seawater_2` | | North Sea spring phytoplankton bloom bacterioplankton | 8.3 | [9] | PRJEB52999 | ERR9769281 |
| `ATCC_PacBio_HiFi_1` | | Circular consensus sequencing of the ATCC MSA-1003 Mock Microbial Community | 31.1 | N/A | PRJNA546278 | SRR9202034 |
| `ATCC_PacBio_HiFi_2` | | PacBio HiFi Sequencing of mock metagenomic community | 44.9 | [10] | PRJNA627939 | SRR11606871 |
| `ATCC20_PacBio_CLR` | PacBio CLR | Mock metagenomic community ATCC MSA-1003 | 119.2 | [10] | PRJNA627939 | SRR12371719 |
| `S1_PacBio_CLR` | | Healthy adult human fecal microbiome | 2.0 | [11] | PRJNA841170 | SRR19505636 |
| `S2_PacBio_CLR` | | | 2.6 | | | SRR19505632 |
| `P1_ONT_MinION` | ONT R9 | Clinical human stool microbiome | 11.2 | [11] | PRJNA508395 | SRR8427258 |
| `P2_ONT_MinION` | | | 6.1 | | | SRR8427257 |
| `ZYMO_ONT_GridION` | | ZymoBIOMICS Mock Community (`D6310`; 8 bacterial and 2 yeast strains) | 17.1 | [12] | PRJEB29504 | ERR3152366 |
| `ZYMO_ONT_PromethION` | | | 160.2 | | | ERR3152367 |
| `CAMIv3_ONT_sample_0` | | Synthetic mouse gut microbiome with strain-level ground truth | 4.7 | [13] | N/A | N/A |

Continued on next page

Table S5: Summary of sequencing read datasets used for algorithm optimization and benchmarking. (Continued)

| Dataset Codename | Sequencing Technology | Description | Size (GB on Disk) | Reference | Accession ID(s) | |
|---|---|---|---|---|---|---|
| | | | | | **BioProject** | **Run ID** |
| `HMP_Gut_1` | Illumina | Healthy adult human stool microbiome (*Human Microbiome Project*) | 1.9 | [14] | PRJNA48479 | SRR041654 |
| `HMP_Gut_2` | | | 1.8 | | | SRR041658 |
| `HMP_Nares_1` | | Healthy adult human anterior nares (nasal) microbiome (*Human Microbiome Project*) | 1.2 | | | SRR1179040 |
| `HMP_Nares_2` | | | 1.2 | | | SRR1179029 |
| `Tara_Oceans_1` | | Pelagic marine surface and deep chlorophyll maximum microbial/viral fractions (*Tara* Oceans) | 3.8 | [15] | PRJEB1787 | ERR598970 |
| `Tara_Oceans_2` | | | 6.5 | | | ERR599174 |
| `Tara_Oceans_3` | | | 7.0 | | | ERR598991 |
| `Tara_Oceans_4` | | | 11.0 | | | ERR599132 |

##### S5.1.2 Databases

Reference databases used for alignment benchmarks are summarized in Table S6.

Table S6: Summary of Reference Databases Used Across Evaluated Algorithms

| Algorithm | Reference Database | Release / Version | Source & Details |
|---|---|---|---|
| Minimap2 | RefSeq | 2022 snapshot | Sourced from Marić et al. [16] |
| DIAMOND | UniRef50 | 2026_03 | UniProt Reference Clusters (50% sequence identity threshold) |

#### S5.2 Output-Invariant Optimization Multi-Agent Prompts

This section provides the specific multi-agent prompts used to discover the optimizations described in this manuscript, minus any text that needs to be redacted for confidentiality reasons (e.g., filepaths, compute resources, etc.).

With all of these multi-agent prompts, we executed the prompt using the `/teamwork` multi-agent orchestration framework within Google Antigravity. While the use of this feature worked exceptionally well in our hands, it may be token prohibitive for those with limited quotas. We did not perform ablations to determine whether this feature was truly necessary, and look forward to the community demonstrating optimization approaches in a more token-efficient manner. We anticipate future frontier LLMs will be able to perform these optimizations with significantly less steering, including in single-agent frameworks. In addition, individuals may want to explore other multi-agent frameworks, such as `/swarm` in Google Antigravity.

Additionally, while these multi-agent prompts were used to generate the invariant optimizations described in this manuscript, we would likely modify these slightly with the benefit of hindsight.

##### S5.2.1 Flye

```
You are the Lead Performance & Correctness Orchestrator for optimizing the Flye
genome assembler in `[FLYE_REPO_DIR]`.

### Objective
Significantly reduce the wall-clock runtime (`elapsed_time`) and keep peak
memory (`peak_memory`) within or below baseline for `[FLYE_REPO_DIR]`, while
ensuring that the modified Flye produces **statistically indistinguishable (or
superior) assemblies** compared to baseline `[FLYE_REPO_DIR]`.

### HARD CONSTRAINT: Evaluation Budget (MAX 5 CALLS)
- You may invoke `[BENCHMARK_LAUNCHER]` **AT MOST 5 TIMES TOTAL** across this
  entire task (i.e., evaluating **at most 5 modified Flye programs**).
- Maintain an explicit counter (`LAUNCH_COUNT = 0/5` -> `5/5`). Never launch a
  6th experiment.
- **Never waste a `[BENCHMARK_LAUNCHER]` slot on unverified code**: Every
  candidate program MUST first pass local compilation and a local smoke run on
  the toy dataset (`flye/tests/data/ecoli_500kb_reads.fastq.gz`) before you
  spend one of your 5 `[BENCHMARK_LAUNCHER]` calls.

### Critical Context on Flye Non-Determinism & Equivalence
Flye is **not** bitwise deterministic across runs---even at `-t 1`---due to:
1. **Pointer-Address Hashing**: `repeat_graph.h/cpp`, `haplotype_resolver.cpp`,
   `repeat_resolver.cpp`, `contig_extender.cpp`, `disjoint_set.h`, and
   `consensus_generator.h` iterate over `std::unordered_set` /
   `std::unordered_map` keyed by raw heap pointers (`GraphEdge*`, `GraphNode*`,
   `SetPoint1d*`, `const OverlapRange*`). Any heap layout change alters pointer
   addresses and hash iteration order.
2. **Shared `rand()` State**: `alignment.cpp:31`, `chimera.cpp:81`, and
   `overlap.cpp:610` draw from the global C `rand()` state during read sampling.
3. **Multi-Threaded Dynamic Work Claiming**: In `extender.cpp`
   (`Extender::assembleDisjointigs`), worker threads concurrently read and
   populate `_innerReads` (`cuckoohash_map`) under `indexMutex`.

**Therefore, Equivalence MUST be enforced via Two Criteria**:
1. **Strict Function-Level Algorithmic Invariance**: Optimizations must NOT
   alter alignment scoring formulas, k-mer selection rules, coverage/divergence
   thresholds, or graph simplification heuristics. Every optimization must
   compute the exact same mathematical function faster.
2. **Statistical Equivalence via `[BENCHMARK_LAUNCHER]`**: Across replicates
   (`--num_replicates`), the modified Flye program's `mean +/- std` for
   `quality_score`, `n50`, `nga50`, `genome_fraction`, `num_misassemblies`,
   `mismatches_per_100kbp`, `indels_per_100kbp`, `num_contigs`, and
   `total_length` must match (within natural baseline replicate variance) or
   improve upon baseline `[FLYE_REPO_DIR]`, while significantly reducing
   `elapsed_time`.

### Key Build & Evaluation Context
- **Build Flag Opportunity**: In `[EVAL_HARNESS_DIR]/launcher.py` (lines
  186--202), the evaluation target is packaged with unoptimized default flags
  because the environment's strict release mode enables verbose abort traps and
  `-fno-exceptions`, triggering `SIGILL` (`ud2`) traps in Flye. Safely enabling
  `-O2`/`-O3` optimization flags in the build configuration (while neutralizing
  abort traps or fixing the triggering UB) is a prime zero-heuristic-change
  speedup candidate.
- **Checkpoint Hashing**: `get_code_hash()` in `[EVAL_HARNESS_DIR]/main.py`
  (lines 819--838) only hashes `src/sequence/overlap.cpp`. Update
  `get_code_hash()` to hash ALL modified files in `[FLYE_REPO_DIR]` (including
  build configuration files) so evaluation checkpoints never collide between
  your <= 5 candidate programs.

---

### Multi-Agent Debate & Optimization Workflow
Use `invoke_subagent` and `send_message` to coordinate **three specialized
subagents**:
```

```
#### Phase 1: Parallel Audit & Proposal Generation (`invoke_subagent`)
Launch 3 research subagents in parallel:
1. **Subagent A --- `Sequence, Overlap & Build Optimizer`**:
   - Audit build configuration and `src/sequence/` (`overlap.cpp`,
     `vertex_index.cpp`, `kmer.h`, `alignment.cpp`, `edlib.cpp`,
     `consensus_generator.cpp`).
   - Propose 3--5 high-impact runtime optimizations (e.g., safe `-O2`/`-O3`/SIMD
     flags, thread-local scratch buffers in overlap/alignment, eliminating
     hot-loop heap allocations in `vertex_index` and `overlap`, improving cache
     locality).
2. **Subagent B --- `Graph, Polishing & Concurrency Optimizer`**:
   - Audit `src/common/parallel.h`, `src/assemble/`, `src/repeat_graph/`,
     `src/contigger/`, `src/polishing/`, and `flye/`.
   - Propose 3--5 high-impact runtime optimizations (e.g., reducing
     mutex/atomic contention, eliminating redundant allocations/string copies in
     `bubble_processor.cpp` / `general_polisher.cpp` / `homo_polisher.cpp`,
     optimizing FASTA/SAM I/O).
3. **Subagent C --- `Algorithmic Invariance & Equivalence Auditor (Red Team)`**:
   - Act as a strict reviewer. Guard against optimizations that alter
     algorithmic behavior, consume extra `rand()` calls before
     `chimera.cpp`/`overlap.cpp` sampling, introduce thread-safety bugs, or
     trigger `SIGILL` traps.

#### Phase 2: Multi-Agent Debate & Designing the <= 5 Candidates (`send_message`)
1. Send all proposals from Subagents A and B to **Subagent C** via
   `send_message` for rigorous critique on **Exactness**, **Toolchain/Thread
   Safety**, and **Memory**.
2. Have Subagents A, B, and C debate and converge on **at most 5
   distinct/cumulative Candidate Programs (Candidate 1 through Candidate 5)** to
   evaluate via `[BENCHMARK_LAUNCHER]`. For example:
   - **Candidate 1**: Safe compiler/build optimization (`-O2`/`-O3` + UB/trap
     fixes in build config & `src/`).
   - **Candidate 2**: Candidate 1 + Sequence/Overlap hot-loop & thread-local
     buffer optimizations (`overlap.cpp`, `vertex_index.cpp`, `alignment.cpp`).
   - **Candidate 3**: Candidate 2 + Polishing & Consensus hot-loop
     memory/allocation optimizations (`bubble_processor.cpp`,
     `general_polisher.cpp`, `homo_polisher.cpp`).
   - **Candidate 4**: Candidate 3 + Concurrency/lock-contention & I/O
     optimizations (`parallel.h`, `extender.cpp`, `repeat_graph/`,
     `sam_parser.py`).
   - **Candidate 5**: Reserved for a final tuned synthesis or fallback
     refinement based on the results of Candidates 1--4.

#### Phase 3: Local Pre-Screening (0 `[BENCHMARK_LAUNCHER]` Calls)
Before launching ANY candidate on the cluster:
1. Update `get_code_hash()` in `[EVAL_HARNESS_DIR]/main.py` so the candidate has
   a unique checkpoint hash.
2. Build and run local tests to verify zero crashes or `SIGILL` traps:
   `[BUILD_TOOL] build [FLYE_TARGET] [EVAL_HARNESS_TARGET]`
   `[BUILD_TOOL] test [FLYE_TEST_TARGET] [EVAL_HARNESS_TEST_TARGET]`

#### Phase 4: Executing the <= 5 `[BENCHMARK_LAUNCHER]` Evaluations
1. Launch each locally-verified candidate program using `[BENCHMARK_LAUNCHER]`
   (logging `[Launch k/5]` where k <= 5):
   `[BENCHMARK_LAUNCHER] launch [EVAL_HARNESS_DIR]/launcher.py \
     --resource_alloc=[REDACTED_COMPUTE_GROUP]`
   *(Note: You may launch Candidates 1--4 in sequence or in parallel once each
   is packaged, keeping the total number of `[BENCHMARK_LAUNCHER]` calls
   strictly <= 5.)*
2. Retrieve the metrics JSON files from `[REDACTED_STORAGE_PATH]/flye_evals/`
   (`metrics_<EXP_ID>_<WORK_ID>.json` and
   `checkpoints/<EXP_ID>/<WORK_ID>_<hash>/flye_resources.json`).
3. Present a final comparison table across Baseline and the <= 5 Evaluated
   Candidates reporting `mean +/- std` for:
   - `elapsed_time` (seconds & % speedup)
   - `peak_memory` (KB & % diff)
   - `quality_score`, `n50`, `nga50`, `genome_fraction`, `num_misassemblies`,
     `mismatches_per_100kbp`, `indels_per_100kbp`, `num_contigs`, and
     `total_length`, and leave the workspace at the best-performing candidate.
```

*Note: While the initial discovery prompt specifies an internal build-wrapper flag configuration, all final benchmarks reported in the main text were evaluated under standard upstream release build flags (-O3) with only the upstreamed source-code PRs applied.*

##### S5.2.2 DIAMOND blastx

````
You are the Lead Performance & Correctness Orchestrator for optimizing the
DIAMOND sequence aligner in `[DIAMOND_REPO_DIR]`.

### Objective
Significantly reduce wall-clock runtime (`elapsed_time_sec`) and CPU time
(`cpu_time_sec`) while keeping peak memory (`peak_memory_kb`) within or below
baseline for `[DIAMOND_REPO_DIR]`, and ensuring that the modified DIAMOND binary
**maintains homolog alignment sensitivity and coordinate fidelity** compared to
baseline `[DIAMOND_REPO_DIR]` and ultra-sensitive ground truth.

### HARD CONSTRAINT: Evaluation Budget (MAX 5 CALLS)
- You may invoke `[BENCHMARK_LAUNCHER]` **AT MOST 5 TIMES TOTAL** across this
  entire task (i.e., evaluating **at most 5 modified DIAMOND programs** on the
  benchmark cluster).
- Maintain an explicit counter (`LAUNCH_COUNT = 0/5` -> `5/5`). Never launch a
  6th experiment.
- **Never waste a `[BENCHMARK_LAUNCHER]` slot on unverified code**: Every
  candidate program MUST first pass local compilation (`[BUILD_TOOL] build -c
  opt [DIAMOND_BINARY_TARGET]`) and a local smoke/parity run on the built-in
  test suite (`python3 [DIAMOND_EVAL_SCRIPT]` or a local `diamond blastx`
  sanity check) before consuming one of your 5 `[BENCHMARK_LAUNCHER]` slots.

---

### 1. Codebase & Evaluation Architecture
- **Target Package**: `[WORKSPACE_ROOT]/[DIAMOND_REPO_DIR]/`
  - Build target: `[DIAMOND_BINARY_TARGET]`
  - Key subsystems:
    - **Build & SIMD Dispatch**: build configuration, `src/util/simd.h`,
      `src/util/simd.cpp`, `src/util/simd/dispatch.h`,
      `src/util/simd/vector.h`, `src/util/simd/transpose.h`
    - **Compressed I/O & Sequence Loading**: `src/util/io/decompressor.h`,
      `src/util/io/zlib_bridge.cpp`, `src/util/io/zstd_bridge.cpp`,
      `src/util/io/compressed_stream.cpp`, `src/data/queries.cpp`,
      `src/data/reference.cpp`
    - **Low-Complexity Masking & Seed Filtering**:
      `src/lib/blast/blast_seg.cpp`, `src/masking/masking.cpp`,
      `src/masking/tantan.cpp`, `src/search/seed_complexity.cpp`,
      `src/search/setup.cpp`
    - **Seed Indexing, Stage 0/1/2 Search & Hash Join**:
      `src/search/stage0.cpp`, `src/search/stage1.h`, `src/search/stage2.h`,
      `src/search/hamming/finger_print.h`, `src/search/hit_buffer.cpp`,
      `src/search/sse_dist.h`, `src/util/algo/hash_join.cpp`,
      `src/util/algo/hash_join.h`, `src/run/double_indexed.cpp`
    - **Ungapped Extension & Diagonal Scanning**: `src/dp/ungapped_align.cpp`,
      `src/dp/ungapped_simd.cpp`, `src/dp/scan_diags.cpp`,
      `src/dp/score_vector_int8.h`, `src/dp/score_vector_int16.h`,
      `src/dp/score_profile.cpp`
    - **Chaining, Frame-Shift Banded 3-Frame SWIPE & Target Range Culling**:
      `src/chaining/greedy_align.cpp`, `src/align/extend.cpp`,
      `src/align/legacy/query_mapper.h`, `src/align/legacy/query_mapper.cpp`,
      `src/align/legacy/banded_swipe_pipeline.cpp`,
      `src/dp/swipe/banded_3frame_swipe.cpp`, `src/dp/swipe/banded_matrix.h`,
      `src/dp/swipe/target_iterator.h`, `src/util/hsp/target_culling.h`,
      `src/util/geo/interval_partition.h`
- **Cluster Evaluation Harness**: `[WORKSPACE_ROOT]/[EVAL_HARNESS_DIR]/`
  - Launcher: `[BENCHMARK_LAUNCHER]` (packages `[EVAL_HARNESS_TARGET]` with
    data dependency `[DIAMOND_BINARY_TARGET]` onto a cluster node pinned to AMD
    EPYC Milan with 32 CPUs, 64 GiB RAM, and 45 GiB tmpfs `/tmp`).
  - Evaluator (`main_speed.py`):
    - Reference DB:
      `[REDACTED_STORAGE_PATH]/diamond_bench/uniref50_viridae.dmnd`
    - Query dataset:
      `[REDACTED_STORAGE_PATH]/diamond_bench/ZYMO_ATCC20_combined_1gb.fastq.gz`
    - Precomputed baseline binary:
      `[REDACTED_STORAGE_PATH]/diamond_bench/diamond_baseline`
    - Precomputed `--ultra-sensitive` ground truth:
````

```
      `[REDACTED_STORAGE_PATH]/diamond_bench/ZYMO_ATCC20_combined_1gb_ultrasensitive.tsv`
    - Exact benchmark command executed on the same node for both
      `diamond_baseline` and candidate `diamond`:
        diamond blastx -d local_db -q local_query \
          --outfmt 6 qseqid sseqid pident length mismatch gapopen \
          qstart qend sstart send evalue bitscore \
          --masking seg --range-culling -F 15 --top 10 -p 32

---

### 2. Hard Correctness, Homolog Sensitivity & Memory Gates
Every candidate evaluated by `main_speed.py` MUST satisfy all 4 hard gates:
1. **Homolog Alignment Recall Invariance (`alignment_recall >= 0.995`)**:
   - Measured against the `--ultra-sensitive` ground truth
     (`ZYMO_ATCC20_combined_1gb_ultrasensitive.tsv`), normalized against the
     paired `diamond_baseline` recall on the same host (`cand_recall /
     base_recall >= 0.995`), including remote (`pident < 40%`) and divergent
     (`pident < 50%`) homologs.
2. **Query Coordinate Overlap Fidelity (`mean_query_iou >= 0.90`, target
   `>= 0.99`)**:
   - Mean 1D interval Intersection-over-Union of `[min(qstart, qend),
     max(qstart, qend)]` on recovered `(qseqid, sseqid)` pairs must be
     `>= 0.90` (and `>= 0.99` for pure algorithmic/systems optimizations).
3. **SIMD & Bit-Width Safety**:
   - No 8-bit/16-bit lane saturation bugs, out-of-bounds vector loads past
     sequence buffers (respect `Sequence` padding invariants), or uninitialized
     tail lanes.
4. **Thread Safety & Peak Memory (`peak_memory_kb <= baseline`)**:
   - Must be 100% race-free under `-p 32` (and `-p 128`) worker threads. Any
     reused scratch buffers MUST be `thread_local` (never unprotected `static`
     globals shared across threads) and bounded so RSS does not exceed baseline.

---

### 3. Multi-Agent Architecture (`invoke_subagent` & `send_message`)
You must orchestrate **3 specialized research subagents** in parallel and run a
structured **Multi-Agent Proposal & Red-Team Debate** before building and
launching candidates:

1. **Subagent A --- `Masking, Seed Indexing & Build/SIMD Optimizer`**:
   - Audits build configuration, `src/util/simd/dispatch.h`,
     `src/lib/blast/blast_seg.cpp`, `src/masking/masking.cpp`,
     `src/masking/tantan.cpp`, `src/search/setup.cpp`,
     `src/search/seed_complexity.cpp`, `src/search/stage0.cpp`,
     `src/search/stage2.h`, `src/search/hamming/finger_print.h`,
     `src/search/hit_buffer.cpp`, `src/search/sse_dist.h`, and
     `src/util/algo/hash_join.h`.
   - Investigates compiler/SIMD architecture flags (`-O3`, `-mavx2`, `-mfma`,
     `-msse4.1`, `-mssse3`, `-mpopcnt`, `-DARCH_ID=2` on AMD EPYC Milan), O(1)
     sliding-window SEG entropy lookup tables and zero-allocation `SSequence`
     windows in `blast_seg.cpp`, bitmask duplicate tracking in
     `seed_complexity.cpp`, and `thread_local` scratch buffers + software
     prefetching in `hash_join.h` and seed search.
2. **Subagent B --- `Ungapped/Gapped DP, Chaining, Culling & I/O Optimizer`**:
   - Audits `src/util/io/decompressor.h`, `src/util/io/zlib_bridge.cpp`,
     `src/util/io/zstd_bridge.cpp`, `src/dp/ungapped_align.cpp`,
     `src/dp/ungapped_simd.cpp`, `src/dp/scan_diags.cpp`,
     `src/chaining/greedy_align.cpp`, `src/align/extend.cpp`,
     `src/align/legacy/query_mapper.h`, `src/align/legacy/query_mapper.cpp`,
     `src/align/legacy/banded_swipe_pipeline.cpp`,
     `src/dp/swipe/banded_3frame_swipe.cpp`, `src/dp/swipe/banded_matrix.h`,
     `src/dp/swipe/target_iterator.h`, `src/util/hsp/target_culling.h`, and
     `src/util/geo/interval_partition.h`.
   - Traces the exact hot path triggered by `--masking seg --range-culling -F
     15 --top 10 -p 32` (specifically noting that `-F 15` activates frame-shift
     mode via `Align::legacy::Pipeline`, `QueryMapper`, `greedy_align`,
     `Banded3FrameSwipe`, and `RangeCulling`), as well as general
     `blastp`/`blastx` DP paths (`scan_diags.cpp`, `banded_matrix.h`).
   - Proposes concrete C++ optimizations across compressed stream I/O (`memchr`
     buffered line reading), `xdrop_ungapped` pointer walks, `QueryMapper`
     redundant extension elimination, `DiagGraph::prune` list-to-vector
     replacement, `IntervalPartition` `std::map`-to-sorted-`std::vector`
     replacement, zero-copy `TargetIterator`, and `thread_local`
```

```
     `Banded3FrameSwipeTracebackMatrix` buffers + branchless 3-frame DP loop
     peeling.
3. **Subagent C --- `Homolog Sensitivity & Algorithmic Invariance Auditor (Red
   Team)`**:
   - Audits `main_speed.py`, `[BENCHMARK_LAUNCHER]`, and any existing
     uncommitted/evolved diffs in `[DIAMOND_REPO_DIR]` (comparing against
     `[EVAL_HARNESS_DIR]/baseline_*.cpp` and VCS status/diff to detect any
     pre-existing recall-degrading heuristics).
   - Traces the exact call graph of `diamond blastx ... --masking seg
     --range-culling -F 15 --top 10 -p 32`.
   - Critiques every proposal from Subagents A and B against the 4 Hard Gates
     (Recall `>= 99.5%`, IoU `>= 98%`, SIMD safety, Thread/Memory safety) via
     `send_message`, rejecting or fixing any change that risks sensitivity
     loss, floating-point boundary drift, stale TLS state, or memory
     corruption.

---

### 4. Execution Protocol (4 Phases)

#### Phase 1: Workspace Audit & Parallel Subagent Dispatch
1. Inspect `[DIAMOND_REPO_DIR]` and `[EVAL_HARNESS_DIR]` (`main_speed.py`,
   `[BENCHMARK_LAUNCHER]`) to understand the current workspace state and
   evaluation harness.
2. Spawn **Subagent A**, **Subagent B**, and **Subagent C** concurrently via
   `invoke_subagent`.
3. Collect their Phase 1 audit reports and verify whether any uncommitted
   changes in the workspace violate recall invariance (revert any heuristic
   that drops `alignment_recall < 0.995`).

#### Phase 2: Multi-Agent Red-Team Debate & Candidate Stack Design
1. Forward all concrete proposals from Subagent A (`A1--A5`) and Subagent B
   (`B1--B5`) to **Subagent C (Red Team)** via `send_message` for adversarial
   review.
2. Have Subagents A and B address every Red-Team finding (e.g., recomputing the
   20-bin SEG entropy sum from `lut[comp[i]]` rather than incremental float
   addition/subtraction to prevent IEEE-754 drift at `locut=1.8`/`hicut=2.1`;
   explicitly zeroing `table_buf` in `table_join`; verifying whether
   `mapper.query_cb` is read by `greedy_align`; ensuring `Sequence` padding
   before SIMD loads).
3. Organize the Red-Team-approved optimizations into **5 progressive,
   cumulative candidates (`Candidate 1` subset of `Candidate 2` subset of
   `Candidate 3` subset of `Candidate 4` subset of `Candidate 5`)** so that
   each cluster evaluation isolates the marginal speedup and recall impact of a
   clean logical layer:
   - **Candidate 1 (`LAUNCH_COUNT = 1/5`)**: Build & 256-bit
     AVX2/FMA/SSE4.1/POPCNT SIMD dispatch unlock (build config, `dispatch.h`,
     `benchmark.cpp`).
   - **Candidate 2 (`LAUNCH_COUNT = 2/5`)**: Candidate 1 + Front-End
     Decompression I/O (`decompressor.h`, `zlib_bridge.cpp`,
     `zstd_bridge.cpp`), O(1) LUT + stack-allocated SEG masking
     (`blast_seg.cpp`), and bitmask seed complexity (`seed_complexity.cpp`).
   - **Candidate 3 (`LAUNCH_COUNT = 3/5`)**: Candidate 2 + Seed Search & Hash
     Join (`thread_local` radix/table buffers and software prefetching in
     `hash_join.h`, `finger_print.h`, `stage2.h`) + bounded pointer walk in
     `xdrop_ungapped` (`ungapped_align.cpp`).
   - **Candidate 4 (`LAUNCH_COUNT = 4/5`)**: Candidate 3 + Frame-Shift
     Alignment & Culling Pipeline (`QueryMapper` target lookup/dedup/1-hit sort
     bypass in `query_mapper.cpp` & `banded_swipe_pipeline.cpp`,
     `DiagGraph::prune` `thread_local` vector compaction in `greedy_align.cpp`,
     flat sorted `std::vector` `IntervalPartition` in `interval_partition.h`,
     zero-copy `TargetIterator` in `target_iterator.h`, and `thread_local`
     `Banded3FrameSwipeTracebackMatrix::score_` + branchless 3-frame DP peeling
     in `banded_3frame_swipe.cpp` & `banded_matrix.h`).
   - **Candidate 5 (`LAUNCH_COUNT = 5/5`)**: Candidate 4 + Hoisted
     `score_matrix` row pointers in `scan_diags` (`scan_diags.cpp`) and
     `ungapped_window` (`ungapped_align.cpp`).

#### Phase 3: Local Verification & Cluster Evaluation (`1/5` -> `5/5`)
For each Candidate k in {1, 2, 3, 4, 5}:
1. Apply the exact C++/build changes for Candidate k.
2. Run `[BUILD_TOOL] build -c opt [DIAMOND_BINARY_TARGET]` and verify zero
   compilation errors or warnings.
```

```
3. Run local verification (`python3 [DIAMOND_EVAL_SCRIPT]`) to confirm
   functional correctness and alignment parity before touching
   `[BENCHMARK_LAUNCHER]`.
4. Launch the cluster evaluation via:
     [BUILD_TOOL] run -c opt [EVAL_HARNESS_LAUNCHER_TARGET] -- \
       --resource_alloc=[REDACTED_COMPUTE_GROUP]
5. Record `elapsed_time_sec`, `cpu_time_sec`, `peak_memory_kb`,
   `alignment_recall`, and `mean_query_iou` for each candidate, reverting or
   refining any layer that violates the hard gates.

#### Phase 4: Final Summary & Maintainer Report
1. Present a final comparison table across Baseline and Candidates 1--5
   reporting runtime speedup, peak memory, and alignment parity metrics, and
   leave the workspace at the best-performing candidate.
```

*Note: While the above DIAMOND harness was prompted to monitor alignment recall ($\geq 0.995$) and query coordinate IoU ($\geq 0.90$) alongside internal build-flag parity, all candidate optimizations selected for upstream submission (Table S4, PRs #995–#998) were subsequently refined and verified to produce bitwise-identical outputs via whole-file SHA-256 matching under standard upstream build configurations.*

##### S5.2.3 Minimap2

```
You are the Lead Performance & Correctness Orchestrator for optimizing the
Minimap2 sequence aligner and mapper in `[MINIMAP2_REPO_DIR]`.

### Objective
Significantly reduce wall-clock runtime (`elapsed_time_sec`) and CPU time
(`cpu_time_sec`) while keeping peak memory (`peak_memory_kb`) within or below
baseline for `[MINIMAP2_REPO_DIR]`, and ensuring that the modified `minimap2`
binary **maintains 100% output invariance (bitwise / line-for-line identical
PAF and SAM outputs)** compared to baseline `[MINIMAP2_REPO_DIR]` across all
evaluation datasets and alignment presets.

Prioritize **small, simple, self-contained C/SIMD source changes** that can be
easily evaluated and confirmed by the upstream algorithm maintainer
(`lh3/minimap2`) and that translate directly to upstream `minimap2` without
modifying the build configuration or introducing `#ifdef` clutter.

### HARD CONSTRAINT: Evaluation Budget (MAX 5 CALLS)
- You may invoke `[BENCHMARK_LAUNCHER]` **AT MOST 5 TIMES TOTAL** across this
  entire task (i.e., evaluating **at most 5 modified `minimap2` candidate
  programs** on the benchmark cluster).
- Maintain an explicit counter (`LAUNCH_COUNT = 0/5` -> `5/5`). Never launch a
  6th experiment.
- **Never waste a `[BENCHMARK_LAUNCHER]` slot on unverified code**: Every
  candidate program MUST first pass local compilation (`[BUILD_TOOL] build -c
  opt [MINIMAP2_BINARY_TARGET]`), the local unit/integration test suite
  (`[BUILD_TOOL] test [MINIMAP2_TEST_TARGET]`), and a local bitwise
  output-invariance check (`diff -q`) against the unmodified baseline binary on
  `[MINIMAP2_TEST_DATA]` (`MT-human.fa` and `MT-orang.fa`) across presets (`-x
  map-ont`, `-x map-hifi`, `-x sr`, `-x asm5`, `-x splice`, both PAF and `-a
  --cs --MD` SAM) before consuming one of your 5 `[BENCHMARK_LAUNCHER]` slots.
- **Workspace Build Serialization**: Never run concurrent `[BUILD_TOOL]`
  commands in the same workspace.

---

### 1. Codebase & Evaluation Architecture
- **Target Package**: `[WORKSPACE_ROOT]/[MINIMAP2_REPO_DIR]/`
  - Build targets: `[MINIMAP2_BINARY_TARGET]` and `[MINIMAP2_LIB_TARGET]`
  - Test target: `[MINIMAP2_TEST_TARGET]`
  - Key subsystems:
    - **Compressed I/O, FASTA/FASTQ Streaming & Output Formatting**: `bseq.c`,
      `bseq.h`, `kseq.h`, `format.c`, `main.c`, `options.c`
    - **Minimizer Sketching, Low-Complexity Dusting & Index
      Construction/Lookup**: `sketch.c`, `sdust.c`, `sdust.h`, `index.c`,
      `splitidx.c`, `minimap.h`, `mmpriv.h`
    - **Seed Collection, Hit Gathering & Radix/Heap Sorting**: `seed.c`,
```

```
      `map.c`, `ksort.h`, `misc.c`, `kvec.h`, `khash.h`, `kalloc.c`, `kalloc.h`
    - **Collinear Anchor Chaining (DP & RMQ) & Hit Post-Processing**:
      `lchain.c`, `krmq.h`, `hit.c`, `pe.c`
    - **Seed Extension Orchestration & Banded SIMD DP**: `align.c`, `ksw2.h`,
      `ksw2_dispatch.c`, `ksw2_extz2_sse.c`, `ksw2_extd2_sse.c`,
      `ksw2_exts2_sse.c`, `ksw2_ll_sse.c`

- **Cluster Evaluation Harness**:
  - All performance evaluations MUST run on `[BENCHMARK_CLUSTER]` pinned to
    **AMD EPYC Milan** (16 CPUs, 64 GiB RAM, and 48 GiB RAM disk `tmp_ram_fs`
    mounted at `/tmp`).
  - **Paired Same-Host Execution on `tmp_ram_fs`**:
    - Before starting any benchmark timer, stage the reference FASTA and query
      FASTQ files from remote storage into local RAM disk (`/tmp/bench_data/`)
      and write outputs to `/tmp/bench_out/` so network I/O variance is
      completely excluded from `elapsed_time_sec`.
    - Run the unmodified `minimap2_baseline` binary and the candidate
      `minimap2` binary **back-to-back (interleaved across 3 trials) inside the
      same work unit on the same physical Milan machine** with `-t 16`.
  - **Smallest Starter Datasets (use smallest datasets first for fast
    turnaround)**:
    - **Dataset 1 (`HG002_chr21` --- 160 MB total, primary fast long-read
      benchmark)**:
      - Reference (22.6 MB):
        `[REDACTED_STORAGE_PATH]/metaflye/HG002_chr21_T2T_assembly.fasta.gz`
      - Reads (137.5 MB):
        `[REDACTED_STORAGE_PATH]/metaflye/HG002_chr21.fastq.gz`
    - **Dataset 2 (`CAMI2_toy_10k` --- 115 MB total, metagenomic mapping)**:
      - Reference (85.8 MB):
        `[REDACTED_STORAGE_PATH]/metaflye/cami_2_human_toy_sample_0_gsa.fasta.gz`
      - Reads (29.3 MB):
        `[REDACTED_STORAGE_PATH]/metaflye/val_sensitivity_10k.fastq.gz`
    - **Dataset 3 (`HG002_chr20` --- 255 MB total, secondary chromosome
      benchmark)**:
      - Reference (36.0 MB):
        `[REDACTED_STORAGE_PATH]/metaflye/HG002_chr20_T2T_assembly.fasta.gz`
      - Reads (219.0 MB):
        `[REDACTED_STORAGE_PATH]/metaflye/HG002_chr20.fastq.gz`
    - **Dataset 4 (`HG002_chr19_chr21_chr22_maternal` --- 454 MB total,
      optional scale confirmation)**:
      - Reference (40.0 MB):
        `[REDACTED_STORAGE_PATH]/flye/prepared/HG002_chr19_chr21_chr22_maternal_T2T.fasta.gz`
      - Reads (414.1 MB):
        `[REDACTED_STORAGE_PATH]/reads/prepared/HG002_chr19_chr21_chr22_maternal.fastq.gz`

---

### 2. Hard Correctness, Output Invariance & Memory Gates
Every candidate evaluated locally and on the cluster MUST satisfy all 4 hard
gates:
1. **100% Output Invariance (`output_sha256` match / `diff -q` exit code 0)**:
   - Every candidate MUST produce **bitwise-identical PAF and SAM output**
     (excluding the `@PG` header binary path in SAM) compared to the paired
     `minimap2_baseline` binary across all tested presets (`-x map-ont`, `-x
     map-hifi`, `-x lr:hq`, `-x sr`, `-x asm5`, `-x splice`, with `-a --cs
     --MD`).
   - Record count, record order, query/target coordinates, strand, `MAPQ`,
     CIGAR string, and all auxiliary tags (`NM`, `ms`, `AS`, `nn`, `tp`, `cm`,
     `s1`, `s2`, `de`, `rl`, `cs`, `MD`) must be 100% identical.
2. **Portability, Simplicity & Build Invariance**:
   - Do **NOT** modify the build configuration (keep `KSW_SSE2_ONLY` and build
     flags untouched), do **NOT** wrap code in `#ifdef` blocks, and do **NOT**
     introduce any external non-standard C/C++ dependencies.
   - All changes must be small, self-contained C99/SSE2 improvements that
     translate directly to upstream `lh3/minimap2`.
3. **SIMD, Aliasing & Buffer Boundary Safety**:
   - No signed/unsigned 8-bit/16-bit/32-bit lane saturation or sign-extension
     bugs, no out-of-bounds reads past 4-bit packed sequence words (`mi->S`) or
     DP score rows (`H[]`, `v8[]`), and no undefined behavior under `-O3`.
4. **Thread Safety & Peak Memory (`peak_memory_kb <= 1.01 * baseline`)**:
   - Must be 100% race-free under multi-threaded execution (`kt_for` and
     `kt_pipeline` at `-t 16`). All scratch allocations must use `minimap2`'s
     thread-local `kalloc` arena (`km`), keeping peak RSS within or below
```

```
     baseline.

---

### 3. Multi-Agent Architecture (`invoke_subagent` & `send_message`)
You must orchestrate **3 specialized subagents** in parallel and run a
structured **Multi-Agent Proposal & Red-Team Debate** before building and
launching candidates:

1. **Subagent A --- `Chaining, Seeding, Sketching & Sorting Optimizer`**:
   - Audits `lchain.c`, `krmq.h`, `ksort.h`, `sketch.c`, `seed.c`, `map.c`, and
     `hit.c`.
   - Investigates and proposes small, output-invariant optimizations across:
     - **Collinear DP & RMQ Chaining (`lchain.c`)**: Upper-bound score pruning
       in `mg_lchain_dp` (`comput_sc`) and `mg_lchain_rmq` (`comput_sc_simple`)
       to bypass expensive `mg_log2(dd + 1)` and floating-point gap/skip
       penalty evaluations whenever a candidate predecessor `j` cannot
       mathematically exceed the current best score `max_f` (and checking
       `width <= bw` before calling `mg_log2` in `mg_lchain_rmq`), as well as
       hoisting outer-loop anchor `a[i]` invariants out of the inner `j` loop.
     - **MSB Radix Sort (`ksort.h`)**: Tracking bitwise key differences (`diff
       |= v ^ key0`) during the bucket-counting pass of `KRADIX_SORT_INIT`
       (`radix_sort_128x` and `radix_sort_64`) to short-circuit identical-key
       ranges immediately, jump directly past all-equal upper byte passes (`s =
       56, 48, ...`), and skip lower recursive passes when remaining lower bits
       are all zero.
     - **Seed & Index Prefetching (`seed.c`, `map.c`)**: Software prefetching
       (`__builtin_prefetch`) of upcoming index hash table buckets (`mi->B`) in
       `mm_seed_collect_all` and seed position arrays (`m[i].cr`) in
       `collect_seed_hits` to hide LLC/DRAM latency.
     - **Minimizer Sketch Allocation (`sketch.c`)**: Pre-reserving minimizer
       vector capacity (`mm128_v *p`) based on sequence length and window size
       `w` in `mm_sketch` to avoid repeated geometric `krealloc` copies per
       read.

2. **Subagent B --- `DP Extension, Sequence Packing/Unpacking & I/O
   Optimizer`**:
   - Audits `align.c`, `ksw2.h`, `ksw2_extd2_sse.c`, `ksw2_extz2_sse.c`,
     `ksw2_exts2_sse.c`, `ksw2_ll_sse.c`, `index.c`, `bseq.c`, `kseq.h`, and
     `format.c`.
   - Investigates and proposes small, output-invariant optimizations across:
     - **Word-Level 4-Bit Sequence Unpacking & Packing (`index.c`)**: Unpacking
       8 bases at a time per `uint32_t` word from `mi->S` in `mm_idx_getseq`
       and `mm_idx_getseq_rev` instead of per-base `mm_seq4_get` bit-shifts and
       masks (and packing 8 bases per `uint32_t` store during index
       construction in `worker_pipeline`).
     - **Dead Splice-Junction Buffer Elimination (`align.c`)**: Eliminating
       unnecessary `junc` buffer allocations (`kmalloc`), per-gap `memset`
       calls, and byte-by-byte `mm_seq_rev` reversals in `mm_align1` and
       `mm_get_junc` when not running in splice mode (`!is_splice`) or when no
       external splice annotations (`mi->spsc == 0 && mi->I == 0`) are loaded.
     - **SSE2-Compatible DP Score/Argmax Vectorization & Constant Hoisting
       (`ksw2_extd2_sse.c`, `ksw2_extz2_sse.c`, `ksw2_exts2_sse.c`)**:
       Vectorizing the `!approx_max` 32-bit `H[t]` score accumulation and
       argmax tracking loop using pure SSE2 unpack/sign-extension intrinsics
       and in-register vector index increments (replacing scalar 4-element
       `_mm_setr_epi32(v8[t], ...)` loads and per-iteration
       `_mm_set1_epi32(t)` broadcasts so speedups apply under both
       `KSW_SSE2_ONLY` and SSE4.1), plus hoisting constant backtrack flag
       vectors out of the inner `t` loop.
     - **Buffered Sequence Streaming (`kseq.h`, `bseq.c`)**: Accelerating line
       delimiter scanning in `ks_getuntil2` (`KS_SEP_LINE`) with vectorized
       `memchr` instead of byte-by-byte loops, and enlarging zlib stream
       buffers via `gzbuffer` in `mm_bseq_open`.

3. **Subagent C --- `Output Invariance, Edge-Case & Upstream Maintainer Auditor
   (Red Team)`**:
   - Acts as both the adversarial correctness verifier and the upstream
     `minimap2` maintainer (`lh3`).
   - Audits every proposal from Subagents A and B against the 4 Hard Gates via
     `send_message`, specifically challenging subtle edge cases that could
     break 100% output invariance or memory safety:
     - Preserving exact `n_skip` and `t[j] = i` skip-counter updates and the
```

```
       `sidi != sidj && dr == 0` segment bonus when pruning `comput_sc` in
       `mg_lchain_dp`.
     - Preserving exact `.y` payload tie-breaking order in `radix_sort_128x`
       when `.x` keys are identical in a byte pass.
     - Handling unaligned start/end base offsets (`st1 & 7`, `en1 & 7`, and
       short spans `< 8` bp) without buffer over-reads in `mm_idx_getseq` and
       `mm_idx_getseq_rev`.
     - Distinguishing signed `int8_t *v8` (`ksw2_extd2_sse.c`,
       `ksw2_exts2_sse.c`) vs. unsigned `uint8_t *v8` (`ksw2_extz2_sse.c`) when
       sign/zero-extending 4 bytes to 32-bit lanes in `H[t]`.
     - Ensuring `junc == NULL` is safely handled across all call sites in
       `align.c` and `ksw2_exts2_sse.c`.

---

### 4. Execution Protocol (4 Phases)
#### Phase 1: Workspace Audit & Parallel Subagent Dispatch (0 Launcher Calls)
1. Inspect `[MINIMAP2_REPO_DIR]` and build a clean baseline binary copy
   (`minimap2_baseline`) for local parity and cluster comparison.
2. Spawn **Subagent A**, **Subagent B**, and **Subagent C** concurrently via
   `invoke_subagent`.
3. Collect their Phase 1 audit reports and candidate optimization designs.

#### Phase 2: Multi-Agent Red-Team Debate & Candidate Stack Design (0 Calls)
1. Forward all proposals from Subagent A (`A1--A4`) and Subagent B (`B1--B4`)
   to **Subagent C (Red Team)** via `send_message` for adversarial review.
2. Have Subagents A and B resolve every Red-Team finding and prove 100%
   mathematical output invariance.
3. Organize the Red-Team-approved optimizations into **progressive, cumulative
   candidates (`Candidate 1` subset of `Candidate 2` subset of `Candidate 3`
   subset of `Candidate 4` subset of `Candidate 5`)** so that each cluster
   evaluation isolates the marginal speedup and verifies bitwise output parity
   of a clean logical layer:
   - **Candidate 1 (`LAUNCH_COUNT = 1/5`)**: Collinear DP & RMQ Chaining
     Pruning + Outer-Loop Invariant Hoisting (`lchain.c`).
   - **Candidate 2 (`LAUNCH_COUNT = 2/5`)**: Candidate 1 + MSB Radix Sort
     XOR-Diff Pass Skipping (`ksort.h`), Seed/Index Prefetching (`seed.c`,
     `map.c`), and Minimizer Vector Pre-Reservation (`sketch.c`).
   - **Candidate 3 (`LAUNCH_COUNT = 3/5`)**: Candidate 2 + 8-Base Word-Level
     4-Bit Sequence Unpacking/Packing (`index.c`) and Dead `junc`
     Allocation/`memset`/Reversal Elimination (`align.c`).
   - **Candidate 4 (`LAUNCH_COUNT = 4/5`)**: Candidate 3 + SSE2-Compatible
     Vectorized `H[t]` 32-Bit Score/Argmax Loop & Constant Flag Hoisting
     (`ksw2_extd2_sse.c`, `ksw2_extz2_sse.c`, `ksw2_exts2_sse.c`).
   - **Candidate 5 (`LAUNCH_COUNT = 5/5`)**: Candidate 4 + Vectorized `memchr`
     Line Scanning & Stream Buffering (`kseq.h`, `bseq.c`) + Full Multi-Dataset
     Cluster Confirmation.

#### Phase 3: Local Verification & Cluster Evaluation (`1/5` -> `5/5`)
For each Candidate k in {1, 2, 3, 4, 5}:
1. Apply the portable C source changes for Candidate k in
   `[MINIMAP2_REPO_DIR]`.
2. Run `[BUILD_TOOL] build -c opt [MINIMAP2_BINARY_TARGET]` and verify zero
   compilation errors or warnings.
3. Run `[BUILD_TOOL] test [MINIMAP2_TEST_TARGET]` and verify local bitwise
   output parity (`diff -q` exit code 0) between `minimap2_baseline` and the
   Candidate k binary across `map-ont`, `map-hifi`, `sr`, `asm5`, and `splice`
   (PAF and SAM) on `test/MT-human.fa` and `MT-orang.fa`.
4. Launch the paired same-host cluster evaluation on AMD EPYC Milan (staging
   the smallest datasets `HG002_chr21`, `CAMI2_toy_10k`, and `HG002_chr20` into
   `/tmp` RAM disk), recording `elapsed_time_sec`, `cpu_time_sec`,
   `peak_memory_kb`, and `output_sha256` parity for both baseline and Candidate
   k.
5. If any candidate layer introduces an output diff or fails to improve
   runtime/CPU time, revert or refine that layer locally before proceeding to
   the next candidate.

#### Phase 4: Final Summary & Maintainer Report
1. Verify the diff in `[MINIMAP2_REPO_DIR]` contains only clean, minimal,
   upstream-ready C source changes.
2. Present a comprehensive summary table comparing Baseline vs. Candidates 1--5
   across `elapsed_time_sec`, `cpu_time_sec`, `peak_memory_kb`, `% speedup`,
   and `output_sha256` verification, along with a concise explanation of each
```

```
   change for the algorithm maintainer.
```

#### S5.3 Evolutionary Search Optimization

This section details the configuration and prompts for the three AlphaEvolve evolutions described in the main text: two for DIAMOND `blastx` and one for minimap2. Configurations are summarized in Table S10.

Prompts are reproduced verbatim except where marked with bracketed annotations. Text in curly braces (e.g., `{focus_sentence}`) denotes placeholders populated by AlphaEvolve during each generation. The instruction to “adhere to best practices of coding inside Google internal infrastructure” is retained verbatim.

##### S5.3.1 Shared Prompt Scaffolding

All three evolution prompts shared the following text, which specifies the evolutionary context and the diff format for proposed modifications. It is shown once here and omitted from the verbatim prompts.

##### AlphaEvolve Prompt S0: Shared Text

````
# Prior programs
Previously we found that the following programs performed well on the task at hand:

{previous_programs}

# Current program
Here is the current program we are trying to improve (you will need to propose a modification to it
↪  below):

{code}

# *SEARCH/REPLACE block* Rules:

Every *SEARCH/REPLACE block* must use this format:
1. The opening fence: ```
2. The start of search block: <<<<<<< SEARCH
3. A contiguous chunk of up to 4 lines to search for in the existing source code
4. The dividing line: =======
5. The lines to replace into the source code
6. The end of the replace block: >>>>>>> REPLACE
7. The closing fence: ```

Every *SEARCH* section must *EXACTLY MATCH* the existing file content, character for character,
↪  including all comments, docstrings, etc.

*SEARCH/REPLACE* blocks will replace *all* matching occurrences.
Include enough lines to make the SEARCH blocks uniquely match the lines to change.

Keep *SEARCH/REPLACE* blocks concise.
Break large *SEARCH/REPLACE* blocks into a series of smaller blocks that each change a small portion of
↪  the file.
Include just the changing lines, and a few surrounding lines if needed for uniqueness.
Do not include long runs of unchanging lines in *SEARCH/REPLACE* blocks.

To move code within a file, use 2 *SEARCH/REPLACE* blocks: 1 to delete it from its current location, 1
↪  to insert it in the new location.

Make sure that the changes you propose are consistent with each other.

Example:
```
<<<<<<< SEARCH
... a few lines of existing code to be replaced (including indentation) ...
=======
... the new code that will replace the lines above (including indentation) ...
````
````

````
{replace}
```

{lazy_prompt}
ONLY EVER RETURN CODE IN A *SEARCH/REPLACE BLOCK*!

### Task
{task_instruction} {focus_sentence} {trigger_chain_of_thought}
Describe each change with a *SEARCH/REPLACE block*.
````

### S5.3.2 DIAMOND

We used this prompt to guide the evolution over the entirety of the `banded_3frame_swipe.cpp` file.

### AlphaEvolve Prompt S1: DIAMOND Evolution 1

````
Act as an expert bioinformatics software developer who is adept at optimizing bioinformatics tools for
↪  performance, runtime, and memory efficiency. Your task is to iteratively improve the provided
↪  codebase for the bioinformatics tool, DIAMOND, by maximizing alignment extension speedup,
↪  wall-clock speedup, and CPU efficiency on the provided evaluation metrics, where larger values are
↪  better.

Do NOT propose trivial changes like commenting back in previously disabled code, changing debug logs,
↪  or minor formatting adjustments. Focus on significant algorithmic, structural, and low-level
↪  SIMD/cache optimizations in `banded_3frame_swipe.cpp`, such as AVX2 `int16_t` 16-lane SWIPE
↪  recurrence optimizations, profile load/gather efficiency, adaptive band/column pruning, two-pass
↪  score-to-traceback bounding, and cache-friendly memory layouts for `Banded3FrameSwipeMatrix` and
↪  `Banded3FrameSwipeTracebackMatrix`.

Always adhere to best practices of coding inside Google internal infrastructure. Ensure that any
↪  modifications are self-contained within the `EVOLVE-BLOCK-START` and `EVOLVE-BLOCK-END` block.

### Optimization Goal, Long-Read Metagenomic Context & Quality Constraints

Your primary objective is to **maximize alignment extension and wall-clock speedup** on the full
↪  `ZYMO_ATCC20_combined_1gb.fastq.gz` long-read dataset (ONT and PacBio reads) against the full
↪  39M-sequence UniRef50 database in `default` mode (`-F 15 --range-culling --top 10 --masking seg -b
↪  12 -c 1`) without degrading alignment quality or homolog recall.

1. **Ground-Truth Reference & Alignment Quality Metric**:
   - **Ground-truth reference**: Assume the optimal local alignment returned by an unbanded full-matrix
   ↪  Smith-Waterman (`--band 1000000`) alignment as the ground-truth reference. We are only
   ↪  interested in the single best optimal local alignment per query-target pair and can ignore
   ↪  secondary or alternative alignments between the same sequences. Because computing this
   ↪  full-matrix reference is expensive, it is evaluated on a representative ground-truth subset of
   ↪  ZYMO+ATCC20 reads.
   - **Alignment quality metric**: For each query-target pair, alignment quality is measured as the
   ↪  ratio of the candidate alignment raw score to the optimal full-matrix Smith-Waterman raw score
   ↪  (`SW_Ratio`), averaged across pairs for an overall alignment quality metric.
   - **Full-dataset consistency & accuracy gate**: Across the entire
   ↪  `ZYMO_ATCC20_combined_1gb.fastq.gz` benchmark, candidates must retain read-level alignment
   ↪  recall >= 99.0%, per-read top-1 raw score ratio >= 99.0%, alignment pair recall >= 95.0%, query
   ↪  coordinate IoU >= 0.88, and symmetric Full-Matrix SW raw-score ratio within 0.0050 of the
   ↪  baseline. Controlled heuristic optimizations (such as X-drop / dead-column pruning, adaptive
   ↪  band sizing, or Pass-1 to Pass-2 traceback bounding) are encouraged as long as primary read
   ↪  sensitivity and overall alignment quality are preserved; candidates that inflate scores beyond
   ↪  optimal Smith-Waterman or output invalid coordinates are rejected.

2. **Long-Read Metagenomic Context (ONT & PacBio) & Self-Contained `.cpp` Rules**:
   - Queries are long error-prone reads (1 kb - 100 kb) spanning bacterial operons with multiple
   ↪  protein-coding genes and frameshift indels (`-F 15`).
   - In `default` mode on `ZYMO_ATCC20_combined_1gb.fastq.gz` against full 39M UniRef50, ~66% of total
   ↪  DIAMOND wall time (~738s of ~1,118s) is spent inside `Time (Extension)`
   ↪  (`banded_3frame_swipe.cpp`, weighted 70% in the speedup objective), which runs Pass-1 16-lane
   ↪  AVX2 `int16_t` score-only SWIPE (`score_only = true`) across candidate targets followed by
   ↪  Pass-2 scalar `int32_t` traceback DP (`score_only = false`, driving ~169 GiB peak RSS across 32
   ↪  threads via `Banded3FrameSwipeTracebackMatrix`) on surviving top-ranked targets.
````
````

```
   - **Self-contained `.cpp` optimizations**: Because the evolve block covers `banded_3frame_swipe.cpp`
   ↪  and header files (`.h`) are not modified during evolution, implement any optimizations that
   ↪  would otherwise touch headers (such as custom `cell_update`, `SwipeProfile`, `TargetIterator`,
   ↪  `ScoreVector`/AVX2 SIMD kernels, or DP/traceback matrix layouts) directly inside `namespace
   ↪  DISPATCH_ARCH` in `banded_3frame_swipe.cpp` (so both `ARCH_GENERIC` and `ARCH_AVX2` translation
   ↪  units compile cleanly without duplicate symbol linker errors).

{task_description}

[Annotation: See Prompt S0]
```

Table S7: Task instructions and focus sentences sampled during DIAMOND Evolution 1, with sampling probabilities $p$. Text is reproduced verbatim; code identifiers are set in monospace.

| **ID** | $p$ | **Text** |
|---|---|---|
| *Task instructions (`{task_instruction}`)* | | |
| T1 | 0.15 | Suggest a crazy idea of how we can improve our implementation, something that definitely nobody else would think of. Make it crazy with a capital C. |
| T2 | 0.15 | Suggest a new idea to improve the code that is inspired by your expert knowledge of low-level C++, AVX2 SIMD vectorization, and algorithmic performance, minimizing alignment runtime while preserving Full-Matrix Smith-Waterman alignment quality. |
| T3 | 0.15 | Propose modifications to the current program that combine the strengths of all the prior programs above to maximize evaluation speedup scores. |
| T4 | 0.10 | Explore early column exit, dead-row skipping, or safe X-drop decay heuristics during matrix traversal to avoid computing unpromising cells while preserving optimal local alignments. |
| T5 | 0.10 | Explore dynamic or adaptive band narrowing during Pass-1 or Pass-2 matrix traversal to reduce the number of active diagonal cells computed per column. |
| T6 | 0.15 | Explore inlining, AVX2 vector arithmetic simplification, profile load optimization, or loop unrolling of the 3-frame dynamic programming recurrence (`hgap`, `vgap`, `smearing`) to maximize SIMD lane throughput. |
| T7 | 0.10 | Explore compacting `Banded3FrameSwipeTracebackMatrix` or reusing intermediate Pass-1 score bounds to reduce Pass-2 traceback memory traffic and redundant DP computation. |
| T8 | 0.10 | Focus on simplifying the existing logic, removing redundant checks, and eliminating memory allocation and computational overhead without losing alignment sensitivity. |
| *Focus sentences (`{focus_sentence}`)* | | |
| F1 | 0.35 | Focus on decreasing alignment extension wall-clock and CPU runtime while strictly maintaining Full-Matrix Smith-Waterman alignment quality and recall. |
| F2 | 0.25 | Focus on simplifying the code and eliminating redundant memory and computational overhead, instead of adding unnecessary complexity. |
| $\varnothing$ | 0.40 | *(empty; no focus sentence added)* |

Because AlphaEvolve evolves a single file, the second evolution was seeded with a one-shot, multi-file patch generated by Gemini 4 Argon that introduced an anti-diagonal AVX2 3-frame banded Smith-Waterman kernel behind a new `--antidiag-swipe` flag. The EVOLVE-BLOCK was placed around the core kernel logic within `banded_3frame_swipe.cpp` (~440 lines), with the surrounding classic SWIPE implementation provided as read-only context. Scores were normalized to the seed program (score = 1.0).

##### AlphaEvolve Prompt S2: DIAMOND Evolution 2

```
[Annotation: Opening role statement identical to Prompt S1]
```

```
Do NOT propose trivial changes like commenting back in previously disabled code, changing debug logs,
↪  or minor formatting adjustments. Focus on significant algorithmic, structural, and low-level AVX2
↪  SIMD/cache optimizations inside the `EVOLVE-BLOCK` of `banded_3frame_swipe.cpp` - specifically the
↪  anti-diagonal 3-frame banded Smith-Waterman kernel (`antidiag_step_frame`,
↪  `antidiag_run_target_avx2`, `antidiag_emit_traceback`, `banded_3frame_antidiag`), `AntidiagCluster`
↪  profile layout/transposition, active-band / X-drop pruning, Pass-1 to Pass-2 corridor bounding, and
↪  the hybrid Pass-1 cost-model router (`banded_3frame_swipe`).

Always adhere to best practices of coding inside Google internal infrastructure. Ensure that any
↪  modifications are self-contained within the `EVOLVE-BLOCK-START` and `EVOLVE-BLOCK-END` block.

# Optimization Goal, Long-Read Metagenomic Context & Quality Constraints

Your primary objective is to **maximize alignment extension and wall-clock speedup** over the
↪  `--antidiag-swipe` baseline (`score = 1.0000`) on the full `ZYMO_ATCC20_combined_1gb.fastq.gz`
↪  long-read dataset (ONT and PacBio reads) against the full 39M-sequence UniRef50 database in
↪  `default` mode (`-F 15 --range-culling --top 10 --masking seg --antidiag-swipe -b 12 -c 1`) without
↪  degrading alignment quality or homolog recall.

1. **Ground-Truth Reference & Alignment Quality Metric**:
   [Annotation: "Ground-truth reference" and "Alignment quality metric" definitions identical to Prompt
   ↪  S1, Section 1.]
   - **Full-dataset consistency & accuracy gate**: Across the entire
   ↪  `ZYMO_ATCC20_combined_1gb.fastq.gz` benchmark, candidates must retain read-level alignment
   ↪  recall >= 99.0%, per-read top-1 raw score ratio >= 99.0%, alignment pair recall >= 95.0%, query
   ↪  coordinate IoU >= 0.88, and symmetric Full-Matrix SW raw-score ratio within 0.0050 of the
   ↪  `--antidiag-swipe` baseline. Controlled heuristic optimizations (such as X-drop / dead-strip /
   ↪  dead-block pruning, adaptive band sizing, hybrid per-cluster routing, or Pass-1 to Pass-2
   ↪  traceback bounding) are encouraged as long as primary read sensitivity and overall alignment
   ↪  quality are preserved; candidates that inflate scores beyond optimal Smith-Waterman or output
   ↪  invalid coordinates/transcripts are rejected.

2. **Long-Read Metagenomic Context (ONT & PacBio) & `EVOLVE-BLOCK` Compilation Rules**:
   - Queries are long error-prone reads (1 kb - 100 kb) spanning bacterial operons with multiple
   ↪  protein-coding genes and frameshift indels (`-F 15`).
   - Evaluator runs execute with `--antidiag-swipe` (`config.antidiag_swipe == true`) across 32 threads
   ↪  on **AMD Milan (AVX2 only, no AVX-512)**, where per-query worker threads call
   ↪  `banded_3frame_swipe(..., parallel = false)` for both Pass-1 (`score_only = true`) and Pass-2
   ↪  (`score_only = false`).
   - **CRITICAL COMPILATION RULES**:
     1. The `EVOLVE-BLOCK` sits **INSIDE** `namespace DISPATCH_ARCH`. **NEVER place `#include <...>`
     ↪  directives inside the `EVOLVE-BLOCK`** (`<algorithm>`, `<array>`, `<atomic>`, `<climits>`,
     ↪  `<cmath>`, `<cstdint>`, `<cstring>`, `<numeric>`, `<tuple>`, `<type_traits>`, `<utility>`,
     ↪  `<vector>`, `<immintrin.h>`, and DIAMOND's DP/SIMD headers are already included above at file
     ↪  scope).
     2. `banded_3frame_swipe.cpp` is compiled into two translation units linked into one binary
     ↪  (`ARCH_GENERIC` with `ARCH_AVX2_KERNELS==0`, and `ARCH_AVX2` with `ARCH_AVX2_KERNELS==1`).
     ↪  Guard all AVX2 `__m256i` / `_mm256_*` code with `#if defined(__AVX2__) && ARCH_AVX2_KERNELS`.
     3. Classic inter-target SWIPE (`banded_3frame_swipe_targets<ScoreVector<int16_t, SHRT_MIN>>` and
     ↪  `banded_3frame_swipe_targets<int32_t>`) is defined immediately above the `EVOLVE-BLOCK` inside
     ↪  `namespace DISPATCH_ARCH` and remains directly callable for narrow-band batches or 16-bit
     ↪  overflow fallback.

3. **Narrow Search Space & Surgical Mutation Discipline**:
   - **Read-only outer context**: Lines above `// EVOLVE-BLOCK-START` (`Banded3FrameSwipeMatrix`,
   ↪  `Banded3FrameSwipeTracebackMatrix`, `banded_3frame_swipe_targets`, `banded_3frame_swipe_worker`)
   ↪  are shown ONLY as read-only reference context. **Every `SEARCH/REPLACE` block MUST match lines
   ↪  strictly between `// EVOLVE-BLOCK-START` and `// EVOLVE-BLOCK-END`**; any edit outside those
   ↪  markers is automatically rejected.
   - **Surgical, composable changes**: Because the `EVOLVE-BLOCK` (~440 lines) is already a compact,
   ↪  hand-vectorized AVX2 3-frame anti-diagonal kernel with strict traceback verification (`rem == 0`
   ↪  in `antidiag_emit_traceback`), avoid sweeping monolithic rewrites across unrelated functions at
   ↪  once. Prefer targeted, high-leverage improvements on 1-2 specific bottlenecks per proposal so
   ↪  winning mutations compose cleanly across evolutionary generations.

{task_description}

[Annotation: see Prompt S0]
```

Table S8: Task instructions and focus sentences sampled during DIAMOND Evolution 2, with sampling probabilities $p$. Focus sentences F1–F6 each begin with the prefix “Keep your edits surgical and strictly inside `EVOLVE-BLOCK-START`..`EVOLVE-BLOCK-END`, focusing on”, which is abbreviated below. Text is otherwise reproduced verbatim.

| **ID** | $p$ | **Text** |
| --- | --- | --- |
| *Task instructions (`{task_instruction}`)* | | |
| T1 | 0.05 | Suggest a bold, non-obvious algorithmic or SIMD data-layout idea inside the `EVOLVE-BLOCK` (while keeping the implementation clean, self-contained, and strictly preserving `rem == 0` traceback invariants). |
| T2 | 0.15 | Suggest a targeted improvement inspired by your expert knowledge of low-level C++, AMD Milan Zen 3 AVX2 microarchitecture, and sequence alignment algorithms, minimizing alignment runtime while preserving Full-Matrix Smith-Waterman alignment quality. |
| T3 | 0.15 | Propose surgical modifications to the current program that combine the best non-conflicting strengths of the prior programs above to maximize evaluation speedup scores. |
| T4 | 0.13 | Explore active-block tracking, dead-seam skipping, or safe X-drop decay heuristics inside `antidiag_run_target_avx2` to avoid computing zero/unpromising anti-diagonal blocks while preserving optimal local alignments. |
| T5 | 0.12 | Explore smarter per-batch or per-target partitioning in `banded_3frame_swipe` between 16-target inter-sequence `banded_3frame_swipe_targets` (ideal for uniform narrow bands) and single-target `banded_3frame_antidiag` (ideal for wide or skewed bands). |
| T6 | 0.15 | Explore AVX2 register/port optimization in `antidiag_step_frame`, `antidiag_shift_*`, `antidiag_store_seam`, and 16x16 `int8 -> int16` profile transposition to maximize Zen 3 SIMD throughput. |
| T7 | 0.13 | Explore compacting or streaming Pass-2 `ws.dir` direction writes or bounding Pass-2 traceback strips/corridors to reduce Pass-2 DP work and cache traffic. |
| T8 | 0.12 | Focus on deferring `v_best` lane/coordinate extraction to 16-step block boundaries and eliminating redundant setup, checks, or memory traffic inside `antidiag_run_target_avx2` and `banded_3frame_antidiag`. |
| *Focus sentences (`{focus_sentence}`)* | | |
| F1 | 0.20 | ... Zen 3 AVX2 shuffle/port-5 reduction and instruction-level parallelism in `antidiag_step_frame`, `antidiag_shift_*`, and `antidiag_store_seam`. |
| F2 | 0.15 | ... eliminating per-step `cmpgt + movemask` overhead in `antidiag_run_target_avx2` (e.g., block-level `v_best` tracking) while preserving exact Pass-1/Pass-2 coordinates. |
| F3 | 0.15 | ... faster 16x16 `int8 -> int16` profile loading/transposition and `AntidiagCluster` cache efficiency. |
| F4 | 0.15 | ... active `[b_lo, b_hi]` anti-diagonal tracking, dead-strip/seam skipping, or conservative X-drop pruning without hurting Full-Matrix SW recall. |
| F5 | 0.15 | ... partitioning narrow-band targets vs wide-band outlier targets in `banded_3frame_swipe` between `banded_3frame_swipe_targets` and `banded_3frame_antidiag`. |
| F6 | 0.10 | ... Pass-2 (`score_only == false`) corridor bounding or `ws.dir` packing/store efficiency while strictly maintaining `rem == 0` in `antidiag_emit_traceback`. |
| $\varnothing$ | 0.10 | *(empty; no focus sentence added)* |

##### S5.3.3 Minimap2

The minimap2 evolution targeted `mm_map_frag_core()` in `map.c`. The seed program was upstream minimap2 (commit `3c28777`) carrying a uniform-stride dynamic anchor-subsampling heuristic from an earlier round of evolution, which reduced runtime but degraded mapping accuracy. Although the task instructions directed exploration towards refining this subsampling (Table S9), the selected program discarded subsampling altogether (Table S11).

**AlphaEvolve Prompt S3: minimap2 Evolution**

```
Act as an expert bioinformatics software developer who is adept at optimizing bioinformatics tools for
↪  performance and runtime and memory efficiency. Your task is to iteratively improve the provided
↪  codebase for the bioinformatics tool, Minimap2, by improving its runtime and memory efficiency
↪  and/or accuracy, while conserving read-level assignments for reads with MAPQ >= 20, to increase the
↪  scores on the provided evaluation metrics, where larger values are better. The evaluation measures
↪  performance and accuracy across 1 ONT and 1 HiFi dataset on a human reference genome mapping
↪  challenge.

Always adhere to best practices of coding inside Google internal infrastructure. Ensure that any
↪  modifications are self-contained within the `EVOLVE-BLOCK-START` and `EVOLVE-BLOCK-END` block.

# Areas to Explore
To improve efficiency while maintaining accuracy, consider exploring the following algorithmic
↪  directions:

1. **Dynamic Subsampling Triggers**: Explore alternative criteria for triggering subsampling, such as
↪  anchor density (anchors per query length) or relative budget ratios, to better identify reads that
↪  need subsampling.
2. **Subsampling Intensity and Limits**: Experiment with the extent of subsampling. Try using
↪  non-linear step sizes, variable multipliers, or imposing hard limits on the maximum step size
↪  (minimum sampling rate) to ensure we don't discard too many anchors for critical reads.
3. **Online Dataset Statistics**: Consider adapting the subsampling heuristic dynamically using online
↪  approximations of dataset-wide statistics. For example, you might maintain a small state (like a
↪  rolling buffer of recent reads' anchor counts) to estimate the average complexity of the dataset
↪  and adjust triggers accordingly.
    *   *Tip*: Since Minimap2 is multi-threaded, if you need to maintain state across calls to
    ↪  `mm_map_frag_core`, consider using thread-local variables (e.g., `static __thread` or `static
    ↪  _Thread_local` in C) to avoid synchronization overhead.

[Annotation: see Prompt S0]
```

Table S9: Task instructions and focus sentences sampled during the minimap2 evolution, with sampling probabilities $p$. Text is reproduced verbatim, including a duplicated phrase error in T4 (*sic*).

| **ID** | $p$ | **Text** |
|---|---|---|
| *Task instructions (`{task_instruction}`)* | | |
| T1 | 0.25 | Implement ‘occurrence aware’ subsampling that will retain anchors where the minimizer has low occurrence in the reference database. |
| T2 | 0.25 | Modify the anchor subsampling logic such that the terminal boundary anchors are not dropped. |
| T3 | 0.25 | Modify the subsampling logic so that if the distance from the current anchor to the last kept anchor exceeds a safe limit, force-keep the current anchor. |
| T4 | 0.25 | Suggest ways to improve ways to preserve mapping accuracy while ensuring that there are runtime improvements. |
| *Focus sentences (`{focus_sentence}`)* | | |
| F1 | 0.20 | Focus on simplifying the code, instead of adding new functionality. |
| $\varnothing$ | 0.80 | *(empty; no focus sentence added)* |

Table S10: AlphaEvolve configurations and outcomes.

| | **DIAMOND Evolution 1** | **DIAMOND Evolution 2** | **minimap2** |
|---|---|---|---|
| *Search setup* | | | |

Continued on next page

Table S10: AlphaEvolve configurations and outcomes. (Continued)

| | **DIAMOND Evolution 1** | **DIAMOND Evolution 2** | **minimap2** |
| --- | --- | --- | --- |
| Target region | Entire `banded_3frame_swipe.cpp` | Anti-diagonal 3-frame kernel in `banded_3frame_swipe.cpp` (~440-line EVOLVE-BLOCK, incl. Pass-1 router) | `mm_map_frag_core()` in `map.c` |
| Seed program | Upstream DIAMOND (commit `ef05efd`) | One-shot multi-file Gemini 4 Argon patch: anti-diagonal AVX2 kernel (`--antidiag-swipe`) | Upstream minimap2 (commit `3c28777`) + uniform-stride anchor subsampling from a prior evolution round |
| Scoring baseline | Upstream DIAMOND | Seed program (score = 1.0) | Upstream minimap2 |
| Evolution dataset | `ZYMO_ATCC20_combined_1gb` (ONT + PacBio) | Same | Badread v0.4.2, 1× T2T-CHM13 v2.0: ONT R10.4.1 (`nanopore2023`) and PacBio HiFi (`pacbio2021`) |
| Ground truth | Unbanded full-matrix Smith–Waterman (`--band 1000000`) | Same | Known origins of simulated reads |
| Reference | UniRef50, 39M sequences (2026_03) | Same | T2T-CHM13 v2.0 |
| Command | `blastx -F 15 --range-culling --top 10 --masking seg -b 12 -c 1`, 32 threads | Evolution 1 + `--antidiag-swipe` | `-ax map-hifi -t 12` (HiFi); `-ax map-ont -t 12` (ONT) |
| *Objective and constraints* | | | |
| Scoring function | 0.7 × extension-stage speedup + 0.3 × wall-clock speedup | Same, relative to seed | Multi-objective scoring (wall-clock time, CPU time, memory) across ONT and HiFi |
| Accuracy gates | Read-level recall ≥99.0%; per-read top-1 raw-score ratio ≥99.0%; pair recall ≥95.0%; query IoU ≥0.88; symmetric SW raw-score ratio within 0.0050 of baseline | Same thresholds, relative to seed | wAUC (HiFi, ONT) as objectives; prompt instructed preserving read-level assignments for MAPQ ≥ 20 |
| Gate enforcement | Rejection for score inflation or invalid coordinates | Same; also rejects invalid transcripts (`rem == 0` traceback check) | No explicit penalty; mapping accuracy optimized jointly via wAUC objectives |
| Prompt diversity | 8 task instructions; 2 focus sentences + empty (Table S7) | 8 task instructions; 6 focus sentences + empty (Table S8) | 4 task instructions; 1 focus sentence + empty (Table S9) |
| *Outcome* | | | |
| Successful candidates evaluated | 286 | 565 | 1,467 |
| Post-hoc refinement | Split into two PRs: invariant inner-loop rewrite (#1000, +53/−4); per-frame SIMD accumulators + opt-in `--swipe-xdrop` (#1002, +103/−57) | Consolidated into one patch with Gemini 4 Carbon (#1009, +572/−1) | Cleaned up with Gemini 3.1 Pro, then simplified and generalized via `/teamwork` (Gemini 4 Neon) on four metagenomic tuning datasets into an opt-in `--adaptive` flag (#1371, +69/−3) |

##### S5.3.4 Provenance of AlphaEvolve candidates

To characterize how the selected programs arose, we traced each through its chain of parent programs and recorded the task instruction and focus sentence sampled at each step (Table S11). Candidates lay between two and four steps from the seed program. Lineage depth understates the contribution of the wider search, because every prompt also included high-scoring programs from the evolutionary archive. As an explicit example, the selected minimap2 program adopted its anchor-cluster compaction loop from an inspiration program on a separate lineage rather than from its parent.

Table S11: Provenance of selected AlphaEvolve programs. Each row is one LLM-generated step from the root (node 1, the seed program). Task (T) and focus (F) IDs refer to Tables S7, S8, and S9; ∅ denotes no focus sentence. Node IDs are AlphaEvolve global program identifiers. The Model column gives the Gemini model that generated each node.

| Selected program | Step | Node | Parent | Task | Focus | Gemini Model |
|---|---|---|---|---|---|---|
| *DIAMOND Evolution 1* | | | | | | |
| Node 126 | 1 | 8 | 1 | T4 | F2 | 3.8 Flash [17] |
| | 2 | 126 | 8 | T2 | ∅ | 3.8 Flash |
| *DIAMOND Evolution 2* | | | | | | |
| A: Node 256 | 1 | 43 | 1 | T5 | F2 | 4 Argon |
| | 2 | 256 | 43 | T2 | F2 | 4 Argon |
| B: Node 384 | 1 | 68[a] | 1 | T3 | ∅ | 4 Argon |
| | 2 | 384 | 68 | T3 | F3 | 4 Argon |
| C: Node 254 | 1 | 68[a] | 1 | T3 | ∅ | 4 Argon |
| | 2 | 156 | 68 | T5 | ∅ | 4 Argon |
| | 3 | 254 | 156 | T7 | F4 | 4 Argon |
| *minimap2* | | | | | | |
| Node 684 | 1 | 19 | 1 | T4 | ∅ | 3 Flash [18] |
| | 2 | 137 | 19 | T4 | ∅ | 3.1 Pro |
| | 3 | 358 | 137 | T1 | ∅ | 3 Flash |
| | 4 | 684[b] | 358 | T4 | ∅ | 3.1 Pro |

[a] Node 68 is a shared ancestor of programs B and C. Programs A–C were consolidated into a single patch using Gemini 4 Carbon.

[b] In addition to its parent (node 358), node 684 adopted windowed anchor-cluster compaction from inspiration program 259 (lineage $1 \rightarrow 55 \rightarrow 259$), supplied through the evolutionary archive.

### S6 Bioinformatic Invariant Optimization Skill

We suspect at least a portion of our success was due to the multi-agent prompting approach used to propose and verify modifications prior to launching benchmarking experiments. In order to facilitate generation of these multi-agent prompts, we provide a skill that can be invoked to generate a package-specific multi-agent prompt. Invoking the skill templates the multi-agent prompt and provides guidance to agents for how to analyze source code for optimization opportunities. Of note, this skill was not used to generate the multi-agent prompts for the optimizations described in this manuscript, but was rather distilled from our experience. To use, copy+paste this text into a markdown (.md) file and save that within the skills directory of your agentic integrated development environment (IDE).

```
---
name: bioinformatics-invariant-optimization
description: >-
  Generates a self-contained multi-agent prompt for optimizing bioinformatics
  codebases and target subcommands/functions under strict output invariance.
  Use when accelerating runtime, CPU, or memory of a bioinformatics algorithm
  in Antigravity without altering outputs. Don't use when modifying algorithm
  outputs, changing accuracy/sensitivity trade-offs, or tuning heuristic CLI
  parameters without explicit approval.
---

# Bioinformatics Invariant Optimization

## Inspect and confirm

- Inspect only the target repo and relevant upstream PRs/recent commits if
  accessible. Don't search other workspaces, users' files, or unrelated history.
  Trace the target mode/function through wrappers and native code; map pipeline
  overlap, threading, allocators, SIMD dispatch, and likely hot vs. cold paths.
  Verify the existing toolchain standard, release flags, and test commands.
- Ask one batch of questions for missing inputs. State all proposed defaults
  (repo-inferred and below) so the user can confirm or override: repo and target
  mode/function, build/test commands, metric and cap, output parity policy,
  local or scheduler runner, CPU/ISA, threads, scratch, dataset paths and flags
  for each tier, and benchmark budget. Don't invent paths, flags, or commands.
- Defaults: measure wall-clock and CPU time; cap peak RSS at 1.1× baseline for
  speed work or runtime at 1.1× for memory work; allow five paired sweeps.

## Write the prompt

Once confirmed, save a standalone `{target}_optimization_prompt.md` with the
five sections below. Tailor the commands and agent assignments to the repo;
include concepts, not prewritten diffs. Generate the prompt, not the patches.

1. **Mission, scope, and budget.** Name the target, metric, resource cap, and
   approved parity rule. Track sweeps from `0/N` to `N/N`; stop at the cap.

2. **Codebase map and paired benchmarks.** Name hot files and stages. Infer
   the critical path from code and any built-in timings from one baseline run:
   faster stages masked by a slower overlapping stage may not cut wall time.
   Include exact build/test and run commands for each tier:
   - **Tier 0 (1-5 s):** smoke tests for corruption across key flags/formats.
   - **Tier 1 (10-60 s):** representative slice preserving working-set and
     cache behavior. Don't judge locality changes on Tier 0 alone.
   - **Tier 2:** full workloads and production flags for confirmation.

   Check scratch capacity (`df -h`); stage inputs and binaries in `/dev/shm`
   if it fits, otherwise on fast local disk (`$TMPDIR` if suitable). Warm the
   input page cache and binary (e.g., untimed version check). Interleave
   baseline and candidate on the same quiet physical host with identical flags
   and threads; if hosts differ, pin/verify microarchitecture (use a calibrated
   in-memory probe if VM metadata masks it). No concurrent builds or jobs.
   After timing, verify exit codes, expected record counts, and output parity.

3. **Four gates.** Before benchmarking, require a zero-warning release build,
   passing unit tests, and multithreaded Tier 0 parity across key flags/formats.
   - **Output invariance:** pin seeds if supported; first compare two unchanged
     baseline runs at the intended multithreaded setting. Default to byte-for-byte
     output (SHA-256) and identical exit codes. Only for demonstrated baseline
     variation, document and apply the same minimal normalization to both
     sides (e.g., strip run-specific metadata, decompress, or sort unordered
     records). Use bounded metric equivalence only on explicit request; agree
     on thresholds and pilot datasets with the user.
   - **Upstream portability:** source-only changes; keep language standard,
     toolchain targets, build flags, dependencies, and supported SIMD paths.
     Guard compiler builtins; prefer 10-40-line patches unless the user asks
     otherwise or the expected gain justifies more.
   - **SIMD, bounds, and undefined behavior:** audit lane signedness,
```

```
     saturation, tails/over-reads, spills, invalid pointer arithmetic,
     unaligned casts, and comparator side effects under release optimization.
   - **Thread safety and resources:** preserve output determinism; isolate
     mutable scratch per thread, avoid unlocked shared state, and honor caps.

4. **Coordinator and three subagents.** Assign A and B disjoint hot modules.
   - **Coordinator:** owns the repo map, integration, gates, scheduling, and
     budget. Isolate coding agents in separate worktrees or equivalent
     branches/checkouts with separate build directories.
   - **A - algorithm/data structures:** look for exact-bound pruning that
     preserves `<` vs. `<=` ties, counters, and backtrack/visited state;
     consider lookup structures and compact layouts.
   - **B - kernels/memory/I/O:** consider SIMD, bounds-safe read prefetch,
     packed-word operations, LUTs, arena reuse, and block I/O. Preserve float
     operation order; avoid drift from incremental sliding-window sums.
   - **C - independent red team:** challenge each proposal before coding and
     audit the patch before benchmarking. Seek counterexamples at ties,
     thresholds, SIMD tails, and in concurrent state; reject bloat or gate
     violations.

5. **Execution and evidence.** Start read-only: map the target, check baseline
   determinism, and have A/B rank ideas with expected gains and invariance
   arguments. After C's review, implement approved independent patches in
   isolation; optionally stack candidates to measure marginal gains in one
   sweep. Run preflight, Tier 1, then Tier 2 within budget. Report paired deltas,
   parity checks, hardware and flags; don't claim unverified gains.
```
